# PYE/IRO3 delays ORE1-dependent leaf senescence under iron deficiency in Arabidopsis and in banana

**DOI:** 10.64898/2026.12.02.770727

**Authors:** Mary Ngigi, Shahirina Khan, Sona Verma, Linus Schröpfer, Marie Knopf, Vinay Kumar Yadav, Ádám Solti, Maria Gracheva, David G. Mendoza-Cózatl, Siddharth Tiwari, Petra Bauer

## Abstract

Soil degradation threatens crop yield and the nutritional quality of food, particularly on alkaline soils, where iron (Fe) availability is limited. The Fe-deficiency-induced bHLH transcription factor POPEYE/IRON-RELATED BHLH TRANSCRIPTION FACTOR 3 (PYE in dicots; IRO3 in monocots) regulates internal metal and Fe homeostasis, but the mechanisms connecting PYE/IRO3 function to leaf health under Fe limitation remain unclear. Here, we show that *Arabidopsis thaliana pye-1* loss-of-function mutants exposed to Fe deficiency at bolting develop pronounced chlorosis of old leaves, unlike the wild type. Old *pye-1* leaves had elevated micronutrient levels, yet chlorosis persisted when Fe, Mn, and Zn were omitted simultaneously, arguing against Mn and Zn uptake during the treatment as the cause of chlorosis. Instead, old *pye-1* leaves displayed activation of senescence-associated transcriptional programs and markers of oxidative stress. Both premature senescence and chlorosis required the senescence regulator ORESARA1 (ORE1) under Fe-limiting and alkaline soil conditions. This role of PYE extends to a monocot fruit crop: gene-edited banana (*Musa* spp.) *IRO3* knockouts grown in a containment net house in alkaline soil likewise showed leaf chlorosis, elevated foliar micronutrients, and induction of senescence pathways. Together, our results identify PYE/IRO3 as a suppressor of premature leaf senescence during Fe limitation in both a dicot and a monocot. Fe is thus not only a cargo or a downstream output of senescence but Fe deficiency signaling itself controls the decision to senesce. IRO3 is a candidate for biofortification if the trade-off with leaf health is addressed by modulating senescence regulators.

**One-sentence summary:** PYE/IRO3 suppresses the premature ORE1-mediated leaf senescence program to maintain a stay-green state under iron deficiency, preventing premature senescence-linked chlorosis of old leaves in *Arabidopsis* and this is likely also the case in banana.

## Introduction

Climate change, ongoing soil degradation, and the expansion of agriculture onto marginal lands are converging to threaten crop productivity and the nutritional quality of food. To maintain performance under such constraints, plants must continuously coordinate nutrient acquisition with growth, stress protection, and the timely execution of leaf senescence. Deciphering how these processes are integrated is essential for breeding crops that sustain yield and nutrient density on poor or alkaline soils.

Iron (Fe) is an essential micronutrient required for processes such as photosynthesis, nutrient assimilation, and redox homeostasis (Hantzis et al., 2018; Schmidt et al., 2020). Although abundant in many soils, Fe is poorly available at high pH; plants growing on alkaline soils therefore often develop Fe deficiency and interveinal leaf chlorosis. Because plants are a principal source of dietary Fe, improving plant Fe use and resilience on alkaline soils has direct implications for agronomic sustainability and human nutrition (WHO, 2025). Consequently, a mechanistic understanding of the genetic programs that govern plant Fe homeostasis and stress adaptation is highly relevant.

Leaves are central to plant vitality and serve as major Fe sinks in chloroplasts. Abiotic stresses impair Fe uptake and allocation to leaves. Plants like *Arabidopsis thaliana*, cultivated on Fe-deficient, alkaline soils frequently develop leaf chlorosis, with direct consequences for growth, health, and yield (Knopf & Bauer, 2025; Ngigi et al., 2025). Despite this impact, leaf responses to Fe deficiency (-Fe) remain underexplored compared with root responses. As widely used model system, *A. thaliana* provides a tractable system to dissect the functions of genes that adjust leaf Fe homeostasis under stress and fluctuating Fe availability (Nam et al., 2021; Rodríguez-Celma et al., 2013; Swartz et al., 2023). Notably, Fe deficiency response genes, among them Fe deficiency-induced bHLH transcription factor gene *POPEYE* (*PYE*), are more strongly expressed in leaves than in roots at the reproductive rosette and bolting stages. Short exposure to -Fe can induce interveinal chlorosis in newly emerging leaves within a day, accompanied by a pronounced reduction in leaf size, whereas older, mature leaves remain green in this duration of time (Ngigi et al., 2025).

PYE contributes to leaf tolerance when plants are exposed to -Fe in high light or when they grow in alkaline calcareous soil. *pye-1* mutants develop pronounced leaf bleaching and chlorosis under these conditions (Akmakjian et al., 2021; Knopf & Bauer, 2025; Pu & Liang, 2023; Schwarz & Bauer, 2020). However, how PYE supports acclimation and the readjustment of Fe homeostasis in old versus young leaves of mature plants, particularly at bolting, remains unresolved. PYE acts predominantly as a negative regulator of Fe deficiency co-regulated genes in both shoots and roots (Long et al., 2010; Pu & Liang, 2023; Schwarz & Bauer, 2020). Under -Fe, PYE represses internal mineral mobilization and allocation, a strategy that may prevent cellular overaccumulation of Fe and other metals (Long et al., 2010), and it also downregulates *FERRITIN* Fe storage genes (Tissot et al., 2019). An ortholog in rice, IRON-RELATED BHLH TRANSCRIPTION FACTOR 3 (IRO3), has analogous functions (Wang, Itai et al., 2020; Wang, Ye et al., 2020; Zheng et al., 2010). *iro3* loss-of-function lines show upregulation of Fe deficiency response genes in roots (Li et al., 2022) and can accumulate Fe and display oxidative stress with reactive oxygen species (ROS) in shoots (Carey-Fung et al., 2022). These observations position PYE/IRO3 as negative regulators of Fe homeostasis with potential roles in modulating ROS-related stress in shoots. Yet, the function of PYE/IRO3 in leaf -Fe responses has not been characterized sufficiently to account for the observed leaf phenotypes or the gene regulatory networks active during reproductive growth. In particular, whether PYE/IRO3 mediates leaf age-specific -Fe responses remains unknown. Clarifying how PYE/IRO3 orchestrates -Fe responses across leaf ages can therefore help advance nutrient management strategies and our understanding of -Fe-influenced leaf physiology.

Leaf senescence is a genetically programmed developmental phase that marks the terminal stage of leaf development, characterized by cellular disintegration and eventual leaf death. This process is essential for remobilizing nutrients (most prominently carbon and nitrogen, but also micronutrients) from aging tissues to developing sinks, thereby safeguarding plant fitness at the end of the life cycle. In age-dependent senescence, older leaves turn yellow before younger ones (Rankenberg et al., 2021). Senescence can also be triggered prematurely by abiotic stresses, including low or high light, drought, salinity, and flooding, to accelerate nutrient recycling and optimize reproductive success under adverse conditions (H. J. Kim et al., 2016; Rankenberg et al., 2024). A transcriptional cascade dominated by NAC-domain transcription factors orchestrates the initiation and progression of leaf senescence; among these, ORESARA 1 (ORE1) is a central regulator of stress-induced senescence in leaves (Balazadeh, Siddiqui, et al., 2010; Balazadeh, Wu, et al., 2010; Qiu et al., 2015; Rankenberg et al., 2024). For example, under nitrogen limitation (-N), ORE1 is induced and promotes senescence preferentially in older leaves (Park et al., 2018; Sakuraba, 2022).

What is known on the connection of senescence and Fe? Senescence involves substantial reprogramming of metal homeostasis and long-distance transport. Fe is actively remobilized from source (mature) leaves to sinks, and Fe levels in old leaves decline as senescence progresses (Himelblau & Amasino, 2001; Pottier et al., 2019). Recent evidence indicates that chloroplast Fe sequestration in ferritin and its regulated release are coupled to the initiation and progression of senescence (Gracheva et al., 2026). Concomitantly, nicotianamine, an Fe chelator that facilitates phloem-mediated long-distance Fe transport, increases during dark-induced senescence, consistent with enhanced Fe translocation to sink organs, while loss of nicotianamine synthesis results in retarded senescence in plants (Schuler et al., 2012; Shi et al., 2012). Besides, the -Fe-responsive FRO6 (FERRIC REDUCTASE 6) has been implicated as a regulator of leaf senescence within flowering-time control and leaf drought stress avoidance networks (Park et al., 2026; Swift et al., 2026). Together, these observations suggest that Fe homeostasis and senescence are tightly interlinked during reproductive development. However, whether Fe deficiency-linked regulatory mechanisms, particularly the Fe-responsive repressor PYE/IRO3, converge with master senescence regulators such as ORE1 to coordinate age-dependent leaf responses remains unresolved.

Studies in *A. thaliana* have transformed our understanding of Fe homeostasis, yet their transferability to crops remains an important question. Among the major monocot crops, non-cereals are particularly understudied with respect to Fe physiology. Banana (*Musa* spp.), a perennial monocotyledonous herb cultivated across tropical and subtropical regions, ranks among the most important staple crops worldwide and is the second most widely consumed fruit (Singh et al., 2025; Zahra et al., 2021). India is the largest producer (FAO, 2026). Although bananas are rich in minerals, vitamins, and fiber (Kaur et al., 2020), their Fe content is low relative to the recommended dietary allowance in India (ICMR, 2024; Khan et al., 2025). Only a few studies have focused on Fe homeostasis in banana (Cooper et al., 2025; Kumar et al., 2010; Yadav et al., 2017), and major gaps remain in our knowledge of how Fe and other metals are mobilized and allocated within vegetative organs. Banana is an attractive target for biofortification through precision gene editing (Das et al., 2025; Kaur et al., 2020; Sharma et al., 2025; Singh et al., 2025), and gene-edited lines can be evaluated under controlled outdoor conditions in India (Awasthi et al., 2022; Kaur et al., 2020). Given its nutritional importance and global reach, elucidating the genetic mechanisms that govern Fe homeostasis in banana is both timely and essential for guiding effective Fe biofortification.

Here, by integrating mutant physiology, ionomic profiling, and comparative transcriptomics in *A. thaliana*, we reveal an unanticipated function of the bHLH transcription factor PYE/IRO3 as a suppressor of premature senescence of old leaves under Fe limitation. Gene-edited banana lines indicate that *MaIRO3* similarly affects micronutrient homeostasis and leaf senescence under alkaline soil stress. These results identify PYE/IRO3 as a pivotal node linking Fe deficiency signaling with the senescence signaling and as a potential target for biofortification and stress-resilient crop improvement.

## Materials and Methods

### *A. thaliana* materials and growth conditions

*Arabidopsis thaliana* ecotype Columbia-*0* (Col-*0*) was used as the wild type in this study. The T-DNA loss-of-function mutant lines *pye-1* (SALK_021217) and *ore1-1* (SALK_090154) have been described previously (Long et al., 2010; Rankenberg et al., 2024). Double homozygous mutant *pye-1 ore1-1* was generated by crossing, multiplication and selection via genotyping. All lines were propagated, and the insertions were confirmed by genotyping PCR using the primers listed in Supplementary Table S1.

*Arabidopsis* seeds were germinated as described (Lichtblau et al., 2022). Surface-sterilized seeds were stratified for 48 h in the dark at 4°C and germinated vertically on half-strength Hoagland medium containing 1% (w/v) sucrose, 1.4% (w/v) plant agar (Duchefa), and 50 µM FeNaEDTA. After 2 weeks, seedlings of homogeneous size were transferred to quarter-strength Hoagland solution (macronutrients: 0.375 mM MgSO_4_, 0.75 mM Ca(NO_3_)_2_, 0.25 mM KH_2_PO_4_, 0.625 mM KNO_3_; micronutrients: 5 µM MnSO_4_, 1 µM ZnSO_4_, 0.75 µM CuSO_4_, 0.0375 µM (NH_4_)_6_Mo_7_O_24_, 25 µM KCl, 25 µM H_3_BO_3_). Plants were further cultured until the bolting stage (Ngigi et al., 2025) before harvesting and analysis. 24 plants were grown together in a hydroponic box per treatment condition, and the plant materials of 4-5 plants were pooled in a single biological replicate, unless otherwise indicated. Fe-sufficient medium (+Fe) was supplemented with 25 µM FeNaEDTA, whereas no Fe was added to Fe-deficient medium (-Fe). The hydroponic medium was replaced twice weekly with freshly prepared, aerated medium. All plants were grown under controlled conditions with a 16-h/8-h light/dark photoperiod, 100-120 µmol m^-2^ s^-1^ light intensity, 22°C/20°C day/night temperature, and 60% relative humidity.

### Banana *IRO3* identification, generation of gene-edited plants, and cultivation

*In silico* analysis and BLAST searches identified *MaIRO3*, a *PYE* ortholog, in banana (*Musa* spp.). The genomic and coding sequences (CDS) were aligned in Gene Structure Display Server 2.0 (GSDS 2.0) to analyze the exon-intron structure (Hu et al., 2015). The MaIRO3 protein was checked for the conserved bHLH domain using the NCBI-CDD and Pfam domain analysis tools (Marchler-Bauer et al., 2015). Phylogenetic analysis was performed in MEGA10 using the neighbor-joining method with 1,000 bootstrap replicates (Supplementary Fig. S1A). A target-specific gRNA was designed based on the full-length *MaIRO3* CDS using the Breaking-Cas tool as described (Oliveros et al., 2016). A 20-bp target sequence with an NGG protospacer adjacent motif (PAM) at the 3’ end was selected for *MaIRO3* targeting in banana cultivar (cv.) Rasthali (Supplementary Fig. S1B). The selected gRNA had an efficiency score of 99.8% and two predicted off-target sites, both in intergenic regions of the banana genome. Oligonucleotides were annealed and phosphorylated to generate an oligo duplex, which was ligated into the *Bsa*I-digested pRGEB31 vector as previously described (Xie & Yang, 2013). The recombinant plasmid was isolated, sequenced, and transformed into *Agrobacterium tumefaciens* strain AGL1 (Supplementary Fig. S1C). Gene-edited plants were generated according to the flowchart in Supplementary Fig. S1D. Male flower buds of banana cv. Rasthali grown at the BRIC - National Agri-Food and Biomanufacturing Institute (BRIC-NABI), Mohali, Punjab, India, were harvested to generate embryogenic cell suspension (ECS) cultures (Kaur et al., 2017). ECS were transformed with the *MaIRO3* CRISPR/Cas9 construct, co-cultivated for three days, and then rinsed with sterile cefotaxime solution (200 mg/L) to eliminate *A. tumefaciens* overgrowth. Cells were subsequently cultured on embryo regeneration, germination, and rooting media supplemented with cefotaxime (250 mg/L) and hygromycin (30 mg/L) (Shivani & Tiwari, 2019). Non-edited control plants were regenerated from the same ECS in the same manner, but without hygromycin selection. Putative edited plants were screened using Cas9-specific primers (Supplementary Table S1E). The target mutation in *MaIRO3* was confirmed by gene-specific PCR, subcloning into pJET and sequencing of up to six PCR fragment subclones per plant using an Applied Biosystems 3500xL Genetic Analyzer (Thermo Fisher Scientific, USA) (Supplementary Fig. S1E). Induced mutations were confirmed by alignment to the reference genome using MultAlin (http://multalin.toulouse.inra.fr/multalin/) (Supplementary Fig. S1E). The IRO3 target gene sequence in the A and B genomes was identical. For plants 1, 15 and 18, all six subclones carried an identical mutation, consistent with editing of all three alleles and homoallelic mutations. Additionally, all edited plants tested positive for Cas9 by PCR. Therefore, they classified as Cas9-positive transgenic plants. Banana cultures were maintained in tissue culture chambers (Percival, USA) and growth chambers (Conviron, Canada) depending on their developmental stage. Acclimatized, well-rooted individual plants, resulting from one individual gene editing event, were transferred to potted soil (pH 7.5-8.0) and maintained in a greenhouse. After hardening, the mutant plants were transferred to a containment net house with alkaline soil in accordance with the “Regulation and Guidelines for Recombinant DNA Research and Biocontainment, 2017” issued by the Government of India and approved by the Institutional Biosafety Committee (IBSC) of BRIC-NABI. The net house was covered with 0.19-mm stainless steel mesh to allow airflow. Analyses were conducted with individual gene-edited plants’ leaves, that were dissected to yield three replicate samples (Supplementary Fig. S1F).

### Plant morphological analysis and harvesting of old and young leaves

*Arabidopsis* rosette area was measured as reported (Ngigi et al., 2025). Aerial images of rosettes were acquired with a digital camera (Sony Alpha 6000) and processed using ImageJ. Rosette area was determined as the area enclosed by the most expanded leaves. A total of 5-18 plants per genotype and treatment were used for rosette area quantification. Shoot and root fresh weights were measured separately. Roots were cut below the rosette and gently blotted dry with tissue paper before weighing. Shoot fresh weights included all intact aboveground organs, including rosette leaves, inflorescence stems, and emerging buds. Machine-assisted rosette phenotyping was conducted with a PlantEye F600 (Phenospex, Heerlen, The Netherlands), and data were analyzed with HortControl software (Phena version 2.0, HortControl version 3.14) as previously described (Knopf & Bauer, 2025).

Old and young leaves of *A. thaliana* were distinguished based on petiole length, leaf base angle, blade circularity, and abaxial-adaxial trichome density (Huijser & Schmid, 2011) and distinguished as in (Ngigi et al., 2025). Old leaves and young leaves were sampled at the bolting stage and according to (Ngigi et al., 2025) for measurements from a total of 12 plants. In the soil-grown edited and non-edited (control) banana plants, old and young leaves were distinguished based on their leaf position. A leaf sample was taken from the distal ends of old and young leaves, ground, and divided into three replicates for RT-qPCR and ICP-MS analyses (Supplemental Fig. S1G).

### Photosynthetic activity and chlorophyll measurement

Relative chlorophyll content in *Arabidopsis* old and young leaves was determined as SPAD (Soil Plant Analysis Development) values using a SPAD 502 Plus Chlorophyll Meter (Spectrum Technologies, Inc.). Similar measurements were carried out on banana non-edited control and edited lines.

Chlorophyll fluorescence in *Arabidopsis* leaves was measured as described previously (Kunz et al., 2009). Four-week-old plants grown under long-day conditions were transferred to +Fe or -Fe conditions for 3 days. Leaf photosynthetic activity was then determined as the maximum quantum yield of PSII (Fv/Fm) using an imaging PAM (Hexagon Imaging PAM, Walz) after 30 min of dark acclimation.

### Elemental analysis

Mineral elements were measured by ICP-MS (inductively coupled plasma mass spectrometry; Agilent 7700). *Arabidopsis* leaves and roots were harvested (pooled samples of 4-5 plants per biological replicate). *Arabidopsis* roots were washed once in Tris-EDTA buffer (20 mM Tris, 5 mM EDTA, pH 8.0) to remove apoplastic Fe and other metals and rinsed three times with deionized water. Banana leaves were harvested from gene edited and control plants in a single biological replicate and divided into three technical replicates. Banana leaves were rinsed at least three times to remove dirt in deionized water. Plant material was dried at 65°C for at least 3 days, and 1 ml of 67% TraceMetal Grade nitric acid was added before boiling until the material was completely dissolved. Elements were analyzed as previously described (Ngigi et al., 2025). Maps of metal contents in different plant organs were visualized in R using the ggPlantmap package as previously described (Jo & Kajala, 2024).

### X-ray fluorescence (XRF) imaging

Arabidopsis old and young leaves were harvested from four-week-old plants after 3 days of exposure to +Fe or -Fe. Leaves were washed, rinsed, and dried in an oven at 65°C under slight pressure to keep them completely flat until fully dry. Samples were mounted on X-ray-transparent film (4 µm, Ultralene). Element distribution in the leaf lamina was measured by XRF imaging using an XGT-7200 V (Horiba, Japan). Measurements were carried out under vacuum at room temperature. A 100-µm-diameter X-ray guide tube was used to collimate the emission of the rhodium X-ray tube (operated at 50 kV and 1 mA). Mapping areas were tailored to individual leaf dimensions (ranging up to approximately 10 × 10 mm to cover the leaf lamina), resulting in a pixel size of 20 to 30 µm (scan time of 1,000 s per image frame at 512 pixels rows). Data were processed by multidimensional analysis using HyperSpy (version 1.7.5) in Python 3.11. Visualization and arithmetic calculations on normalized pixel intensities were performed using ImageJ Fiji. Pixel intensities of the elements in each leaf were averaged and normalized to background signal intensity. For each condition, two to three leaves were imaged. Trichome regions were identified by thresholding the Ca Kα signal followed by morphological filtering (MorphoLibJ plugin in ImageJ Fiji https://imagej.net/plugins/morpholibj). Statistical comparisons between lines, leaf ages, and treatments were performed using one-way ANOVA with multiple comparison tests, and figures were generated in R.

### ROS assay

*In vivo* ROS accumulation was visualized as described previously (Fichman et al., 2019). Briefly, live plants were placed in a closed chamber and fumigated for 30 min using a mini nebulizer (Punasi Direct, Hong Kong, China) with the ROS-sensitive probe carboxy-H_2_DCFDA (Millipore Sigma, St. Louis, MO, USA) dissolved in 50 mM phosphate buffer (pH 7.4). H_2_DCFDA is cell-permeable and, after intracellular deacetylation, is oxidized by ROS to highly fluorescent dichlorofluorescein (DCF). Fluorescence images were acquired with previously optimized settings (f/2, 2-s exposure, excitation/emission 480/520 nm) using an IVIS Lumina S5 platform (PerkinElmer, Waltham, MA, USA). Images were captured every 60 s for 30 min and analyzed using IVIS software version 4.7.2 (PerkinElmer). Three plants per treatment and line were imaged and one representative selected for illustration.

### Hydrogen peroxide (H_2_O_2_) assay

H_2_O_2_ content was analyzed using the Amplex™ Red Hydrogen Peroxide Assay Kit (Thermo Fisher Scientific) as previously described (Brumbarova et al., 2016). *Arabidopsis* leaves and roots from 4-week-old plants were shock-frozen in liquid nitrogen and ground to a fine powder. Pulverized material (30 mg) was resuspended in 200 µL of ice-cold 20 mM phosphate buffer (K_2_HPO_4_, pH 6.5) and centrifuged, and the supernatant was collected. Sample extract (25 µL) was added to Amplex Red reagent (10-acetyl-3,7-dihydroxyphenoxazine) and 0.2 U/mL horseradish peroxidase in a final reaction volume of 50 µL, followed by incubation at room temperature for 30 min in the dark. Resorufin production was detected by fluorescence (excitation/emission 545/590 nm) using a plate reader (Tecan Infinite® M200 Pro). H_2_O_2_ content was determined from an H_2_O_2_ standard curve. Sample and Amplex Red reagent blanks were included as negative controls to account for background fluorescence from pigments and non-enzymatic oxidation. 4-5 plants per treatment and line were pooled for a single biological replicate.

### RNA sequencing and analysis

*Arabidopsis* wild-type and *pye-1* mutant plants were cultured for 4 weeks before being shifted to control (+Fe) or -Fe conditions. Leaves were harvested 1 and 3 days later and pulverized in a tissue homogenizer (Precellys 24 - Peqlab, Germany). Material from 4-5 plants per treatment and line were pooled for a single biological replicate. Total RNA was isolated using a plant RNA miniprep kit (Qiagen, Germany). Three independent biological replicates, each consisting of pooled material from 4-5 plants, were used per condition and genotype. Traces of genomic DNA were removed by on-column DNase digestion (Qiagen, Germany). The quantity and quality of eluted RNA were assessed with a Fragment Analyzer (Advanced Analytical Technologies), and samples with an RNA quality number above 7.5 (RQN > 7.5) were processed further for RNA-seq library preparation. RNA-seq libraries were prepared using the Illumina VAHTS Universal V6 Library Prep Kit and sequenced on an Illumina NextSeq2000 as 150-bp single-end reads with an expected output of 22 million reads/sample. Library preparation and sequencing were performed at the Genomics and Transcriptomics Laboratory of the Biologisch-Medizinisches Forschungszentrum, BMFZ (Heinrich Heine University Düsseldorf, Germany). RNA-seq raw data have been deposited in a repository and will be publicly available upon manuscript acceptance (GEO accession number GSE341XXX).

Data preprocessing and statistical analysis were performed as described (Mai, 2025). In brief, checksums of the raw fastq files were verified for data quality control. Adapter trimming of single-end reads was performed using Trimmomatic, and the quality of trimmed reads was confirmed using FastQC. Reads were aligned to the most recent *A. thaliana* genome assembly (*TAIR10*) with Kallisto. Each mapped gene was indexed, quantified by estimated counts, normalized to transcripts per million (TPM), and annotated with the respective gene name. Variability between biological replicates was assessed by principal component analysis (PCA) of TPM values. Differentially expressed genes were identified in R (version 4.5.0) using *edgeR*, with Bonferroni correction (p < 0.01). Fold changes of pairwise comparisons were calculated between treatment conditions, leaves, and lines. Differentially expressed genes (DEGs) significantly regulated in at least one pairwise comparison witha fold change above or below 0 with Bonferroni-adjusted P<0.01 were considered statistically up- or downregulated, respectively. The Fe and metal homeostasis gene lists used for functional enrichment analysis have been described previously (Mai et al., 2023). Heatmaps of log fold changes of the pairwise comparisons were generated with the R package *pheatmap*. Gene ontology (GO) enrichment analysis of DEGs in the selected comparisons was performed using the classic Fisher’s exact test (p < 0.05) with the *topGO* R package. The latest *Arabidopsis thaliana* GO term annotations were obtained from *EnsemblPlants*. Driver GO terms and significantly enriched terms were analyzed using the g:Profiler web version as described (Kolberg et al., 2023). Full lists of differentially expressed genes in the various comparisons are found in Supplementary Tables S2-S6 and Supplementary Tables S7-S8. Full lists with GO term and enrichment studied are compiled in Supplementary Tables S9-S25.

### Real-time quantitative PCR analysis

Gene expression analysis by reverse transcription quantitative PCR (RT-qPCR) was performed according to (Ngigi & Bauer, 2023). *Arabidopsis* old and young leaf samples were harvested from plants grown under +Fe and -Fe conditions and immediately frozen in liquid nitrogen until further processing. Arabidopsis issue of 4-5 plants per treatment and line were pooled for a single biological replicate. Banana old and young leaves were harvested from individual soil-grown plants and processed likewise as a single biological replicate per gene editing event. Plant material was ground to a fine powder in a tissue homogenizer (Precellys 24 - Peqlab, Germany). Total RNA was isolated using a plant RNA kit (Qiagen, Germany). Eluted RNA (1 µg) was treated with DNase to remove genomic DNA, followed by first-strand cDNA synthesis using the RevertAid kit (Thermo Fisher Scientific, Germany). qPCR was performed using SYBR Green chemistry, and data were quality-checked and processed according to (Ngigi & Bauer, 2023). For *Arabidopsis*, absolute normalized gene expression was calculated based on mass standards, using *EF1B-ALPHA2* as the reference gene (Ngigi & Bauer, 2023). For banana, relative normalized gene expression was determined by the ΔΔCq method using *ACTIN1* as the reference gene, based on previous establishment (Awasthi et al., 2022; Chaudhary et al., 2026a; Chaudhary et al., 2026b; Singh et al., 2025). Primers used for gene expression analysis are listed in Supplementary Table S1.

### Statistical analysis

Statistical tests are specified in the figure legends. Data were analyzed by one-way or two-way ANOVA followed by Tukey’s post hoc test (Arabidopsis), or by one-way ANOVA followed by Dunnett’s test (banana, comparison with the non-edited control), with P < 0.05 considered significant.

## Accession numbers

Sequence data from this article can be found in the Arabidopsis Genome Initiative or GenBank/EMBL databases under the following accession numbers: PYE (AT3G47640) and ORE1 (AT5G39610). RNA-seq data have been deposited in the NCBI Gene Expression Omnibus (GEO) under accession number GSE341XXX.

## Results

### *pye-1* plants are impaired in rosette leaf growth, and their old leaves turn chlorotic under - Fe

We were interested in the functional roles that the transcription factor PYE may play in old and young leaves of *A. thaliana*. Old and young rosette leaves of the wild type (WT) differ in their responses to 3-day Fe deprivation (-Fe) shortly before and at bolting, a developmental stage at which -Fe response genes, including *PYE*, are highly expressed (Ngigi et al., 2025). Because *pye-1* mutant plants display leaf chlorosis and leaf bleaching phenotypes in certain environments (Akmakjian et al., 2021; Knopf & Bauer, 2025; Long et al., 2010), we tested the impact of PYE on old and young leaf physiology during a 3-day -Fe treatment applied at bolting, after 4 weeks of cultivation under long-day conditions (Fig. 1A). Both WT and *pye-1* plants had more expanded rosette leaves under Fe-sufficient control (+Fe) conditions than under -Fe (Fig. 1B; Supplementary Fig. S2A-B), in agreement with previous findings for the WT (Ngigi et al., 2025). Shoot and root biomass were reduced at -Fe versus +Fe in both genotypes, and *pye-1* had lower shoot and root biomass than the WT under both conditions (Supplementary Fig. S2C-D). Importantly, *pye-1* old leaves, unlike those of the WT, showed strong chlorosis, as confirmed by lower SPAD values indicative of reduced chlorophyll content (Fig. 1B-C). In contrast, the SPAD values of *pye-1* and WT young leaves did not differ at -Fe (Fig. 1D). PSII efficiency (Fv/Fm) was not significantly lower in *pye-1* than in WT old leaves; however, it was significantly decreased at -Fe versus +Fe in *pye-1* old leaves (Supplementary Fig. S2E). In sum, *pye-1* plants display an old-leaf chlorosis phenotype associated with reduced chlorophyll content and a -Fe-dependent decrease in PSII efficiency.

**Figure 1.**
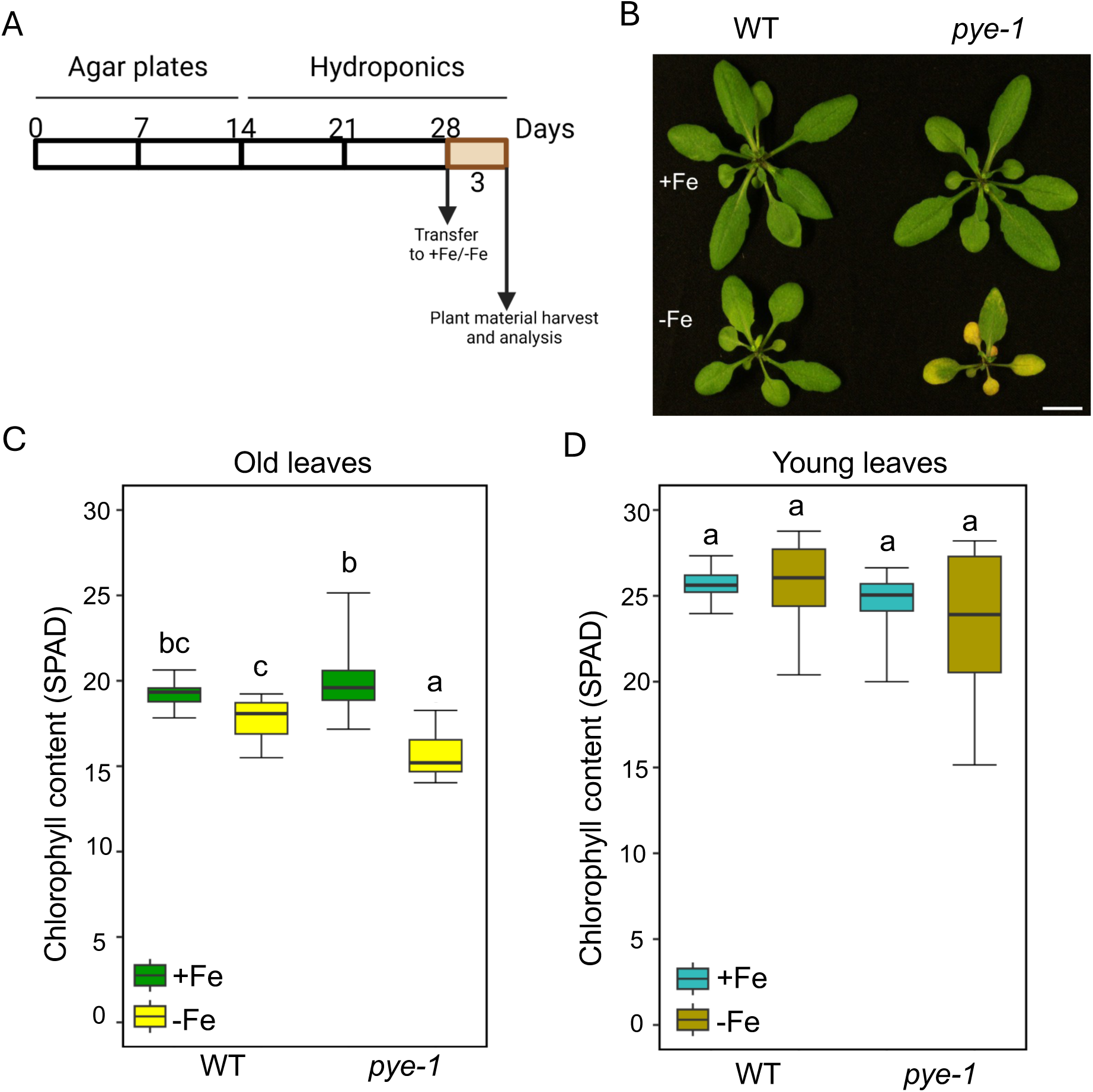
Knockout of PYE promotes leaf age-specific chlorosis and impaired photosynthesis under Fe deficiency. (A) Timeline of plant growth until analysis. (B) Representative images of plants at 31 days, wild type (WT) and *pye-1*, after transfer to +Fe (control) and –Fe for 3 days. Scale bar = 1cm. (C_D) SPAD values indicating relative chlorophyll content in (C) old and (D) young leaves. Data are represented in boxplots; horizontal lines inside the boxes are medians, lower and upper boundaries are the 25th and 75th percentiles, whiskers denote the data range. n = 12. Different letters on top of each bar indicate significant differences according to one-way Analysis of Variance (ANOVA) and Tukey’s post hoc test (P < 0.05).

### *pye-1* old leaves have altered micronutrient levels

Fe deficiency affects not only Fe levels but also those of other metals in plants (Hanikenne et al., 2021; Ngigi et al., 2025; Wairich et al., 2025). PYE represses genes for Fe and metal mobilization and redistribution (Lichtblau et al., 2024; Long et al., 2010). Hence, the leaf chlorosis of *pye-1* could be caused by reduced leaf Fe levels or altered levels of other metals, as is the case in other mutants (Gao et al., 2020, 2024; Henriques et al., 2002; Klatte et al., 2009; Maurer et al., 2014; Schuler et al., 2012). We tested this by elemental profiling using inductively coupled plasma mass spectrometry (ICP-MS).

First, we investigated metal levels in leaves. Strikingly, Fe levels did not differ significantly between WT and *pye-1* young or old leaves under either +Fe or -Fe conditions, whereas Fe levels were lower at -Fe than at +Fe in both lines and leaf types (Fig. 2A-B; Supplementary Fig. S3A). Fe nevertheless tended to be higher in *pye-1* than in WT old leaves at -Fe (Supplementary Fig. S3A). In contrast, Zn and Mn levels differed between WT and *pye-1*: both were higher in *pye-1* old leaves than in the corresponding WT leaves (Fig. 2C-D; Supplementary Fig. S3B-C). Mn and Zn levels also responded to Fe supply in the wild type. Zn contents were significantly lower in WT young and old leaves under -Fe versus +Fe, and Mn contents were significantly lower in WT old leaves at -Fe versus +Fe, whereas no such significant differences were found in *pye-1* (Fig. 2C-D; Supplementary Fig. S3B-C). Cu levels were lower in *pye-1* than in WT young leaves at -Fe, and no other differences between WT and mutant were apparent. Cu levels were also elevated in WT young leaves at -Fe versus +Fe, which was not the case in *pye-1* young leaves (Supplementary Fig. S3D). Cu levels in old leaves did not differ significantly between mutant and WT (Supplementary Fig. S3D).

**Figure 2.**
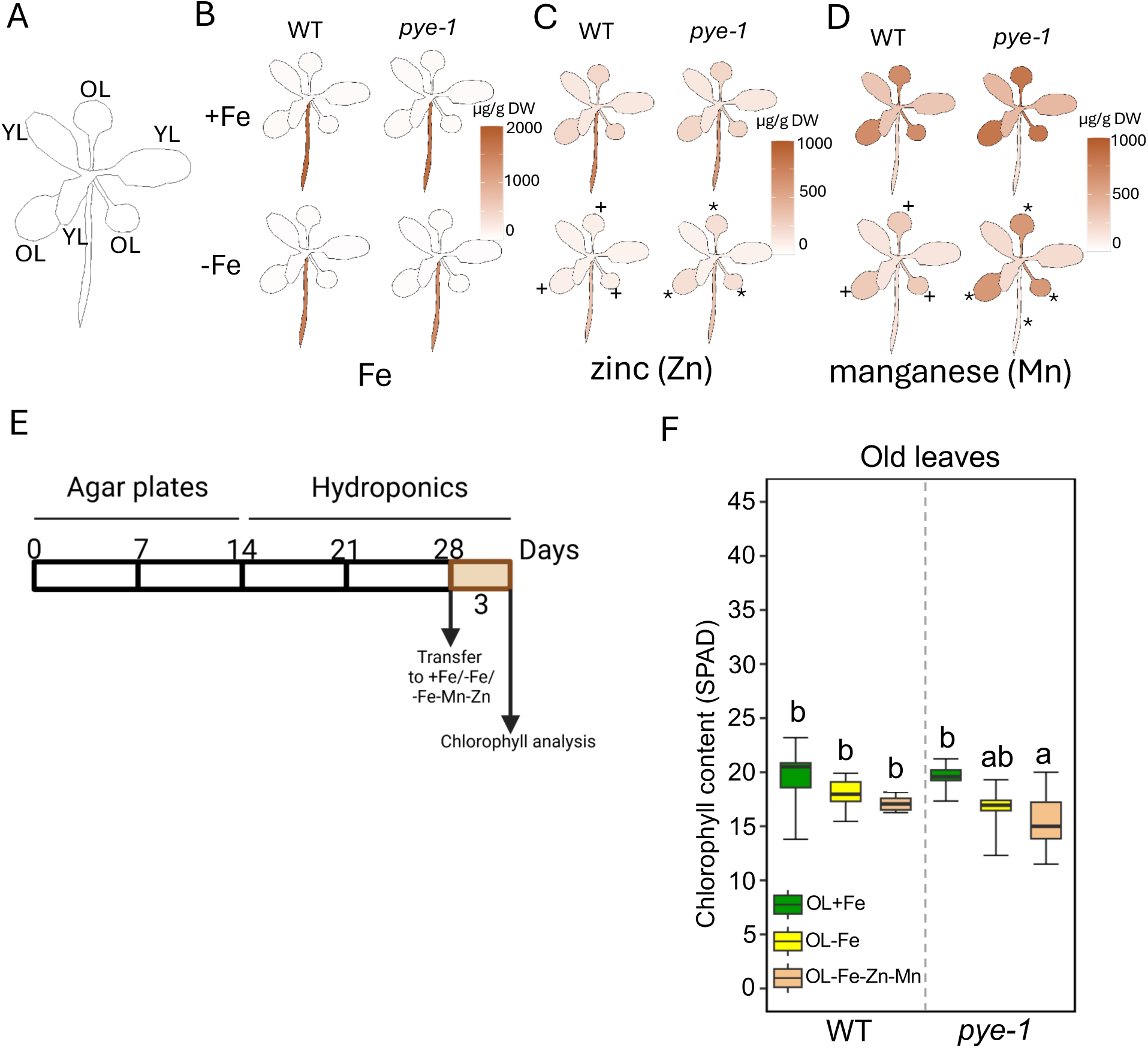
Zn and Mn accumulate in pye-1 old leaves under Fe deficiency. (A-D) Zn and Mn contents per dry weight in 4-week-old plants, wild type (WT) and pye-1, at +Fe (control) or –Fe for 3 days. (A) Plant map illustration of a plant with old leaves (OL), young leaves (YL) and roots. (B-D) Color-coded plant maps showing (B) Fe, (C) Zn, (D) Mn contents per dry weight. Elements are independently visualized in both genotypes under +Fe and –Fe conditions. Plant maps were created in RStudio with ggPlantmap package as described by (Jo and Kajala 2024). Significant differences are marked by * for comparisons between pye-1 and WT; + for comparisons of –Fe versus +Fe. n = 4-5. (E-F) Plant growth experiment with simultaneous removal of Fe, Zn and Mn (experimental conditions +Fe; -Fe; -Fe-Zn-Mn). (E) Timeline of plant growth until analysis. (F) SPAD values indicating relative chlorophyll content in old leaves. Data are represented in boxplots; horizontal lines inside the boxes are medians, lower and upper boundaries are the 25th and 75th percentiles, and whiskers denote the data range. n = 9-14. Different letters on top of each bar indicate significant differences according to one-way Analysis of Variance (ANOVA) and Tukey’s post hoc test (P < 0.05).

Next, we analyzed metals in roots. Root Fe contents did not differ significantly between WT and *pye-1* plants or between +Fe and -Fe treatments (Fig. 2B; Supplementary Fig. S3E). Root Zn levels were lower at -Fe versus +Fe in both lines but did not differ between WT and *pye-1* plants (Fig. 2C; Supplementary Fig. S3F). Root Mn levels were also significantly lower in both genotypes at -Fe versus +Fe and were further reduced in *pye-1* compared with the WT at -Fe (Fig. 2D; Supplementary Fig. S3G). Cu levels were increased in WT and mutant roots at -Fe versus +Fe, with no difference between the genotypes (Supplementary Fig. S3H, I).

Taken together, both lines responded to the +Fe and -Fe treatments, and the Fe, Mn, Zn, and Cu contents in the WT were consistent with previous results at the rosette and bolting stages (Ngigi et al., 2025). In *pye-1*, -Fe affected Zn and Mn levels in old leaves (higher than in the WT), Cu levels in young leaves (lower than in the WT), and Mn levels in roots (lower than in the WT), whereas Fe levels did not differ between *pye-1* and the WT.

Based on the metal profiling, the old-leaf chlorosis of *pye-1* under -Fe was unlikely caused by a lack of Fe, but possibly by enhanced uptake of Mn and Zn. We therefore asked whether the -Fe chlorosis of *pye-1* old leaves could be alleviated by simultaneously omitting Fe, Mn, and Zn from the growth medium (Fig. 2E). Mn and Zn deficiency has previously been shown to rescue -Fe leaf chlorosis (Eroglu et al., 2016; Le¡ková et al., 2017; Stanton et al., 2023). Surprisingly, under -Fe -Mn -Zn conditions, the chlorosis of *pye-1* old leaves was not alleviated, and their SPAD values were significantly reduced compared with the WT (Fig. 2F). In this experiment, the old leaf chlorophyll content of *pye-1* was not significantly reduced at -Fe compared with +Fe, yet there was a visible trend (Fig. 2F; see Fig. 1C). Thus, Zn and Mn uptake during the 3-day -Fe treatment was also unlikely to be the cause of the chlorosis phenotype of *pye-1*.

The localization of elements within leaf tissues may provide further insights. We therefore imaged calcium (Ca), Fe, Mn, and Zn along the leaf lamina using X-ray fluorescence (XRF). XRF imaging is a non-destructive method that provides spatial resolution and simultaneous detection of multiple elements in the same leaf tissue (Gracheva et al., 2022). Ca XRF maps identified leaf trichomes and veins and served as controls (Supplementary Fig. S4A). In old leaves, Fe was evenly distributed along the leaf lamina of both WT and *pye-1* (Supplementary Fig. S4B). The localization of Mn differed from that of Fe; Mn was predominantly localized in trichomes at the leaf tip and base in the WT, but only at the leaf tip and not the base in *pye-1,* especially under -Fe. In young WT leaves, Fe was detected along the lamina and midvein, whereas Mn was localized in trichome spots at the leaf tip and margins under both +Fe and - Fe (Supplementary Fig. S4B). A similar pattern was detected in *pye-1* young leaves. Ca intensities did not change in WT and *pye-1* leaves under +Fe and -Fe (Supplementary Fig. S4C), enabling normalizing to Ca. Normalized Fe counts in the distal regions of old and young leaves did not differ between WT and *pye-1* (Supplementary Fig. S4D). Notably, normalized Mn counts were higher in *pye-1* than in WT old leaves at -Fe, but not in young leaves. Moreover, Mn counts decreased at -Fe versus +Fe in both leaf types of the WT, but not of *pye-1* (Supplementary Fig. S4E). Zn levels in the distal leaf areas did not differ between WT and *pye-1* old or young leaves, nor between -Fe and +Fe (Supplementary Fig. S4F-G). Thus, XRF imaging was suitable for detecting differences in metal localization between WT and mutant, and it confirmed Mn accumulation in *pye-1* old leaves, which was detected in trichomes of the distal leaf area.

### Fe and metal homeostasis genes are differentially regulated in a leaf-specific manner in *pye-1*

Comparative transcriptomics by RNA-Seq provides clues about the physiological status of mutant leaves, and we expected such an analysis to reveal potential causes of the old-leaf chlorosis of *pye-1*. We examined transcriptome differences between *pye-1* and the WT in a leaf-age- and Fe-treatment-specific manner after 1 and 3 days of treatment (overview flowchart of plant growth for RNA-Seq in Supplementary Fig. S5A; differentially regulated gene lists in Supplementary Tables S2-S6). In a principal component analysis (PCA), PC1, explaining 28% of the variance, separated samples according to Fe availability, indicating that Fe status is a major driver of gene expression variation. WT and *pye-1* samples clustered separately at +Fe and -Fe along PC1 (Fig. 3A). Remarkably, depending on the organ type there is up to a tenfold difference in the number of differentially expressed genes between *pye-1* and WT at +Fe (Table S2) versus -Fe, indicating that the *pye-1* transcriptome phenotype is largely -Fe-dependent. PC2, accounting for 16.8% of the variance, separated the samples by leaf type, that is, old and young leaves of both lines at +Fe and -Fe, confirming leaf developmental age as a major determinant of gene expression variation in addition to Fe availability (Fig. 3A). Notably, the separation of old and young WT and *pye-1* leaves along PC2 at +Fe indicates that leaf developmental age accounts for differences in baseline gene expression. Importantly, samples at +Fe did not cluster by time point, indicating that temporal changes in gene expression between treatment days 1 and 3 were minimal under +Fe conditions (Fig. 3A). Remarkably, WT and *pye-1* old leaves clustered more distinctly at day 3 than at day 1 -Fe (Fig. 3A), highlighting a time-dependent, altered transcriptional response in *pye-1* compared with the WT that paralleled the old-leaf chlorosis of *pye-1*. In contrast, young leaves of both lines clustered closely at -Fe at both day 1 and day 3. Together, these results demonstrate that Fe availability, leaf developmental age, and genotype all contribute to the distinct transcriptomic responses.

**Figure 3.**
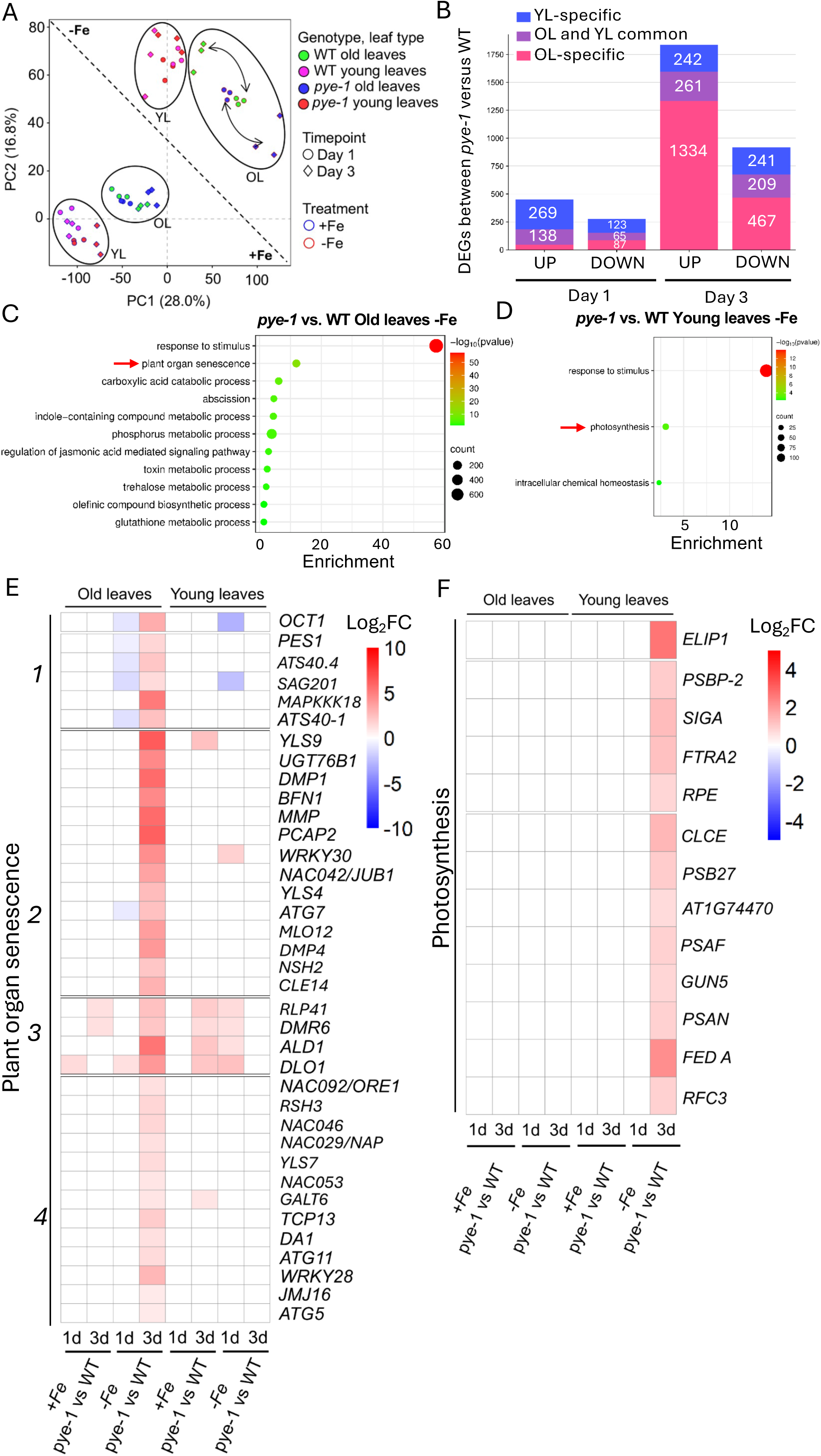
Senescence is induced in *pye-1* old leaves at day 3 under Fe deficiency. (A) Principal component analysis (PCA) with clustering of old leaf (OL) and young leaf (YL) samples from wild type (WT) and *pye-1* mutant transcriptome profiles. PC1 and PC2 (left panel) separated samples according to Fe condition and genotype. PCA analysis was computed using mean transcripts per million (tpm) values of the highest abundant transcript variant (isoform) of each gene. Arrows indicate shifts in sample clustering between day 1 and 3. *n* = 3. (B) Summary of differentially expressed genes (DEGs) regulated in *pye-1* versus WT OL and YL under –Fe. DEG cut-off, fold change (FC) ≥ 0 or ≤ 0, adjusted P-values by Bonferroni corrections at P-value < 0.01. UP, upregulated in *pye-1* versus WT; DOWN, downregulated in *pye-1* versus WT at -Fe. (C-D) Gene ontology (GO) term enrichment of biological processes specifically enriched in *pye-1* versus WT OL and YL at 3 days of – Fe. Red arrows denote terms specified below. (E-F) Expression heatmap of GO terms with (E) plant senescence genes and (F) photosynthesis genes in *pye-1* vs. WT OL and YL under + and -Fe. Expression patterns are normalized Z-scores using log_2_ fold changes (FC) of every gene across all comparisons. Scale shows variations in gene expression from the lowest to highest abundant transcripts. Hierarchical clustering by Ward.D2. Cluster numbers in (E) denote gene expression patterns/groups in OL and YL WT and *pye-1* samples. Datasets in Supplementary Tables S2-S6 (differentially regulated genes), S7-S8 (differential regulation of Fe homeostasis genes), S9-S25 (GO term enrichment).

A closer look at the data revealed that more than three times as many differentially expressed genes (DEGs) were up- or downregulated in *pye-1* versus WT leaves at day 3 than at day 1, about two-thirds of which were old-leaf-specific (Fig. 3B). Metal homeostasis genes, as compiled by (Mai et al., 2023), followed this trend (Supplementary Tables S7-S8). At day 1, 138 of the upregulated DEGs were shared between old and young leaves. Among them were the so-called “FIT-independent” Fe deficiency marker genes, which are closely co-expressed and jointly controlled by bHLH IVb and IVc transcription factors that govern Fe signaling and the mobilization of Fe and metals at the whole-plant level (Schwarz & Bauer, 2020), including *IMA1/2/3, NAS4, BTSL1, BHLH38/39/100/101, BTS, MYB10, OPT3, ZIF1, NRAMP4* and *VTL2* (Supplementary Fig. S5). Interestingly, several of these genes are repressed by PYE (Long et al., 2010), indicating that their upregulation within 1 day after the shift to -Fe may be directly linked to the loss of PYE function. In young leaves, the Fe sufficiency marker genes *NAS3* and *FER1* were upregulated, suggesting that Fe may become available in young leaves (Supplementary Fig. S5). Sixty-five genes were commonly downregulated in *pye-1* old and young leaves at -Fe compared with the WT (Fig. 3B; Supplementary Fig. S5). Among the downregulated genes, the Fe and Mn transporter gene *NRAMP6* is noteworthy, as it was downregulated in young leaves (Supplementary Fig. S5). *NRAMP6* is a -Fe marker in leaves, and the encoded protein mediates intracellular Fe and metal trafficking and has been linked to heavy metal sensitivity (Cailliatte et al., 2009; Li et al., 2022). Hence, *NRAMP6* downregulation may help young *pye-1* leaves cope with released Fe and Mn.

At day 3, the expression patterns of Fe homeostasis genes diverged from those at day 1. Fe sufficiency marker genes such as *NAS3* and *FER1* were upregulated in both old and young leaves of *pye-1* versus the WT, whereas the “FIT-independent” -Fe marker genes split into groups; some continued to be expressed at higher levels in *pye-1* than in the WT in either old leaves (e.g., *NRAMP3*) or young leaves (e.g., *NRAMP4*), whereas others were downregulated in old leaves (e.g., *OPT3*) (Supplementary Fig. S5). Furthermore, genes encoding metal-NA chelate transporters such as *YSL1*, heavy metal transporters such as *HMP19/20* and *HMA5*, the ABC transporters *ABCG1/21/31*, and other proteins such as *PCAP1*, *GSTL1* and *ZIFL1* were also upregulated in *pye-1* versus WT old leaves at day 3, whereas the ABC efflux transporter genes *ABCG14/19/32/34*, the metal mobilization genes *NAS1/4*, and the heavy metal transporter gene *HMP18* were downregulated (Supplementary Fig. S5). Of particular interest were three metal transporter genes, namely the Mn transporter gene *MTP11*, the Zn transporter gene *HMA2*, and the Cu transporter gene *HMA8*, all downregulated in *pye-1* versus WT old leaves at -Fe (Supplementary Tables S7-S8). The downregulation of *MTP11*, *HMA2*, and *HMA8* in *pye-1* old leaves at day 3 may be associated with altered metal homeostasis. In young leaves, on the other hand, but not in old leaves, genes encoding the vacuolar transporter *NRAMP4*, the heavy metal transporter *HMP33,* and the plastid Fe-S cluster exporter *NEET* were upregulated in *pye-1* versus the WT (Supplementary Fig. S5). In young leaves, expression of *ABCG5/27* and *PEN3* was downregulated (Supplementary Fig. S5B).

In sum, the transcriptome analysis provided important insight into the physiological status of *pye-1* old leaves under -Fe, with transcriptome differences between *pye-1* and the WT being most pronounced in old leaves at day 3 of -Fe. Importantly, many known *PYE* target genes were expressed at higher levels in the mutant in both old and young leaves at day 1, but by day 3, this group of genes had split into up- and downregulated genes in either old and young leaves. This suggests that *pye-1* old and young leaves follow different physiological trajectories between day 1 and day 3 of -Fe. Moreover, the data indicated that leaf metal ion physiology was disturbed in *pye-1* compared with the WT as early as 1 day after the shift to -Fe.

### Leaf senescence is upregulated in *pye-1* old leaves

The distinct physiological trajectories of old and young *pye-1* leaves were intriguing. Suspecting that specific regulatory pathways would provide clues, we examined gene ontology (GO) term enrichment (full lists in Supplementary Tables S9-S25). Interestingly, the three most significantly enriched terms in *pye-1* old leaves at -Fe included plant organ senescence and carboxylic acid catabolic process (Fig. 3C). Molecular function terms related to catalytic activity and ion binding were also enriched. Terms downregulated in *pye-1* old leaves included polysaccharide metabolic process, amylopectin biosynthetic process, response to fructose, maltose metabolic process, and photosynthetic electron transport chain in chloroplasts. In young leaves, by contrast, GO terms related to photosynthesis and intracellular chemical homeostasis were upregulated (Fig. 3D), whereas depleted GO terms included response to external stimulus, glucosinolate metabolic process, lipid metabolic process, pectin catabolic process, glutamine biosynthetic process, and cell wall organization. Thus, the leaf transcriptome data point to enhanced senescence and chlorosis in *pye-1* old leaves and to photosynthesis-related processes in young leaves.

To further investigate the senescence responses in *pye-1*, we examined autophagy-related transcriptomic responses. Autophagy is a highly conserved, regulated process in which cells degrade and recycle their own components, such as proteins and organelles, by enclosing them in double-membrane autophagosomes that are delivered to the vacuole for degradation and nutrient recycling under abiotic stress (Avin-Wittenberg, 2019; Marshall & Vierstra, 2018). Our transcriptome data revealed that autophagy-related terms, including autophagy mechanism and cellular component disassembly, were enriched at day 1 in *pye-1* old leaves under -Fe compared with +Fe, but not in the WT (Supplementary Fig. S6A). Surprisingly, similar autophagy terms, as well as macroautophagy, autophagosome organization, cell death, and mitochondrion disassembly, were also enriched in young leaves (Supplementary Fig. S6B). Hence, although autophagy was apparent at -Fe in both old and young *pye-1* leaves at day 1, senescence programs were evident only in *pye-1* old leaves at day 3 of Fe limitation.

Leaf senescence is a tightly regulated process that enables nutrient remobilization from old leaves at the final developmental stage and is modulated by a network of transcription factors (Balazadeh et al., 2008, 2011; Balazadeh, Siddiqui, et al., 2010; Rankenberg et al., 2021). We therefore examined the differential regulation of senescence marker genes in *pye-1* versus WT old leaves at -Fe (Fig. 3E). The genes could be grouped into four gene expression patterns. In all groups, genes were upregulated in old leaves and downregulated in young leaves of *pye-1* versus the WT at day 3 of -Fe (Fig. 3E), whereas one group (hereby named group 3) consisted of genes up in *pye-1* versus WT old leaves at day 3 and young leaves at day 1 of -Fe (Fig. 3E). Notably, the groups 2 and 4 encoded senescence signaling regulators, namely the WRKY transcription factors WRKY28 and WRKY30 (Fig. 3E) and the NAC-domain transcription factors NAC042/JUB1, NAC046, NAC029/NAP (NAC-like, activated by AP3/PI), NAC053 and NAC092/ORE1 (ORESARA1), the latter encoding a hub regulator of age- and stress-dependent senescence (Cao et al., 2023). Moreover, *BFN1 (BIFUNCTIONAL NUCLEASE I*), a direct ORE1 target in senescence signaling (Matallana-Ramirez et al., 2013), was among the group 2 genes (Fig. 3E). In *pye-1* young leaves, on the other hand, genes related to photosynthesis, chlorophyll metabolism, and light responses were upregulated compared with the WT under -Fe (Fig. 3F). This PYE-dependent young-leaf gene cluster included a coherent set of induced markers for chloroplast and photosynthetic acclimation (e.g., *ELIP1*, *PSB27*, and *PSAF*), chlorophyll/tetrapyrrole metabolism (e.g., *GUN5*), and redox balance (e.g., *FTRA2*) (Gjindali & Johnson, 2023; Morales & Kaiser, 2020), consistent with young-leaf acclimation to -Fe.

In summary, GO term enrichment analysis is consistent with the distinct physiology of old and young *pye-1* leaves. Senescence signaling was prominent in *pye-1* old leaves, suggesting that, unlike young leaves, they were chlorotic because of premature leaf senescence. In contrast, light and photosynthetic acclimation pathways were activated in *pye-1* young leaves under - Fe conditions.

### Fe deficiency exacerbates ROS accumulation in *pye-1* leaves

Previous studies have reported that ROS, especially hydrogen peroxide (H_2_O_2_), play a role in the initiation and progression of senescence (Bresson et al., 2018; Zentgraf et al., 2022), and we therefore expected elevated ROS levels in *pye-1* leaves. Indeed, comparative transcriptomics revealed that oxidative stress markers were activated in *pye-1* versus WT leaves under -Fe (Supplementary Fig. S7A). Seven of ten ROS-related GO terms were enriched in *pye-1* old leaves after 1 day of -Fe, including regulation of flavonoid glucuronidation, hydrogen peroxide metabolic process, response to oxygen levels, response to oxidative stress, and ROS metabolic process. After 3 days of -Fe, two of these terms and one additional term, all related to hydrogen peroxide and ROS, were enriched. ROS-related terms were also enriched in *pye-1* young leaves, albeit with fewer marker genes overall than in old leaves (Supplementary Fig. S7A). Thus, ROS-related transcriptional responses occurred in all *pye-1* leaves but were more intense and appeared earlier in old leaves than in young leaves.

We then visualized ROS in rosette leaves by *in vivo* imaging using the IVIS Lumina S5 platform (McInturf et al., 2022) and quantified H_2_O_2_ levels. ROS signals were detected in WT old and young leaves, with no significant difference between +Fe and -Fe (Fig. 4A-C). ROS signals were similarly visible in *pye-1* leaves, but quantification of H_2_O_2_ levels revealed significant differences between +Fe and -Fe in old leaves, although not in young leaves (Fig. 4A-B). Compared with the WT, H_2_O_2_ levels were significantly elevated in both leaf types of *pye-1* under -Fe (Fig. 4B-C). In roots, H_2_O_2_ contents were lower than in leaves in both WT and *pye-1*, and *pye-1* roots had higher levels than WT roots under +Fe (Supplementary Fig. S7B).

**Figure 4.**
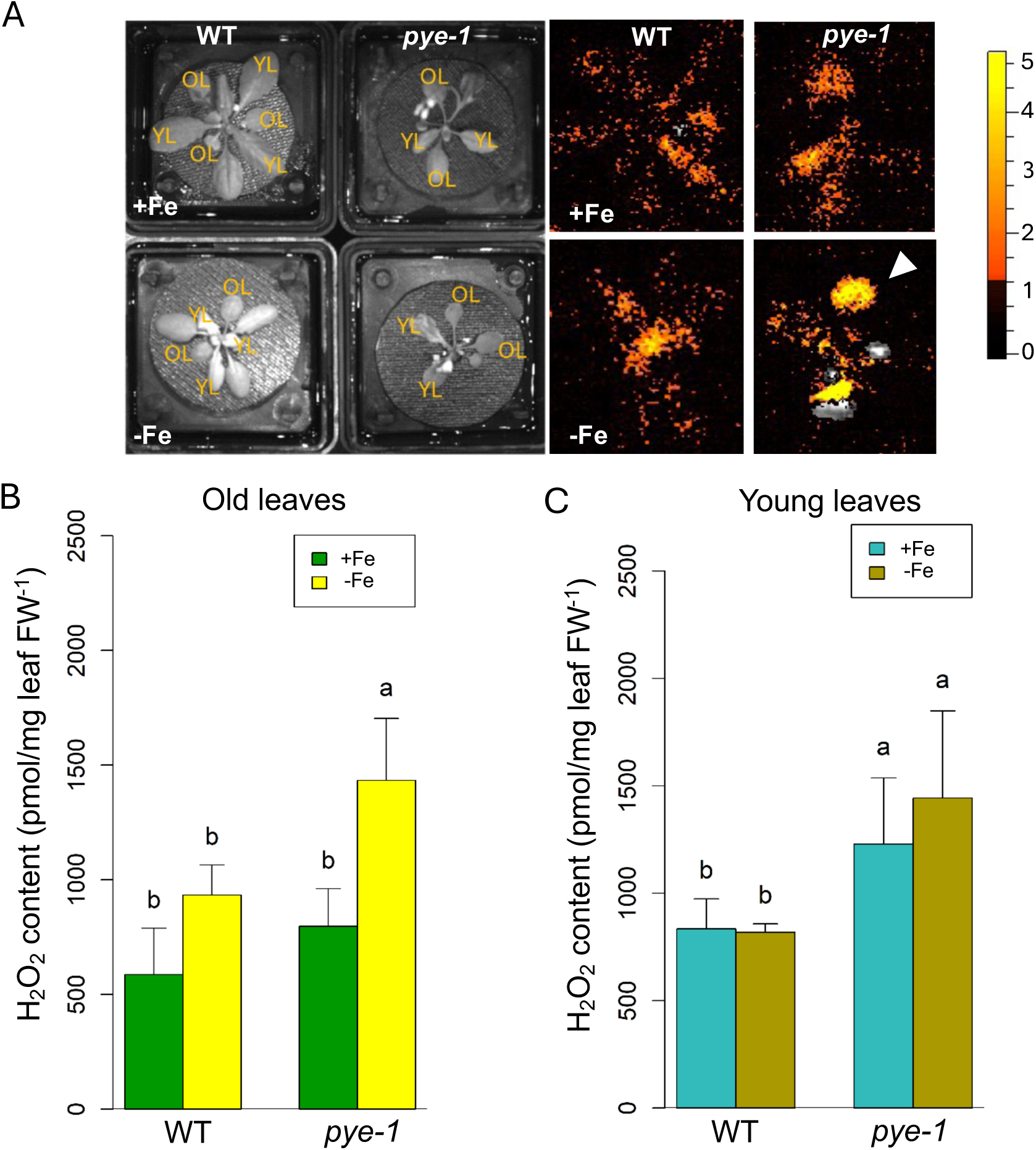
Oxidative stress is elevated in *pye-1* leaves under Fe deficiency. (A) Representative *in vivo* imaging of total ROS produced in wild type (WT) and *pye-1* plants exposed to –Fe or +Fe for 3 days using fluorescent dye dichlorofluorescin diacetate (H_2_DCFDA). 3 plants per genotype and condition were analysed. OL, old leaves; YL, young leaves. (B-C) Hydrogen peroxide (H_2_O_2_) content per fresh weight (FW) in (B) OL and (C) YL of +Fe and -Fe-treated WT and *pye-1*. Bars show mean ± standard deviation (SD). n = 4-5. Different letters indicate statistically significant differences according to one-way Analysis of Variance (ANOVA) and Tukey’s post hoc test (P < 0.05).

Overall, ROS-related transcriptional responses differed between young and old *pye-1* leaves, with most changes occurring within 1 day of -Fe, and ROS levels were elevated in both old and young *pye-1* leaves. Elevated ROS may also reflect the presence of free metal ions, which can catalyze hydroxyl radical formation through Fenton chemistry (Fenton, 1894; Winterbourn, 1995).

### *ORE1* expression in *pye-1* old leaves is enhanced by Fe deficiency

*ORE1* expression depends on leaf age, with the oldest leaves showing higher *ORE1* expression than younger leaves from 26 days of growth onward (Kim et al., 2009), corresponding to the bolting stage examined here. We therefore followed *ORE1* expression over 7 days of -Fe in our system (Fig. 5A). Interestingly, in *pye-1* old leaves, the induction of *ORE1* expression at -Fe versus +Fe was stronger than in the WT after 3 and 5 days, but not after 7 days (Fig. 5B). This is in line with an earlier onset of senescence in the mutant. Notably, the -Fe/+Fe ratio of *ORE1* expression also increased in *pye-1* young leaves, but at day 7 of -Fe (Fig. 5C), possibly as a consequence of prolonged -Fe stress. Overall, *ORE1* is responsive to -Fe in old and young leaves during the early reproductive bolting stage, and its expression was again enhanced in *pye-1* old leaves upon -Fe exposure.

**Figure 5.**
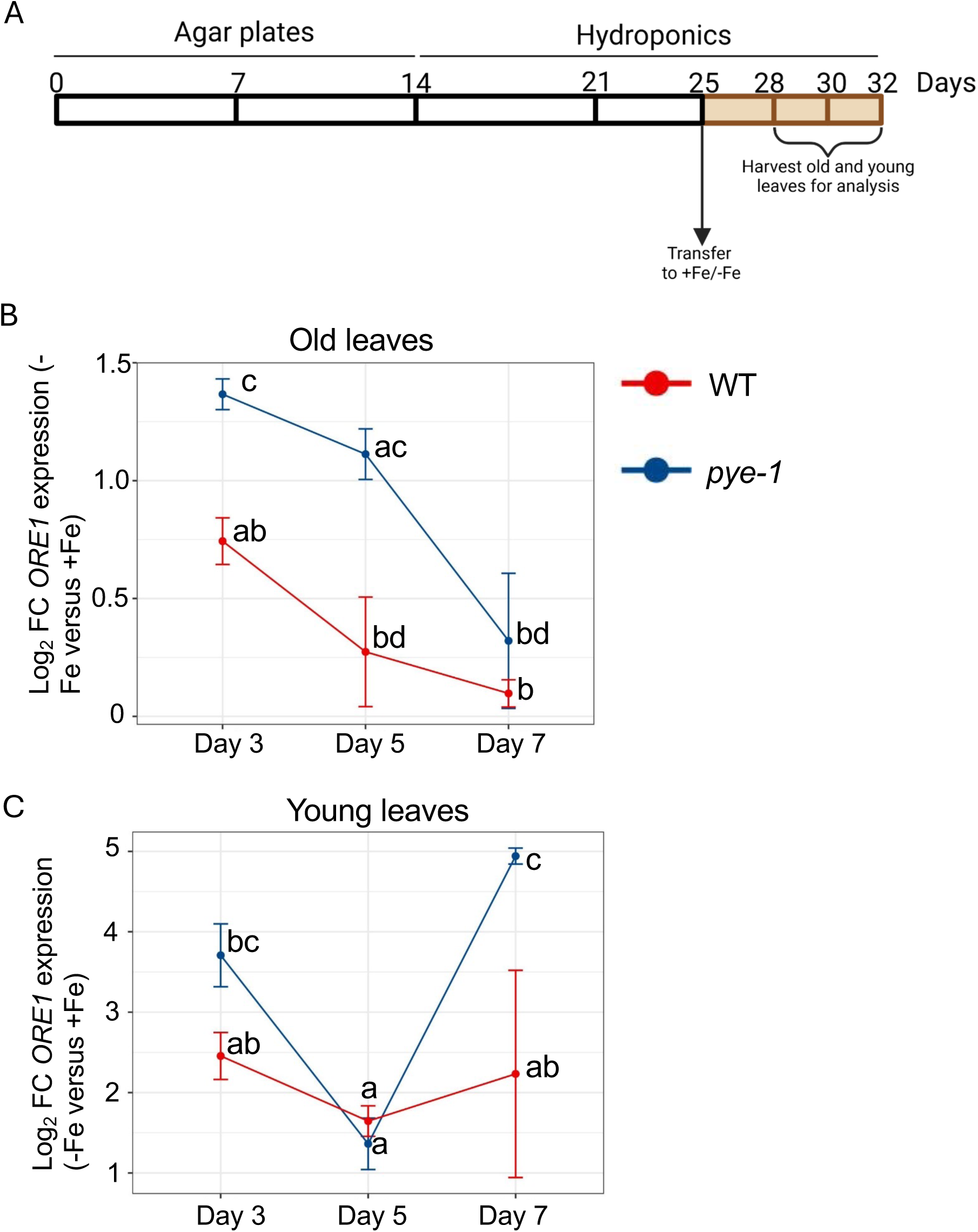
Loss of PYE enhances Fe deficiency-induced *ORE1* expression in a leaf age- and time-dependent manner. (A) Timeline of plant growth until analysis. (B, C) Log_2_ fold-change (FC) of normalized gene expression of *ORE1* in (B) old leaves and (C) young leaves of wild type (WT) and *pye-1* plants exposed to +Fe and -Fe for 3, 5 and 7 days. Data are mean ± SD. n = 4-5. Different letters indicate statistical significance differences according to one-way Analysis of Variance (ANOVA) and Tukey’s post hoc test P-value < 0.05.

### Old leaves stay green in *pye-1 ore1-1* double knockout mutant

We next tested whether the senescence response indeed contributes to the *pye-1* leaf phenotypes. To this end, we generated *pye-1 ore1-1* double knockout mutants and analyzed them together with *pye-1* and the previously reported *ore1-1* in the hydroponic system (Rankenberg et al., 2024) (Fig. 6A). At +Fe, WT, *pye-1*, *ore1-1*, and *pye-1 ore1-1* plants had similarly green rosette leaves, and the SPAD values of old and young leaves did not differ (Fig. 6A-C). SPAD values were lower at -Fe than at +Fe in old leaves of all lines, whereas they were similar between +Fe and -Fe in young leaves (Fig. 6C). Significant differences between lines occurred only in -Fe old leaves, where *ore1-1* and *pye-1 ore1-1* had significantly higher SPAD values than *pye-1*. Hence, the old-leaf chlorosis phenotype of *pye-1* at -Fe was suppressed by *ore1-1*, indicating a genetic interaction. Young leaves of *pye-1 ore1-1*, by contrast, displayed pale-green to yellow variegated patches in proximal leaf areas (Fig. 6A), similar to *pye-1* leaves under high light and -Fe stress (Akmakjian et al., 2021), indicating that ORE1 is not required for young-leaf variegation. We then tested the mutants in alkaline calcareous soil (ACS) (Supplementary Fig. S8), a marginal soil in which *pye-1* is more strongly affected than the WT after 4 weeks of cultivation (Knopf & Bauer, 2025). In ACS, old leaves of *pye-1* turned chlorotic, whereas those of *ore1-1* and *pye-1 ore1-1* remained green (Supplementary Fig. S8A). Young leaves of *pye-1* and *pye-1 ore1-1* plants showed variegated patches, as described above, as well as leaf curling (Supplementary Fig. S8A). All three mutant lines had significantly smaller rosettes in ACS than in control soil; and rosette sizes did not differ significantly among the mutants or from the WT, except that *pye-1 ore1-1* was smaller than the WT (Supplementary Fig. S8B). The Plant Senescence Reflectance Index (PSRI) was significantly elevated only in *pye-1* grown in ACS compared with all other lines and with control soil (Supplementary Fig. S8C). Thus, the PSRI of *pye-1 ore1-1* was restored compared with that of *pye-1*, again confirming the genetic interaction between *PYE* and *ORE1*.

**Figure 6.**
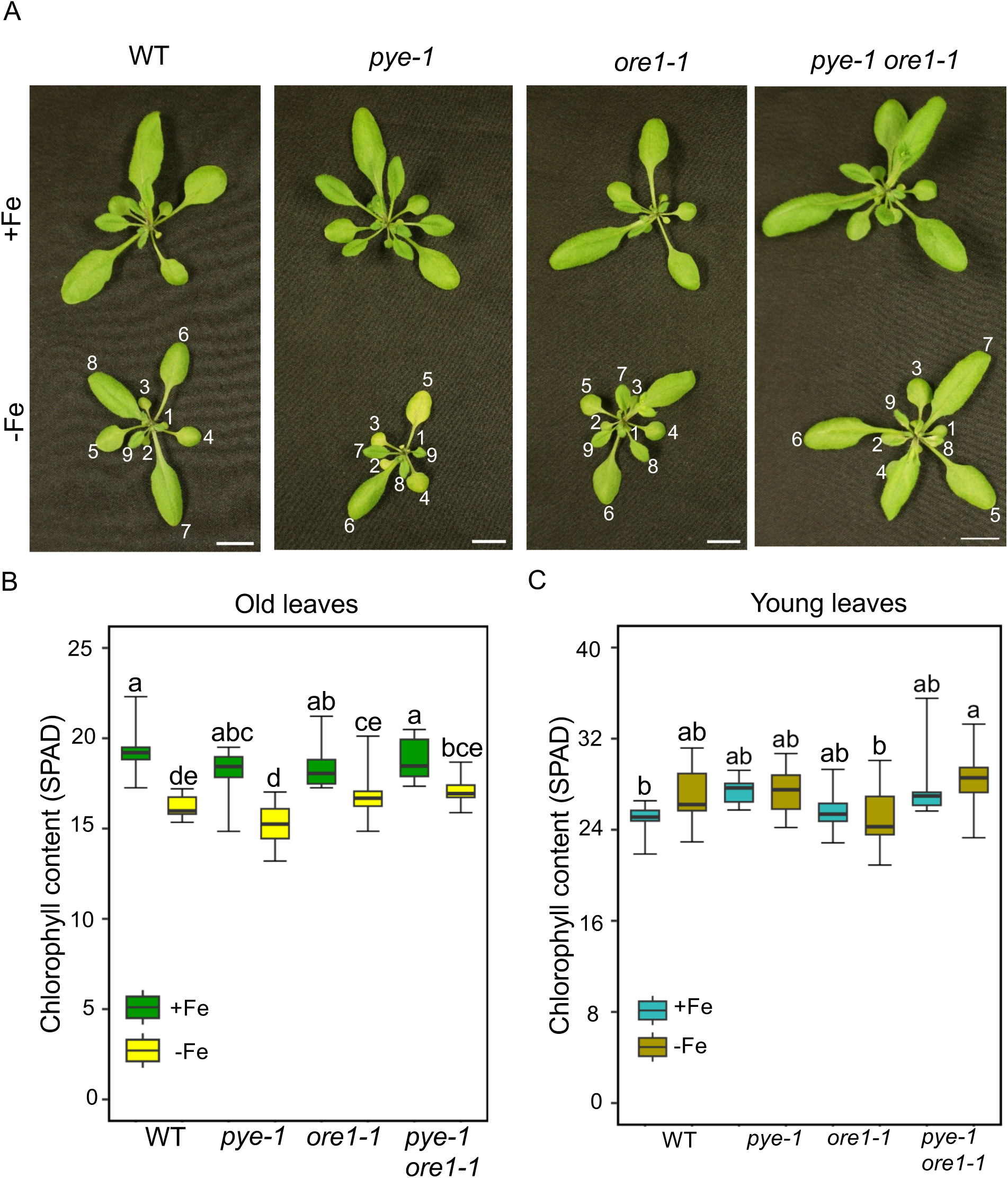
*pye-1* old leaf chlorosis is dependent on ORE1 under Fe deficiency. (A) Representative images of wild type (WT), *pye-1*, *ore1-1* and *pye-1 ore1-1* plants exposed to +Fe and –Fe for 3 days. Leaf numbering (1-9, old to young) is shown in the -Fe plants. Scale bar = 1cm. (B, C) SPAD values indicating relative chlorophyll content in (B) old leaves and (C) young leaves. Data are represented in boxplots; horizontal lines inside the boxes are medians, lower and upper boundaries are the 25th and 75th percentiles, whiskers denote the data range. n = 10-12. Different letters on top of each bar indicate significant differences according to one-way Analysis of Variance (ANOVA) and Tukey’s post hoc test (P < 0.05).

In summary, the old-leaf senescence phenotype of *pye-1* under -Fe was attenuated by knockout of the senescence regulator gene *ORE1*, indicating that ORE1 is required for the chlorosis of *pye-1* old leaves. In contrast, the leaf variegation and curling phenotype that is prominent in young *pye-1* leaves does not depend on ORE1.

### Gene-edited banana *Mairo3* plants have chlorotic and senescent leaves with elevated Fe and Zn levels

Studying banana is important for advancing our understanding of Fe physiology in non-cereal monocots, which remain largely understudied. Having gene-editing technology and experimental outdoor cultivation facilities for banana at hand, we focused on the banana *IRO3* ortholog and generated gene-edited *Mairo3* knockout lines. We targeted the second exon of *MaIRO3* for CRISPR/Cas9 editing, which contains the DNA-binding region (Gao & Dubos, 2024)(Supplementary Fig. S1). Phenotypic, molecular and biochemical analyses were conducted on plants regenerated from single gene-edited cells and subsequently transferred to a containment net house with alkaline soil (Fig. 7A). Old and young leaves of a single plant per edited event were used (see outline in Fig. S1D).

**Figure 7.**
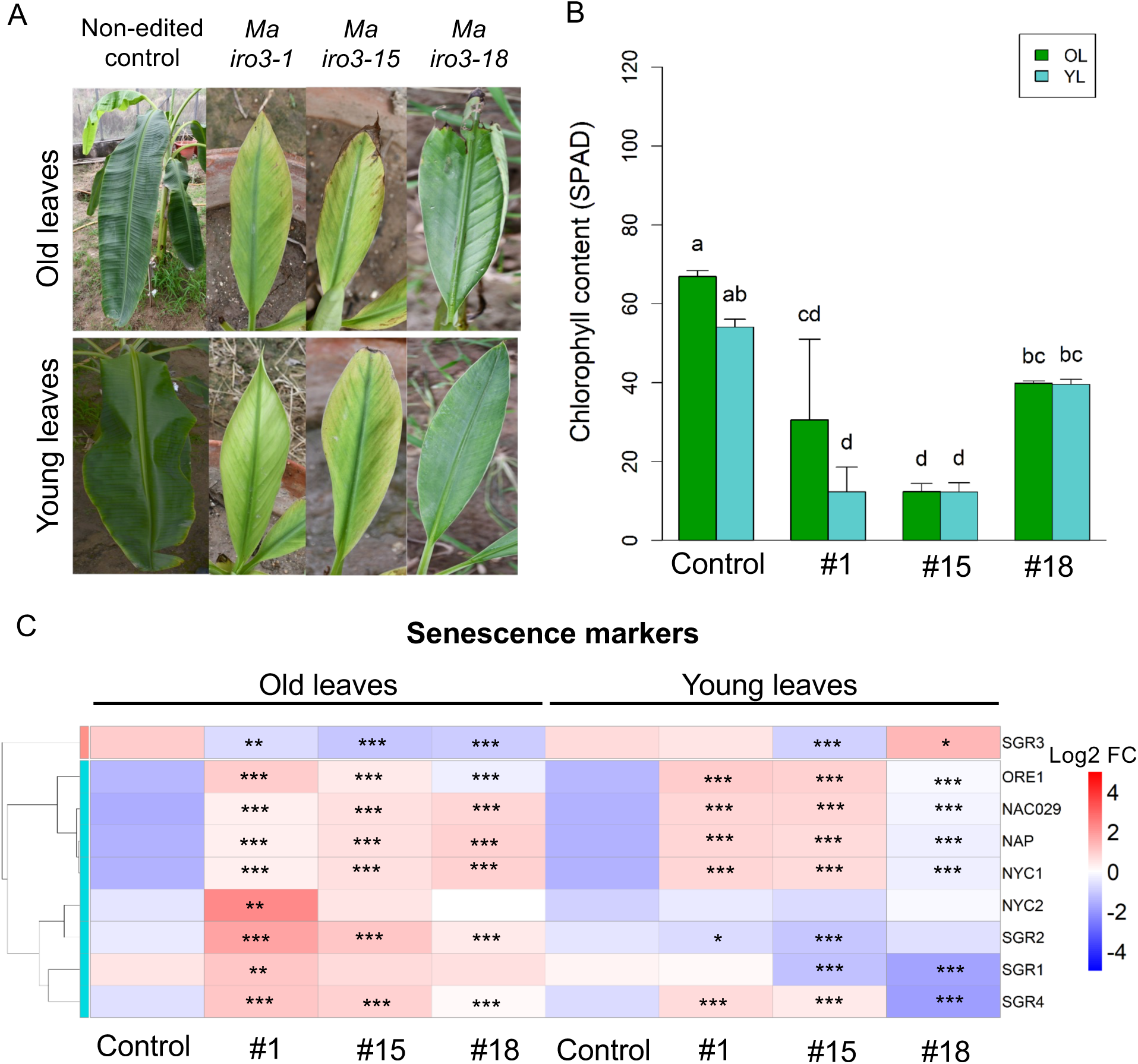
Gene-edited *Musa* spp. *iro3* plants are chlorotic and have enhanced expression of senescence marker genes in outdoor alkaline soil. (A) Representative images showing leaf phenotypes of non-edited control and edited *Mairo3* plants 1, 15 and 18. Because the gene-edited banana plants did not produce clonal offshoots (suckers), molecular and physiological analyses were performed on three independent gene-edited plants, each representing a separate editing event. For each plant, one old and one young leaf were sampled and analyzed in three technical replicates. (B) SPAD values indicating relative chlorophyll content in old leaves (OL) and young leaves (YL). Data are mean ± SD. n = 3 technical replicates from the leaves of the plant individuals. Different letters on top of each bar indicate significant differences according to one-way Analysis of Variance (ANOVA) and Tukey’s post hoc test (P < 0.05). (C) Senescence marker gene expression in old leaves and young leaves of control non-edited and *Mairo3* edited plant individuals 1, 15 and 18. Gene expression is represented as Z-scores across all samples for log_2_ fold change (FC) values of *ACTIN*-normalized expression values. Scale shows variation from lowest to highest Z-score ratios across all samples, with blue showing downregulation and red upregulation. Clustering by Ward.D2. n = 3 technical replicates from the leaves of the plant individuals. Asterisks in the heatmap denote statistically significant differences between edited plants and non-edited control plants; (***) p< 0.001, (**) p<0.01, (*) p<0.05, no asterisks - non-significant, according to one-way ANOVA followed by Dunnett’s multiple comparison test.

We selected three different gene-edited plants. Plants 1 and 15 both carry a frameshift mutation resulting in a truncated protein, whereas plant 18 lacks a single codon, resulting in a protein with a single-amino-acid deletion (Supplementary Fig. S1D-E). We expected the single-amino-acid deletion to cause a milder phenotype than the truncations. A non-edited control plant was generated in parallel with the edited mutants. Old and young banana leaves were analyzed separately. Leaves of the *Mairo3*-edited plants showed chlorosis compared with the control (Fig. 7A). SPAD values were significantly lower in old leaves of all three edited plants than in the non-edited control, and also in young leaves of plants 1 and 15 (Fig. 7B). Interestingly, both old and young leaves of the three *Mairo3*-edited plants had higher Fe and Zn levels than non-edited control, whereas Mn contents were higher than in the control only in young leaves of plants 1 and 15 (not line 18) and in old leaves of plant 1 (not plants 15 and 18) (Supplementary Fig. S9). Hence, IRO3 affects Fe, Zn, and Mn accumulation, and its knockout was associated with increased micronutrient levels in banana leaves.

*MaIRO3* expression in old and young leaves was reduced in all edited plants compared with non-edited control, consistent with an effect of gene editing on *MaIRO3* transcript levels (Supplementary Fig. S10-S12). Expression of Fe homeostasis genes varied in old and young leaves among the *Mairo3* mutants (Supplementary Fig. S10-12). For example, the Fe sufficiency and storage marker genes *MaFER1*, *MaFER2*, *MaFER4* and *MaFER5* were upregulated in edited plant 1, which was remarkable, similar to rice *iro3* knockout mutants under Fe deficient conditions (Wang et al., 2020). However, our main question was whether the leaf chlorosis of *Mairo3* was caused by senescence. Indeed, the expression patterns of senescence markers (*MaORE1*, *MaNAP*, and *MaNAC29*) and chlorophyll degradation markers (*MaNYC1/2* and *MaSGR1/2/3/4*) were striking. In old leaves of all three *Mairo3*-edited banana plants, eight of the nine tested genes were upregulated compared with the control (Fig. 7C; Supplementary Fig. S11.). Five out of these eight genes, including *MaORE1*, were significantly enhanced in gene expression in all three *Mairo3* plants compared with the control, and for two genes this was the case for two mutants. Only *MaSGR3* was expressed at lower levels in all gene-edited plants than in the control. In young leaves, by contrast, only the senescence marker genes were upregulated compared with the control, whereas the chlorophyll degradation genes were either downregulated or partly up- and partly downregulated, depending on the plant (Fig. 7C). We therefore conclude that the chlorosis of old leaves was associated with the activation of senescence programs in all three *Mairo3* gene-edited plants. The young leaves of the gene-edited plants also showed signs of senescence but were in a different physiological state, presumably because of their developmental age.

In summary, *MaIRO3* editing in banana resulted in an old-leaf senescence phenotype resembling that of *pye-1*. Edited plants 1 and 15 had a stronger *IRO3* defect, resulting in chlorotic old leaves that accumulated Fe and Zn in alkaline soil. Plant 18 had a weaker defect, consistent with its milder Fe accumulation phenotype.

## Discussion

PYE/IRO3 affects metal and Fe physiology differently in old and young leaves and suppresses the ORE1-mediated leaf senescence program in old leaves under Fe deficiency. These findings advance the field in two important ways. First, they suggest a mechanistic explanation for the age-specific chlorosis observed in *pye-1* plants under Fe deficiency and alkaline soil conditions, and, for old leaves, they lay the foundation for future investigations into the relationship between Fe signaling via PYE and the ORE1-mediated senescence pathway. Second, the banana findings provide an important entry point for understanding the regulation of Fe homeostasis in a major non-cereal monocot fruit crop and may guide new strategies for crop improvement and Fe biofortification in banana.

### PYE limits Mn and Zn accumulation in old leaves, but metal retention is not the primary cause for *pye-1* chlorosis

PYE has an effect on metal contents in the plants at the bolting stage, and one can ask how the changes in metal homeostasis could have been brought about in *pye-1* and whether they might have caused leaf chlorosis. In old *pye-1* leaves, Fe and Cu contents did not differ significantly from those of the WT, and Fe localization was largely unchanged, whereas Mn and Zn levels were approximately two-fold higher. Genetic changes affecting Fe homeostasis can alter the balance of Fe and other transition metals (Zn, Mn, and Cu) under Fe deficiency (Bernal et al., 2012; Cai et al., 2021; Chia et al., 2023; Fukao et al., 2011; Le¡ková et al., 2017). The *pye-1* leaf phenotypes did not merely phenocopy those described for *opt3*, *ZIF1* overexpression, *mtp11* or *ysl1 ysl3* leaf chlorosis phenotypes, yet, the reported phenotypes are in agreement with our findings on metal contents and DEG regulation (Delhaize et al., 2007; Haydon et al., 2012; Mendoza-Cózatl et al., 2014; Peiter et al., 2007; Waters et al., 2006). Since Mn and Zn uptake during the -Fe treatment was not the cause for the development of leaf chlorosis, the higher Mn and Zn levels in *pye-1* old leaves probably did not arise from direct root uptake from growth media. Instead, WT old leaves lowered their Mn and Zn contents at -Fe compared with +Fe, while *pye-1* old leaves did not, and *pye-1* roots even contained less Mn than WT roots at -Fe. This pattern argues against enhanced root uptake and rather suggests that *pye-1* old leaves retain Mn and Zn that would otherwise be remobilized in a wild type. The transcriptome data offer a plausible mechanism. The PYE target *ZIF1* was derepressed in *pye-1* leaves at day 1 (Long et al., 2010). ZIF1 sequesters nicotianamine into the vacuole, thereby promoting vacuolar Zn retention and presumably limiting the nicotianamine pool available for metal transport (Haydon et al., 2012). By day 3, *NAS1* and *NAS4* were downregulated in *pye-1* old leaves, which may further reduce nicotianamine levels. Nicotianamine is the principal chelator of Fe, Zn, and Mn in the phloem (Klatte et al., 2009; Schuler et al., 2012), and in consequence, there might be reduced phloem-mediated export of metals from *pye-1* old leaves. YSL-mediated remobilization of metal-nicotianamine complexes from senescing leaves also depends on this chelator (Waters et al., 2006; Waters & Grusak, 2008). *YSL1* was up at day 3 in *pye-1* old leaves. This finding cannot be explained, but perhaps there is feedback due to a chelator deficiency or a misregulation of the sensing of metal ions and root-to-shoot transport. In addition, *OPT3*, whose product mediates phloem loading of metals in source leaves (Mendoza-Cózatl et al., 2014; Zhai et al., 2014), and *HMA2*, which encodes a plasma membrane Zn efflux pump (Escudero et al., 2022), were downregulated in *pye-1* old leaves. These changes indicate less metal mobilization and increased metal amounts in old leaves. The Mn transporter gene *MTP11*, whose loss causes cellular Mn accumulation (Delhaize et al., 2007; Peiter et al., 2007), was also downregulated. Concomitant upregulation of *NRAMP3*, whose encoded transport protein releases Mn and Fe from the vacuole (Lanquar et al., 2010), may raise cytosolic free Mn, consistent with the Mn deposition in distal trichomes, a known route of metal detoxification when phloem transport is not effective. Nevertheless, low nicotianamine-dependent mobility, reduced phloem loading, and reduced cellular Mn export would impair Mn and Zn remobilization from *pye-1* old leaves. The emerging senescence program may further contribute to the Mn accumulation. Senescing leaves export carbon and lose dry mass and raise Mn concentrations on a dry weight basis (Himelblau & Amasino, 2001; Pottier et al., 2019). The two-fold Mn and Zn increases in -Fe *pye-1* old leaves can be considered modest, and changes of this magnitude have not been reported to reduce chlorophyll content (Le¡ková et al., 2017). Old-leaf chlorosis also persisted when Mn and Zn were omitted along with Fe, indicating that Mn and Zn uptake during the -Fe treatment was not required for the phenotype. Because this treatment would not deplete Mn and Zn already retained in old leaves, a contribution of the retained metals cannot be fully excluded. Nevertheless, we consider it unlikely to be the primary cause for old leaf chlorosis. Unlike in young leaves, Cu levels did not differ between *pye-1* and WT old leaves and are therefore also unlikely to contribute directly to old-leaf chlorosis. In roots, Cu increased in WT and *pye-1* under -Fe. The increased Cu uptake into *pye-1* roots under -Fe is expected and can reflect the coupling of Cu and Fe uptake (Cai et al., 2026; Chia et al., 2023, 2026). Because the -Fe medium lacked FeNaEDTA, a higher free Cu^2+^ activity in the -Fe medium may also have contributed to the root Cu increase. Since the Cu increase occurs equally in WT and *pye-1*, it does not inform PYE function. Taken together, PYE appears to be required to prevent Mn and Zn retention in old leaves under Fe deficiency, but the resulting metal retention feature of the *pye-1* phenotype does not appear to be the likely cause of its old-leaf chlorosis.

### PYE prevents premature senescence and maintains green *Arabidopsis* old leaves under Fe deficiency

Leaf pigmentation is a sensitive indicator of physiological state and environmental stress. The *pye-1* mutant displays two distinct leaf-color phenotypes, namely premature chlorosis of old leaves and, under certain conditions, pale-green to yellow variegation and leaf curling of young leaves. Both phenotypes deviate from canonical responses to Fe deficiency, which typically manifest as chlorosis of expanding young leaves due to impaired Fe-dependent chlorophyll biosynthesis (Briat et al., 2010; Jeong & Guerinot, 2009).

DEGs and genetic dissection provided clues to the origin of the old-leaf chlorosis phenotype of *pye-1*. Transcriptomic, physiological and genetic analyses indicated that *pye-1* old leaves undergo premature senescence. After 3 days of -Fe treatment, multiple senescence marker genes were markedly upregulated in *pye-1* old leaves, and subsequently (by day 7) *ORE1* induction extended to younger tissues. Oxidative stress markers, commonly associated with senescence, were also elevated at 3 days of -Fe. H_2_O_2_-mediated signaling converges on senescence regulators, including ORE1, WRKY53, and SAG12, providing a mechanistic link between oxidative stress and senescence activation (Balazadeh, Wu, et al., 2010; Lin et al., 2019; Woo et al., 2019). H_2_O_2_ accumulation under prolonged -Fe can modulate the expression of Fe homeostasis genes in seedlings (von der Mark et al., 2021). Although Fe and H_2_O_2_ signaling intersect (Le et al., 2016), the underlying mechanisms may differ between seedlings and *pye-1* leaves at bolting. Importantly, the senescence phenotype in *pye-1* requi red the master senescence regulator ORE1, a NAC transcription factor. Accordingly, the *pye-1 ore1-1* double mutant did not develop chlorotic old leaves under -Fe or in ACS. Collectively, our results suggest that the suppression of senescence in old leaves is an important adaptation to -Fe stress, and we propose that it represents a stay-green trait controlled by PYE under -Fe. Interestingly, several recent reports support a link between senescence and Fe deficiency. Loss-of-function mutation of *FRO6* elicits leaf senescence (H. Park et al., 2026), and the histone variant HTB4 plays a role in senescence and promotes the expression of -Fe-regulated bHLH transcription factor genes (Yang et al., 2023). In our data, *FRO6* was downregulated in old leaves of both WT and *pye-1* under -Fe. Although *FRO6* downregulation may contribute to *pye-1* senescence, its downregulation in the WT indicates that it is not sufficient to trigger senescence in the presence of PYE. Instead, *FRO6* mutation may inhibit rosette growth under -Fe as part of a transcriptional stress avoidance network in the leaf mesophyll (Swift et al., 2026). *HTB4* was not differentially regulated by Fe or PYE, arguing against a direct HTB4-PYE link at the transcriptional level. Such alternative pathways may also link leaf senescence to - Fe.

The young-leaf variegation of *pye-1* is mechanistically distinct from senescence and consistent with a loss of PYE-mediated photoprotection (Akmakjian et al., 2021). Variegated spots and curling in young leaves persisted in the *pye-1 ore1-1* double mutant, demonstrating that they are independent of senescence. Transcriptomic changes in young *pye-1* leaves included the upregulation of genes implicated in PSII assembly and repair, light harvesting, and high-light protection (*ELIP1, PSBP-2, FTRA2, PSB27, PSA-F* and *FED A*). Notably, *PSB27*, encoding a thylakoid-lumen PSII assembly/repair factor, has been linked to an environment-responsive QTL for photosynthetic efficiency and growth (Prinzenberg et al., 2020), and its induction in *pye-1* young leaves is consistent with enhanced PSII repair following photodamage (Su et al., 2023).

Taken together, our findings identify premature senescence as the driver of old-leaf chlorosis in *pye-1* and reveal a separable photoprotective defect in young leaves. Two key questions arise: Senescence remobilizes Fe, however, why would Fe-deficient plants suppress it and by what molecular mechanism does PYE modulate the onset of senescence? Mature fully expanded leaves are the principal sites for carbon assimilation (Durand et al., 2018; Hantzis et al., 2018; Kölling et al., 2013), and senescence prioritizes nitrogen remobilization (Diaz-Mendoza et al., 2016; Thomas, 2013). Perhaps an initial Fe shortage at bolting is better compensated by maintaining source leaf photosynthesis rather than by immediate Fe mobilization. Mechanistically, the temporal gap between the early transcriptional responses of old *pye-1* leaves within 1 day of -Fe and the activation of the senescence program after 3 days suggests that ORE1 and other senescence regulators may be secondary downstream effectors rather than direct PYE targets. PYE may act to prevent senescence triggers via interfering with known senescence-controlling mechanisms such as sugar signaling networks (SnRK/TOR), retrograde signaling, and hormonal changes (cytokinin, ABA, and ethylene) that intersect with Fe homeostasis (Balparda et al., 2020, 2021; Estavillo et al., 2011; Kanwar et al., 2021; Lingam et al., 2011; Rankenberg et al., 2021), or via the recently described stress-triggered regulation of leaf plasticity (Swift et al., 2026). Agronomic studies have shown that stay-green traits in crops can enhance biomass and yield but may reduce nutritional quality when remobilization is impaired (Thomas, 2013; Zheng et al., 2024). Thus, whether a -Fe-regulated stay-green phenotype provides a net benefit likely depends on sink strength and efficient nutrient remobilization (Lekhana et al., 2025; Sýkorová et al., 2008; Zang et al., 2022). Interestingly, the NAC factor NAM-B1 accelerates senescence and increases grain Fe and Zn in wheat (Uauy et al., 2006). Dissecting these interactions through time-resolved transcriptomics, metabolite profiling, and targeted genetic perturbations should clarify how Fe signaling via PYE integrates Fe status with senescence control and whether this module could be exploited for nutrient biofortification or stress resilience.

### *MaIRO3*-edited banana lines: evidence for a conserved role of PYE/IRO3 in senescence suppression, with monocot-specific opportunities for biofortification

Gene-edited *Mairo3* banana plants developed pronounced chlorosis in both old and young leaves on the alkaline soil. The chlorotic old leaves had elevated metal contents and upregulated expression of most of the tested leaf-senescence marker genes. This leaf phenotype parallels aspects of the *Arabidopsis pye-1* mutant, notably the association of chlorosis with the senescence program. *Mairo3* lines accumulated significantly more Fe in leaves than the non-edited control, a pattern also reported for *iro3* knockout rice (Carey-Fung et al., 2022). Fe accumulation was pronounced in *Mairo3* plants, yet, in *A. thaliana*, the tendency was also seen in *pye-1*. The combination of elevated Fe and chlorosis in monocot *iro3* knockouts appears to be a recurring outcome and suggests that *IRO3* disruption can increase foliar Fe pools. Two factors likely account for any differences between banana and *Arabidopsis*. First, life history and architecture differ fundamentally. Banana is a perennial, clonal, parthenocarpic monocot with continuous leaf production, whereas *Arabidopsis* forms a rosette. Second, and perhaps more importantly, the exposure regimes differed. Banana plants were grown for prolonged periods on alkaline soil, whereas *Arabidopsis* plants were subjected to a short (3-day) -Fe treatment. In *Arabidopsis*, extended alkaline or -Fe exposure also led to additional phenotypic divergence over time (e.g., *ORE1* induction in younger leaves at 7 d of -Fe and variegation of young leaves after several weeks of cultivation in ACS). Thus, both species biology and stress duration influence the manifestation of *pye-1*/*iro3*-dependent phenotypes. In addition, because foliar Fe, Zn and Mn concentrations in some edited banana plants reached several-fold the control levels, metal excess may itself have contributed to chlorosis and senescence in banana, unlike in Arabidopsis *pye-1*, where Fe levels were not that much altered.

The *Mairo3* knockout plants showed variable phenotypic strengths across independent events, which presumably reflects allele-specific effects. Plants 1 and 15 carry frameshift mutations, which explains their strong phenotype, whereas plant 18 lacks only a single codon in the coding sequence and consequently displays weaker phenotypes. *MaIRO3* is an attractive target for monocot biofortification for several practical and genetic reasons. BLAST searches and previous reports indicate a single-copy *IRO3* ortholog in banana, rice, wheat and Brachypodium (Carey-Fung et al., 2022; F. Wang et al., 2020; W. Wang et al., 2020), which simplifies genetic manipulation compared with multi-copy gene families. Banana’s sterility and clonal propagation constrain classical breeding, making targeted genome editing a practical route to generating nutritional variation (Singh et al., 2025). Previous successful edits in banana for provitamin A content, shelf life, and targeted knock-ins demonstrate the feasibility of trait engineering in this fruit crop (Awasthi et al., 2022; Dou et al., 2025; Kaur et al., 2020; Singh et al., 2025). Importantly, combining *IRO3* disruption with inactivation of senescence regulators such as *ORE1* might overcome the trade-off caused by premature senescence and offer a rational strategy to decouple foliar Fe accumulation from premature senescence.

In summary, *Mairo3* gene knockouts provide mechanistic insight into mineral homeostasis in banana and identify a promising avenue for Fe biofortification in monocots. Future work should quantify Fe partitioning to fruit and edible organs across edited genotypes and test *MaORE1* effects on agronomic performance on marginal, alkaline soils.

## Conclusion and perspectives

PYE/IRO3 suppresses premature senescence under Fe-deficient conditions, producing a stay-green phenotype (Fig. 8). This work opens two avenues for future research and crop improvement. First, PYE/IRO3 can be tested within a “smart-plant” framework aimed at optimizing the trade-offs among soil-stress acclimation, plant health, and nutrient remobilization. Determining how PYE/IRO3 integrates signals from Fe status and from nutritional and signaling pathways will clarify its role in balancing survival and productivity on marginal soils. Second, PYE/IRO3 is a promising target for biofortification, and specifically, combined *PYE*/*IRO3* and *ORE1* interventions could decouple foliar Fe accumulation from premature senescence, improving Fe-use efficiency, micronutrient partitioning, and overall crop performance on alkaline or Fe-limited soils. Together, mechanistic dissection of PYE/IRO3 function and translational evaluation in crops will determine the feasibility of leveraging this module for stress resilience and nutrient biofortification.

**Figure 8.**
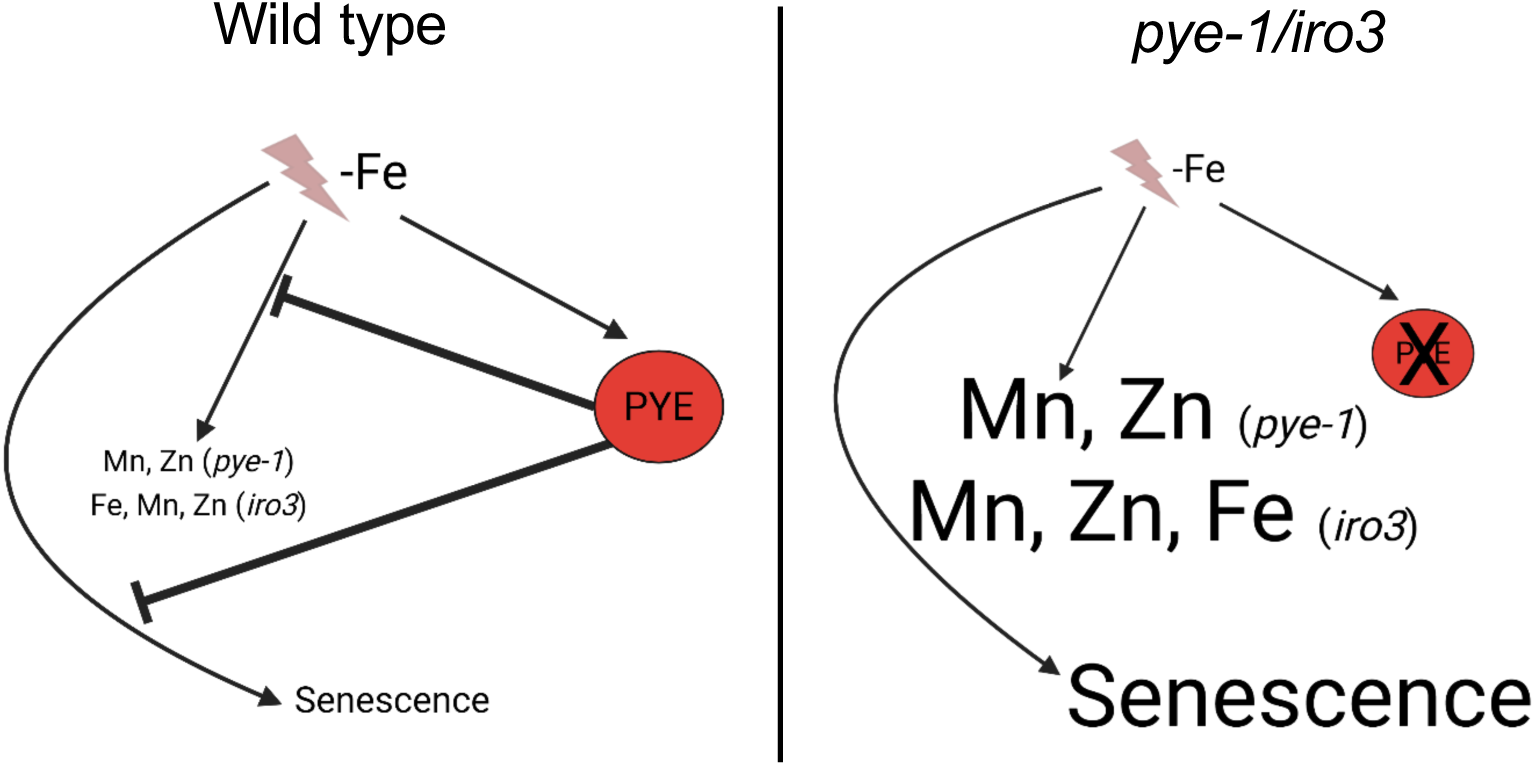
Summary of PYE/IRO3 physiological function in preventing metal accumulation and premature senescence of old leaves under Fe deficiency. When wild type is exposed to Fe deficiency (-Fe), PYE/IRO3 limits the accumulation of Zn and Mn in old leaves (and, in banana, also of Fe). The ORE1-dependent senescence program is suppressed, thereby maintaining a stay-green phenotype. In the absence of functional PYE/IRO3, Zn and Mn accumulate in old leaves at –Fe (and, in banana, also Fe; whereas in *A. thaliana*, there was a non-significant trend). A premature senescence program is activated. This results in visible chlorosis of old leaves in the *Arabidopsis pye-1* mutant and of both old and young leaves in banana *Mairo3* gene-edited plants. Font size indicates relative leaf mineral levels and the extent of senescence induction. Created in BioRender (https://BioRender.com).

## Acknowledgments

The authors thank Hans-Jörg Mai for guidance with the RNA-seq analysis pipeline. We acknowledge Sabine Ambrosius and Sabine Metzger, both from the Biocenter-MS Platform, CEPLAS, University of Cologne, for excellent support with the ICP-MS measurements. We thank Maria Pelaez Vico, University of Missouri, Columbia, for help with *in vivo* ROS imaging. The authors acknowledge Elke Wieneke, Florian Pollmeyer, and Joscha Schneiders, all from Heinrich Heine University Düsseldorf, for exceptional technical assistance. The authors thank George Coupland and Alice Pajoro for invaluable discussions during this work. The authors are thankful to Salma Balazadeh, University of Göttingen, for providing *ore1-1* seeds.

## Use of artificial intelligence Statement

During the preparation of this manuscript, the authors used Claude (Anthropic; Claude Opus, accessed via claude.ai, 2026) to improve the language and readability of the text, to suggest alternative wordings, and to check linguistic, logical and factual consistency. All suggestions for data handling and all literature identified with the tool, were critically reviewed by the authors, verified against the original sources and edited if needed. No AI tool was used to generate or analyze experimental data, and no AI tool was used to produce or alter any data or image showing primary data. The authors take full responsibility for the content of the publication.

## Author contributions

Conceptualization (M.N., S.K., S.T., A.S., M.G., DMC, P.B.), Methodology (M.N., L.S., S.K., S.V., M.K., M.G.), Investigation (M.N., L.S., S.K., S.V., M.K., M.G.), Formal Analysis (M.N., L.S., S.K., S.V., M.K., M.G.), Writing - Original Draft (M.N.), Review & Editing (all authors), Supervision (S.T., P.B., D.M.C., A.S., V.K.V., M.N., S.K.), Funding Acquisition (S.T., P.B., D.M.C., A.S.).

## Supplementary materials

### Supplemental Figures

**Supplementary Figure S1.** CRISPR/Cas9 genome editing of *the MaIRO3* gene and generation of gene-edited plants.
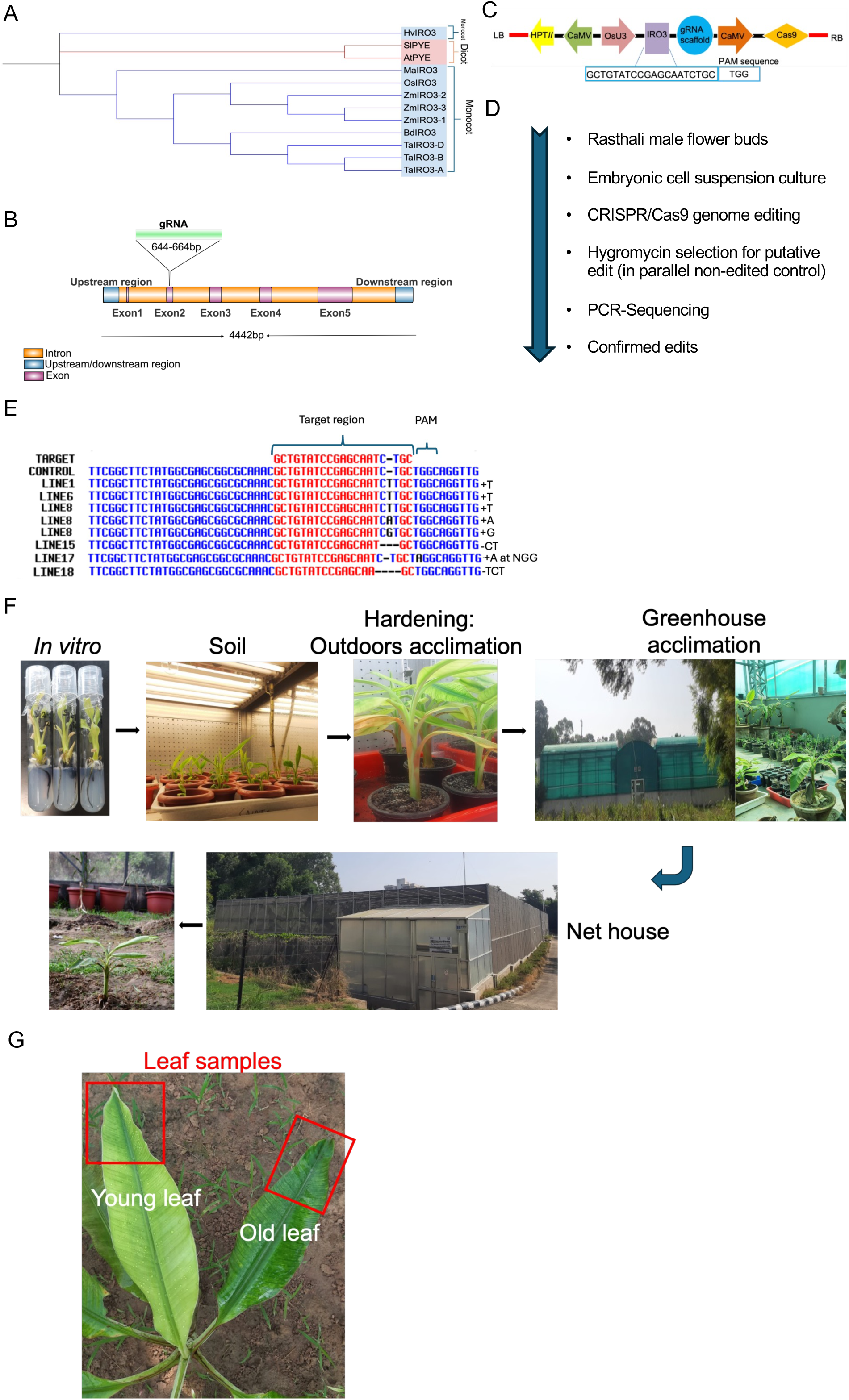
CRISPR/Cas9-mediated editing of *MaIRO3* and generation of gene-edited banana plants. (A) Phylogenetic analysis of IRO3 protein sequences from the monocots Musa acuminata (Ma), *Oryza sativa* (Os), *Brachypodium distachyon* (Bd), *Triticum aestivum* (Ta), *Zea mays* (Zm) and *Hordeum vulgare* (Hv) and the dicots *Arabidopsis thaliana* (At) and *Solanum lycopersicum* (Sl), confirming the identity of *MaIRO3*. (B) Exon/intron structure of *MaIRO3*. The guide RNA (gRNA) targets the second exon at positions 644–664 bp of the *MaIRO3* gene sequence. Image created with IBS 2.0 (Illustrator for Biological Sequences). (C) Schematic representation of the pRGEB31 construct used for *MaIRO3* gene editing in embryogenic cell suspensions of banana cultivar Rasthali (AAB). (D) Workflow for generating gene-edited plants with the construct in (C). (E) Sequence analysis of eight *Mairo3* mutant alleles. Control, non-edited reference sequence; black letters and dashes indicate insertions and deletions (indels). Plants 1 and 15 carry frameshift mutations, and plant 18 carries a deletion of one amino acid. (F) Growth and development of gene-edited banana plants from in vitro regenerated plants to nethouse stage. Banana cuttings are not yet available at these stages. (G) Sampling of the distal ends (highlighted in red) of an old leaf (OL) and a young leaf (YL) for RT-qPCR and ICP-MS analyses in non-edited control and edited plants 1, 15 and 18. Because the gene-edited plants did not produce clonal offshoots (suckers), we could not include biological replicates within each line. Instead, we analyzed three independent gene-edited plants, each representing a separate editing event. From each plant, we sampled two leaves, one old and one young, and measured each leaf sample in three technical replicates.

**Supplementary Figure S2.**
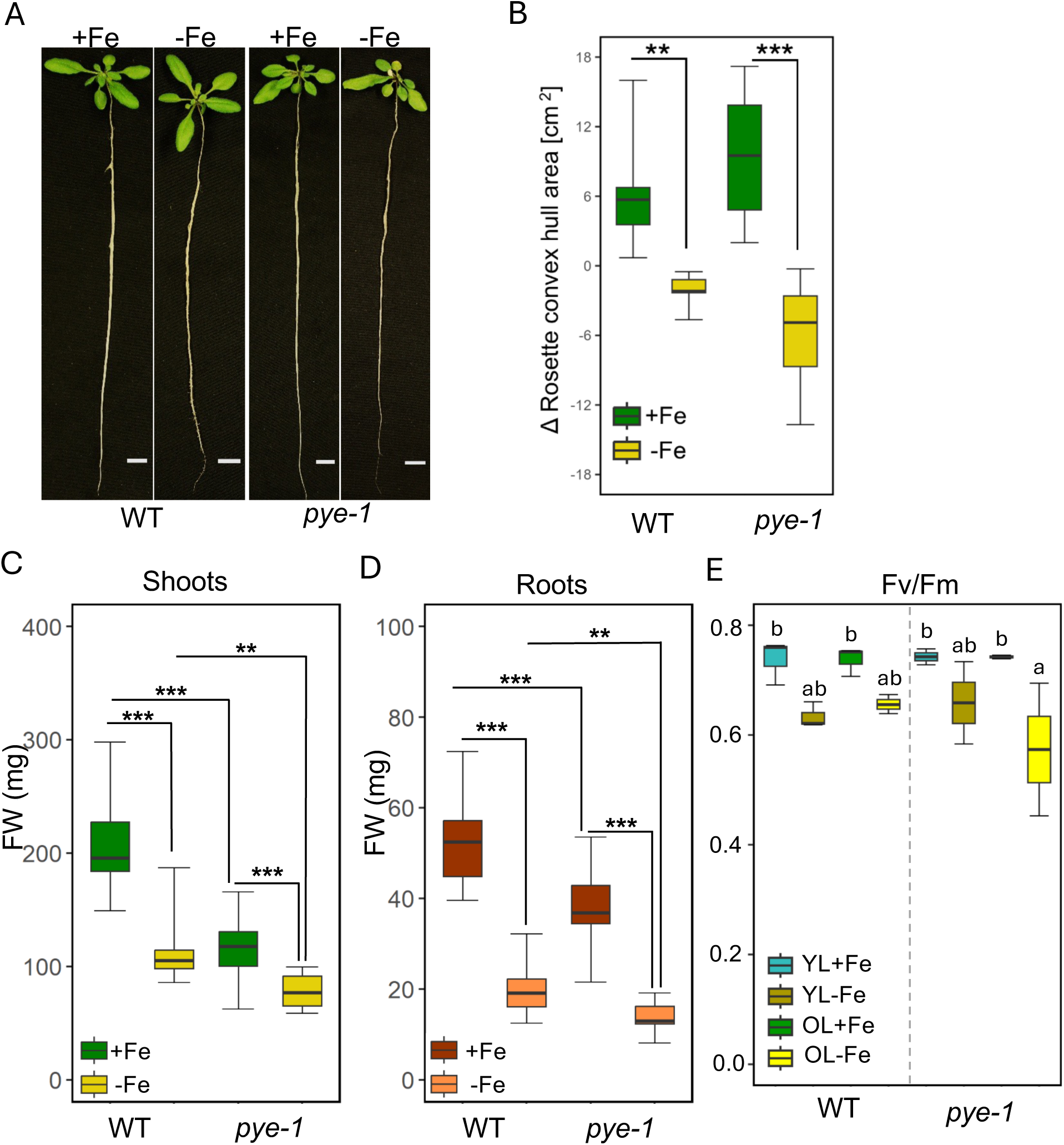
Rosette growth, biomass and photosystem II efficiency of wild type and *pye-1* under Fe deficiency. (A) Shoot and root phenotypes of 4-week-old wild type (WT) and *pye-1* plants after transfer to +Fe (control) or –Fe for 3 days. (B) Absolute change in rosette convex hull area after transfer to +Fe or –Fe. (C, D) Fresh weight (FW) of (C) shoots and (D) roots after 3 days at +Fe or –Fe. n = 12. (E) Maximum quantum yield of photosystem II (Fv/Fm) in old leaves (OL) and young leaves (YL). n = 4. Data are represented in boxplots; horizontal lines inside the boxes are medians, lower and upper boundaries are the 25th and 75th percentiles, whiskers denote the data range. In (B–D), asterisks indicate significant differences according to Student’s t-test (**P < 0.01, ***P < 0.001). In (E), different letters indicate significant differences according to one-way ANOVA and Duncan’s post hoc test (P < 0.05).

**Supplementary Figure S3.**
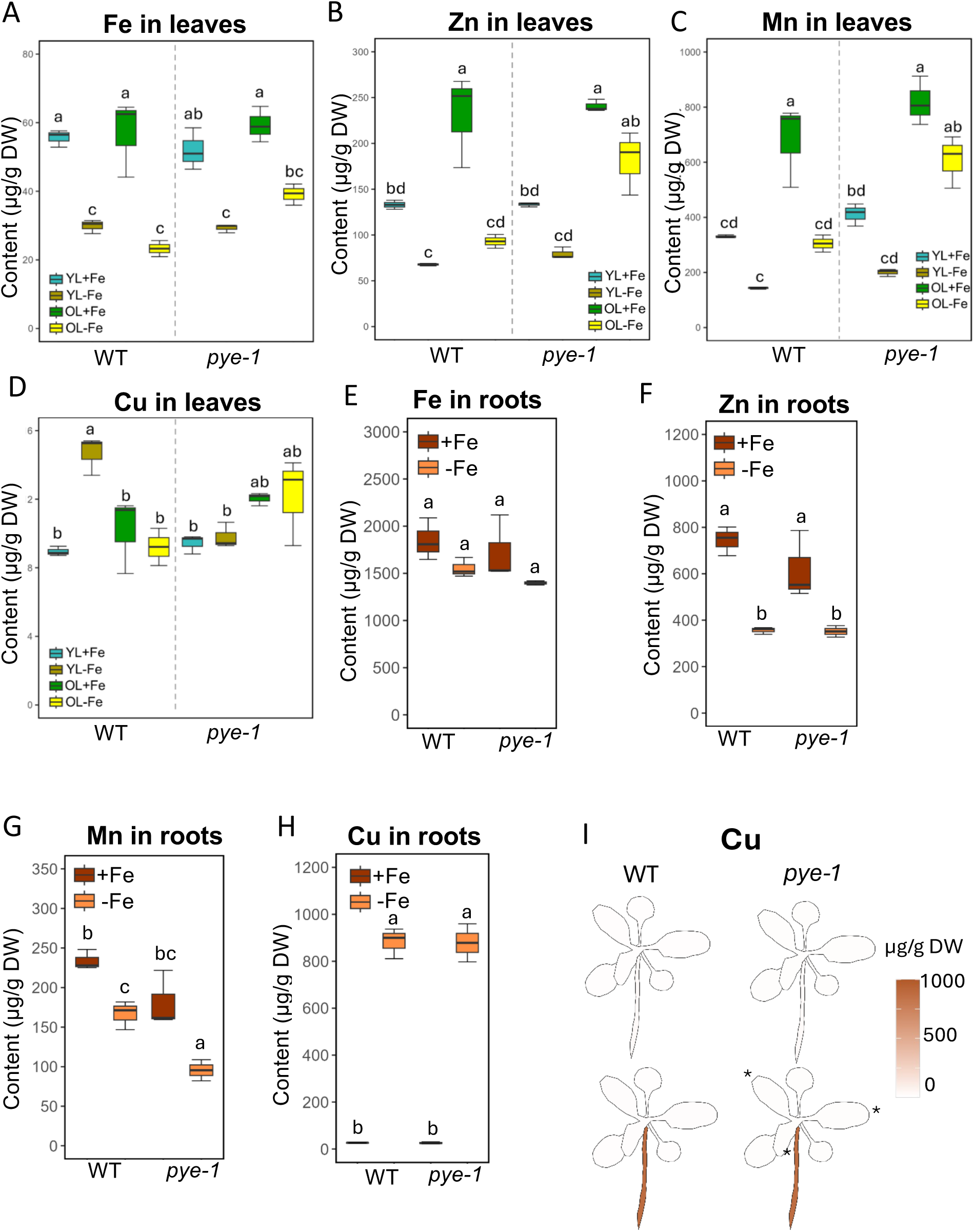
Metal contents in old leaves, young leaves and roots of wild type and *pye-1*. (A–D) (A) Fe, (B) Zn, (C) Mn and (D) Cu contents per dry weight (DW) in old leaves (OL) and young leaves (YL) of wild type (WT) and *pye-1* plants at +Fe (control) or –Fe. (E–H) (E) Fe, (F) Zn, (G) Mn and (H) Cu contents per DW in roots at +Fe or –Fe. (I) Color-coded plant maps showing Cu contents per DW in WT and *pye-1*. Asterisks mark leaves with significantly lower Cu contents in *pye-1* versus WT at –Fe. n = 4-5. Data are represented in boxplots; horizontal lines inside the boxes are medians, lower and upper boundaries are the 25th and 75th percentiles, whiskers denote the data range. Different letters indicate significant differences according to one-way Analysis of Variance (ANOVA) and Tukey’s post hoc test (P < 0.05).

**Supplementary Figure S4.**
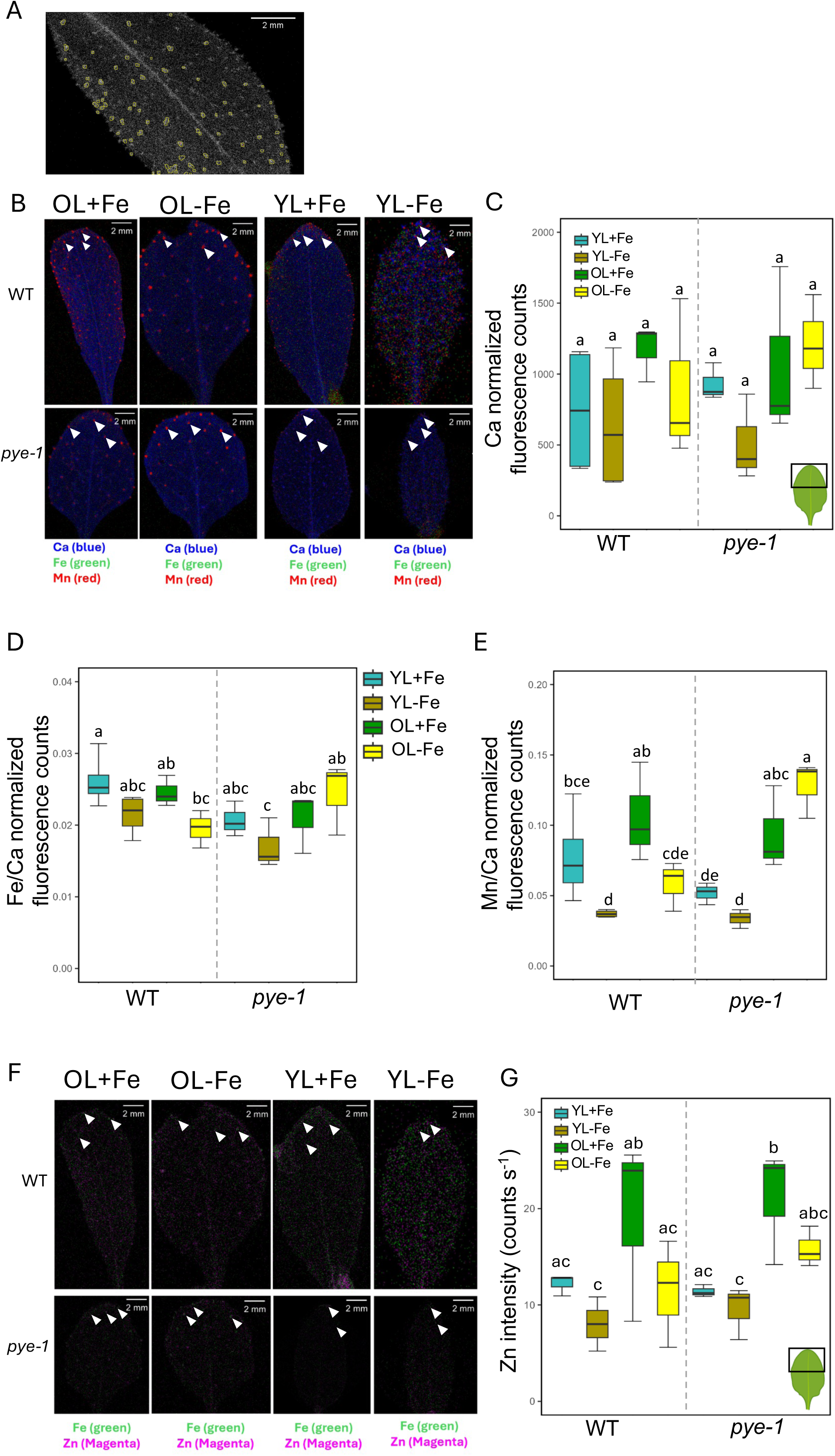
X-ray fluorescence (XRF) mapping and quantification of metals in old and young leaves of wild type and *pye-1*. (A) Identification of trichome positions based on the Ca XRF signal distribution and morphological filtering with the MorphoLibJ plugin of ImageJ/Fiji. Representative map of a *pye-1* young leaf (YL). (B) Representative images with co-localization of Ca (blue), Fe (green) and Mn (red) in old leaves (OL; leaf 3) and YL (leaf 8) of wild type (WT) and *pye-1* at +Fe and –Fe. (C–E) Quantification of (C) Ca, (D) Fe/Ca and (E) Mn/Ca fluorescence intensities in trichomes of the distal leaf area. Values were calculated from pixel intensities and normalized to background fluorescence. Headers as in (D). n = 4 plants. (F) Distribution of Fe (green) and Zn (magenta) in OL and YL; the same leaves as in (B) were imaged. (G) Quantification of Zn in trichomes of the distal leaf area. n = 2–3. Data are represented in boxplots; horizontal lines inside the boxes are medians, lower and upper boundaries are the 25th and 75th percentiles, whiskers denote the data range. Different letters indicate significant differences according to one-way Analysis of Variance (ANOVA) and Tukey’s post hoc test (P < 0.05).

**Supplementary Figure S5.**
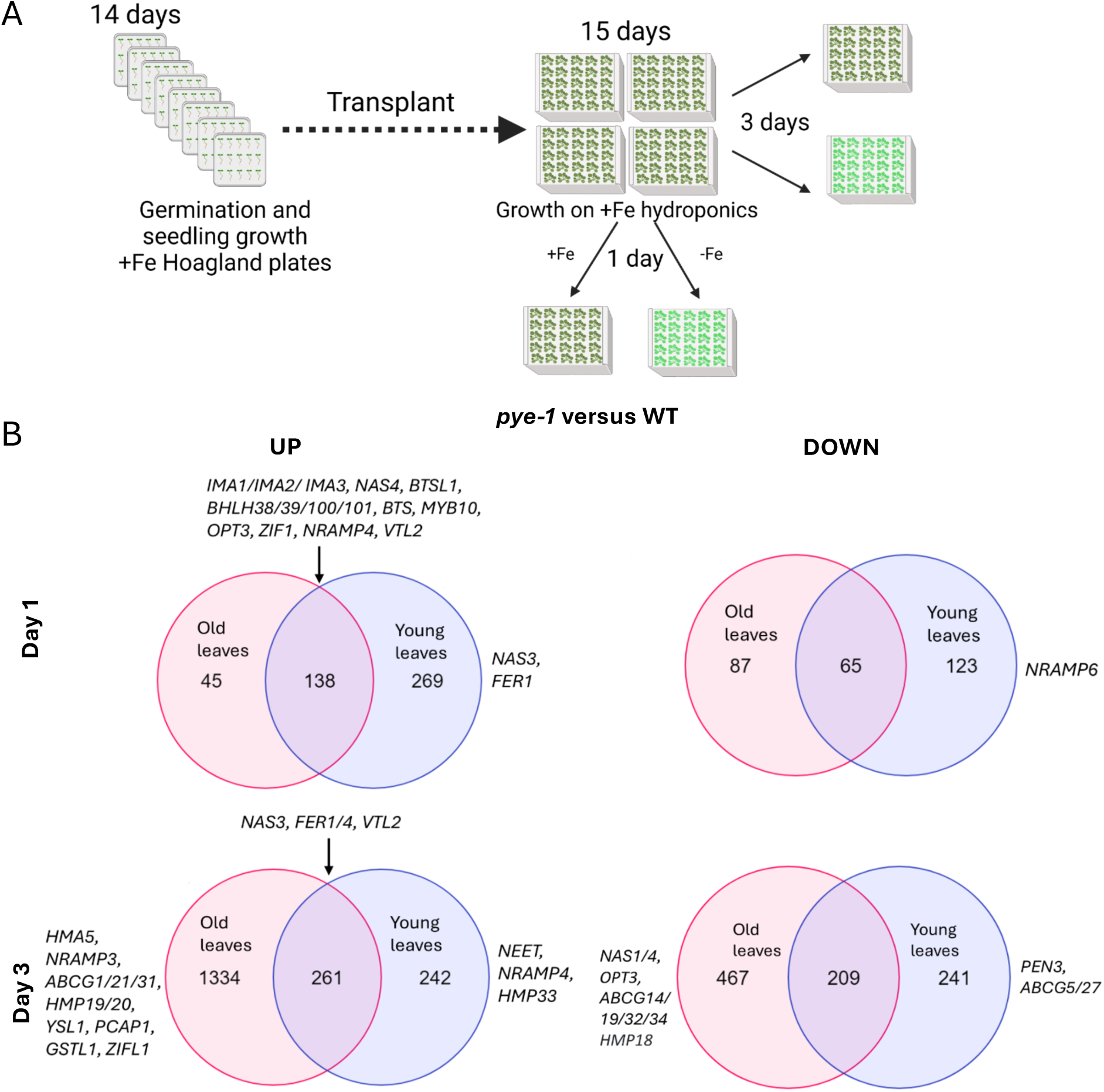
RNA-seq experimental setup and differential expression of Fe homeostasis genes in old and young leaves of *pye-1* versus wild type under Fe deficiency. (A) Overview of the experimental setup for RNA-seq analysis. (B) Venn diagrams of differentially expressed genes (DEGs) in *pye-1* versus wild type (WT) in old leaves (OL) and young leaves (YL) after 1 and 3 days of –Fe, shown separately for up- and downregulated genes. DEG cut-off, log2 fold change (FC) > 0 or < 0, adjusted P < 0.01 (Bonferroni correction). Overlapping areas indicate genes shared between OL and YL. Highlighted genes are Fe homeostasis markers indicating Fe sufficiency (e.g. *NAS3*, *FER1*) or Fe deficiency (e.g. *IMA1/2/3*, *NAS4*, *BTS/BTSL1*, *BHLH38/39/100/101*, *OPT3*, *NRAMP3/4*, *ZIFL1*), based on the Fe homeostasis gene list of Mai et al. (2023). Same data as in Fig. 3B.

**Supplementary Figure S6.**
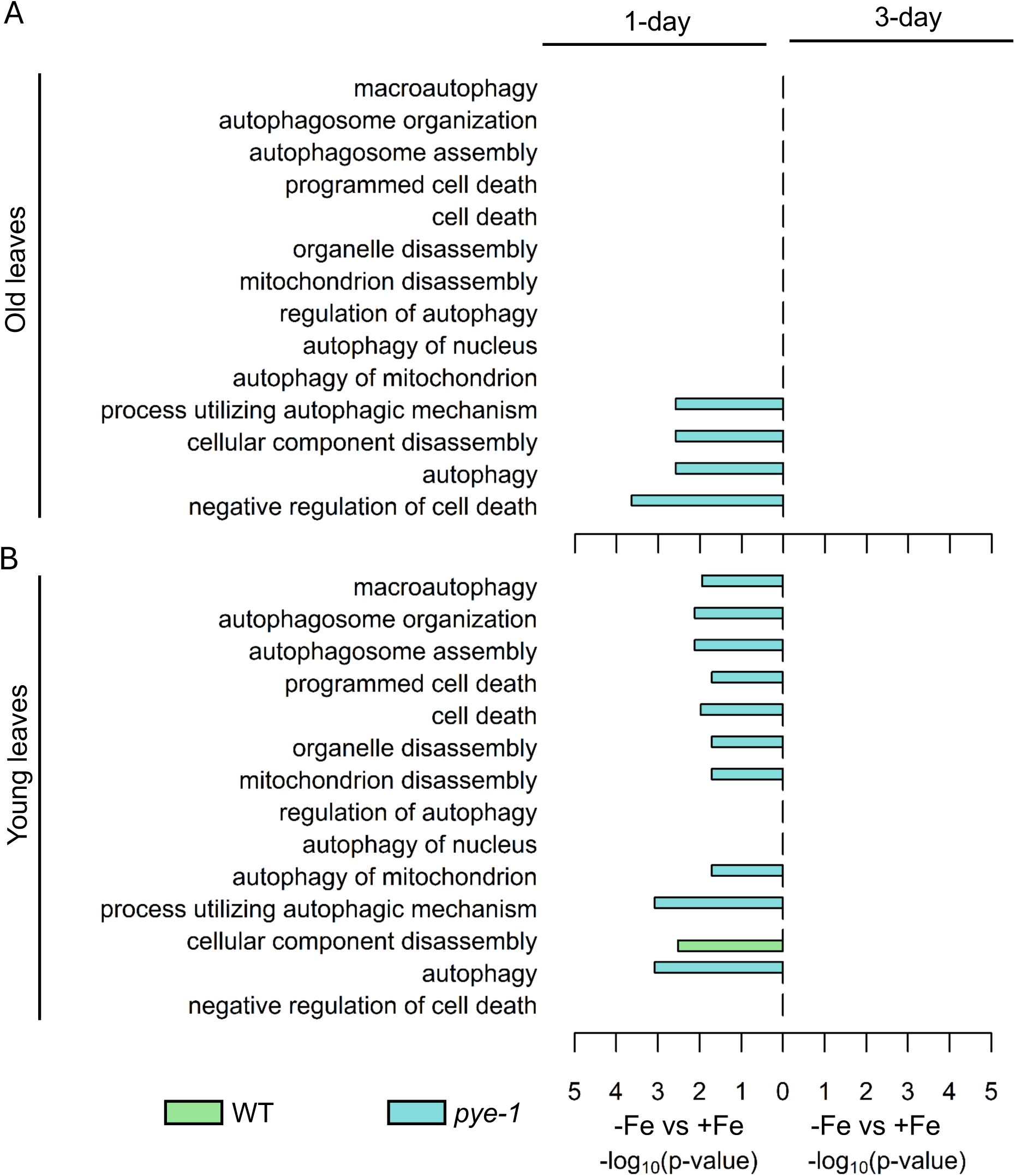
Enrichment of autophagy-related GO terms in old and young leaves of wild type and *pye-1*. Gene ontology (GO) term enrichment among genes differentially regulated at –Fe versus +Fe in wild type (WT) and *pye-1* (A) old leaves and (B) young leaves after 1 and 3 days. Bars show –log10(P-value); Fisher’s exact test (P < 0.05).

**Supplementary Figure S7.**
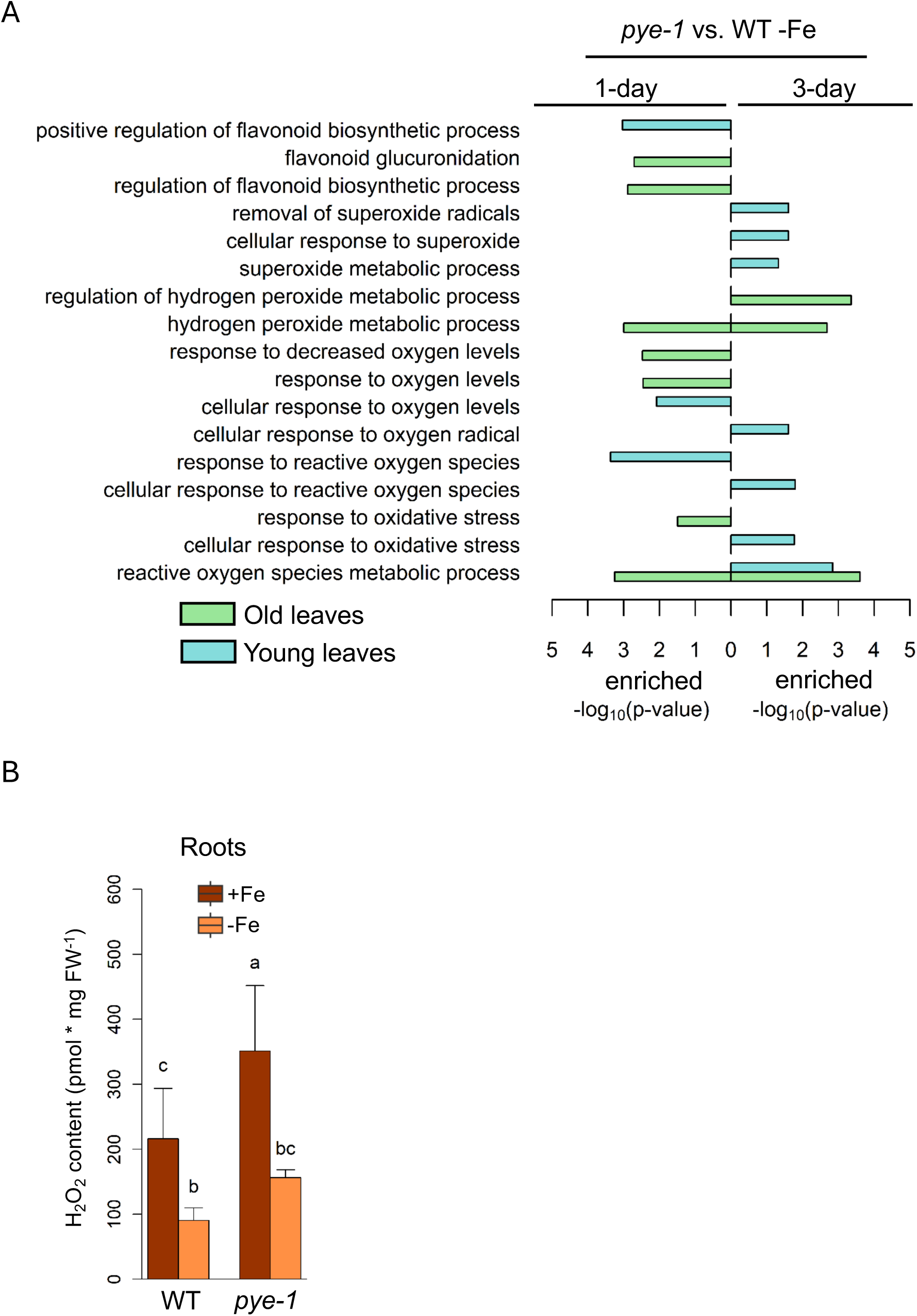
Enrichment of oxidative stress-related GO terms in leaves and H_2_O_2_ content in roots of wild type and *pye-1*. (A) Gene ontology (GO) term enrichment of reactive oxygen species (ROS) homeostasis terms among genes differentially regulated in *pye-1* versus wild type (WT) in old leaves (OL) and young leaves (YL) after 1 and 3 days of –Fe. Bars show –log10(P-value); Fisher’s exact test (P < 0.05). (B) Hydrogen peroxide (H_2_O_2_) content per fresh weight (FW) in roots of WT and *pye-1* at +Fe and –Fe. Bars show mean ± standard deviation (SD). n = 6. Different letters indicate significant differences according to one-way ANOVA and Fisher’s LSD test (P < 0.05).

**Supplementary Figure S8.**
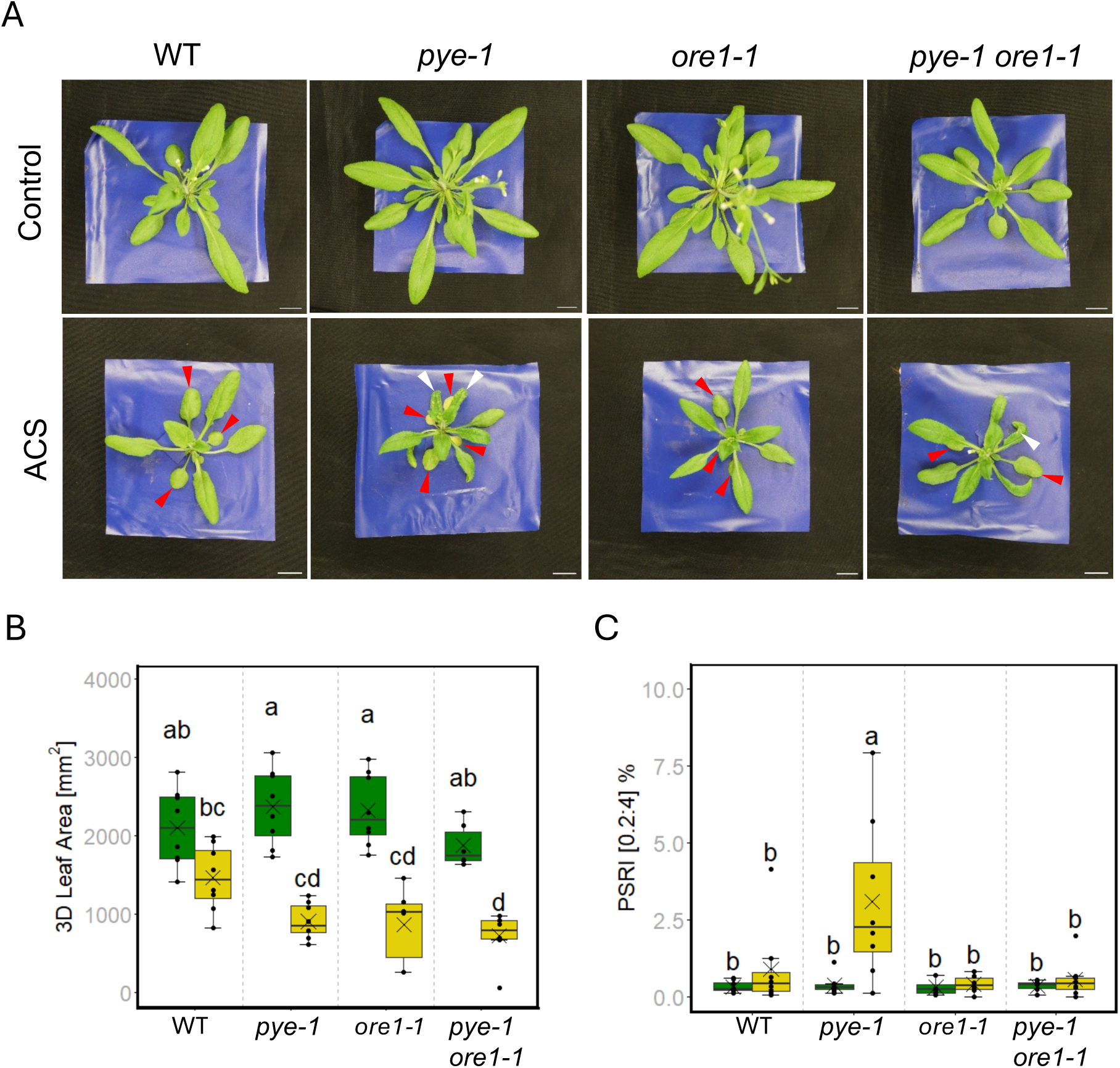
Phenotypes of *pye-1* and *ore1-1* single and double mutants on Fe-deficient alkaline calcareous soil (ACS). (A) Representative images of wild type (WT), *pye-1*, *ore1-1* and *pye-1 ore1-1* plants after 3 weeks on control soil or on ACS. In contrast to *pye-1*, WT, *ore1-1* and *pye-1 ore1-1* show no chlorosis of the oldest leaves (red arrows). White arrowheads indicate leaf curling leaf variegation in young leaves of *pye-1* and *pye-1 ore1-1*. Red arrowheads designate old leaves in eachgenotype. Scale bar = 1 cm. (B) Rosette 3D leaf area and (C) leaf senescence estimated by the plant senescence reflectance index (PSRI), given as the proportion of 3D points forming the rosette with PSRI between 0.2–4%, measured with a PlantEye. n = 6–8. Data are represented in boxplots; horizontal lines inside the boxes are medians, lower and upper boundaries are the 25th and 75th percentiles, whiskers denote the data range. Different letters indicate significant differences according to one-way Analysis of Variance (ANOVA) and Tukey’s post hoc test (P < 0.05).

**Supplementary Figure S9.**
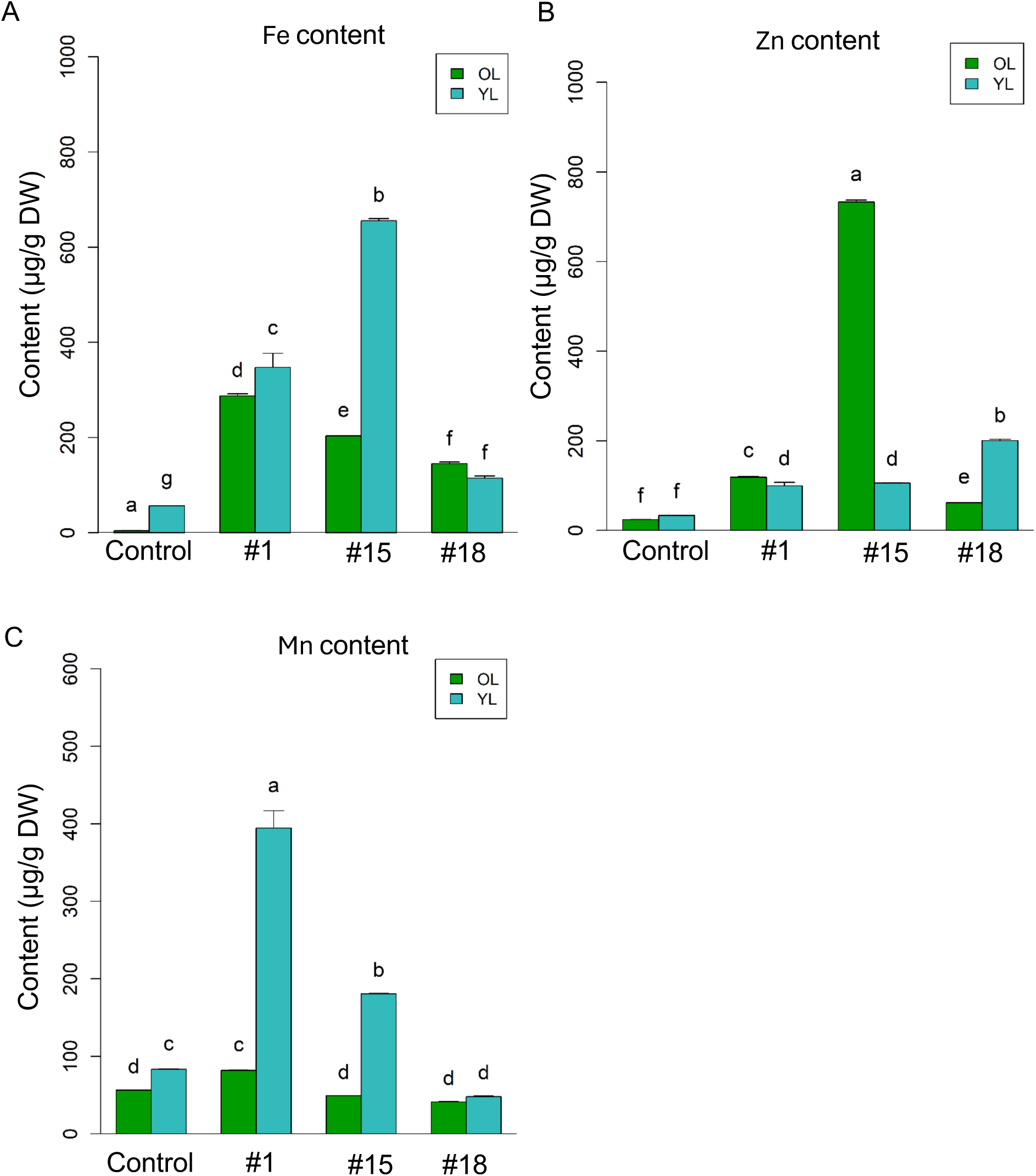
Metal contents in leaves of banana *Mairo3*-edited plants. (A) Fe, (B) Zn and (C) Mn contents per dry weight (DW) in old leaves (OL) and young leaves (YL) of non-edited control and *Mairo3*-edited plants 1, 15 and 18. Bars show mean ± standard deviation (SD). n = 3 technical replicates from the leaves of each gene-edited plant individual. Different letters indicate significant differences according to two-way ANOVA and Tukey’s post hoc test (P < 0.05). Because the gene-edited plants did not produce clonal offshoots (suckers), we could not include biological replicates within each line. Instead, we analyzed three independent gene-edited plants, each representing a separate editing event. From each plant, we sampled two leaves, one old and one young, and measured each leaf sample in three technical replicates.

**Supplementary Figure S10.**
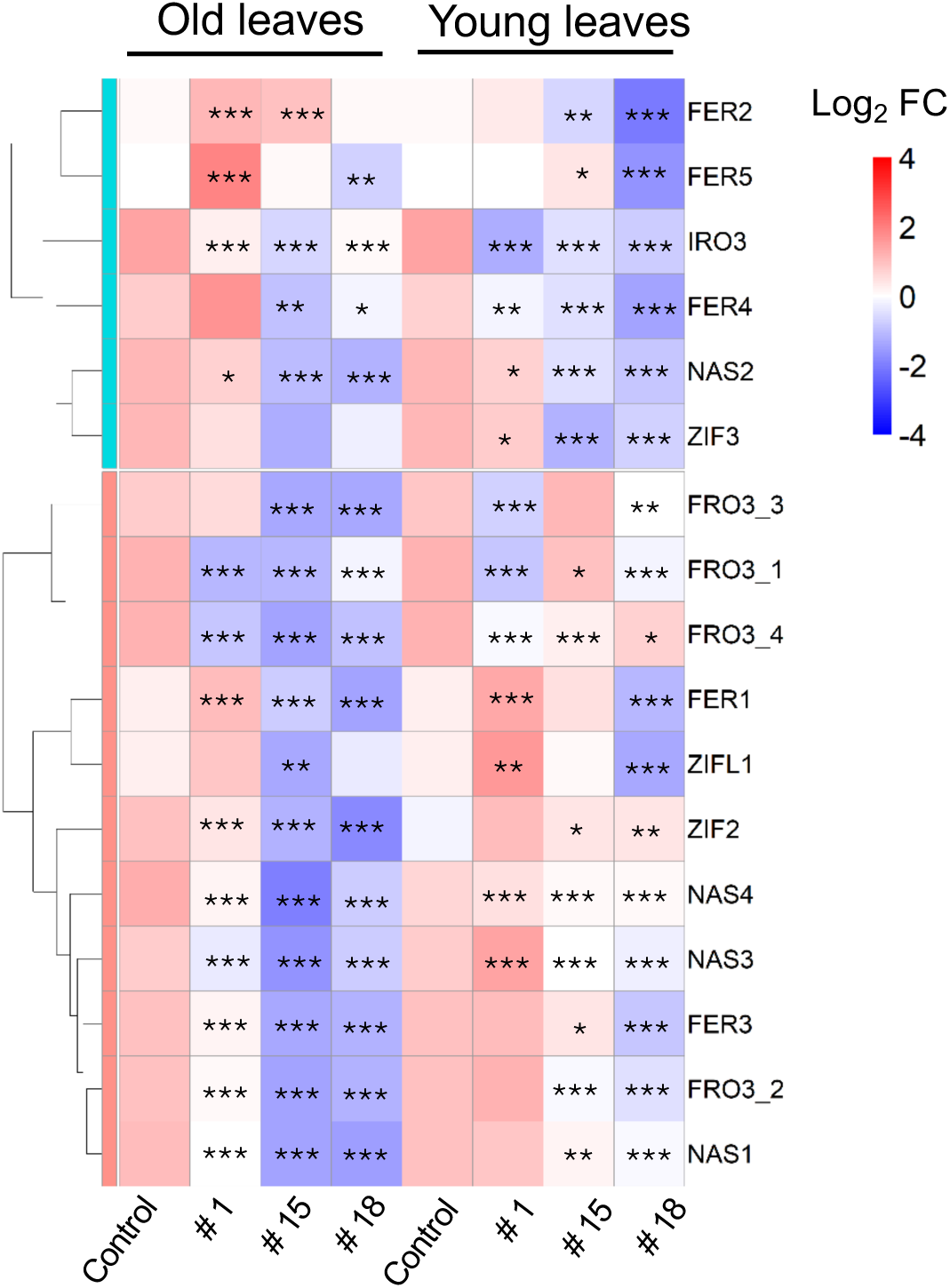
Expression of Fe homeostasis marker genes in banana *Mairo3*-edited plants. Heatmap of Fe homeostasis marker gene expression in old leaves (OL) and young leaves (YL) of non-edited control and *Mairo3*-edited plants 1, 15 and 18. Gene expression was quantified by RT-qPCR and normalized to ACTIN (ΔCT). Log2 fold change (FC) of edited versus non-edited control plants was calculated as log2(2^–ΔΔCT) = –ΔΔCT for OL and YL. Log2 FC values were scaled to Z-scores across OL and YL samples for each gene. Color scale shows Z-scores from lowest (blue) to highest (red). Hierarchical clustering by Ward.D2. n = 3 technical replicates from the leaves of each gene-edited plant individual. Asterisks indicate significant differences between edited and non-edited control plants according to one-way ANOVA followed by Dunnett’s multiple comparison test (*P < 0.05, **P < 0.01, ***P < 0.001; no asterisk, not significant). Because the gene-edited plants did not produce clonal offshoots (suckers), we could not include biological replicates within each line. Instead, we analyzed three independent gene-edited plants, each representing a separate editing event. From each plant, we sampled two leaves, one old and one young, and measured each leaf sample in three technical replicates.

**Supplementary Figure S11.**
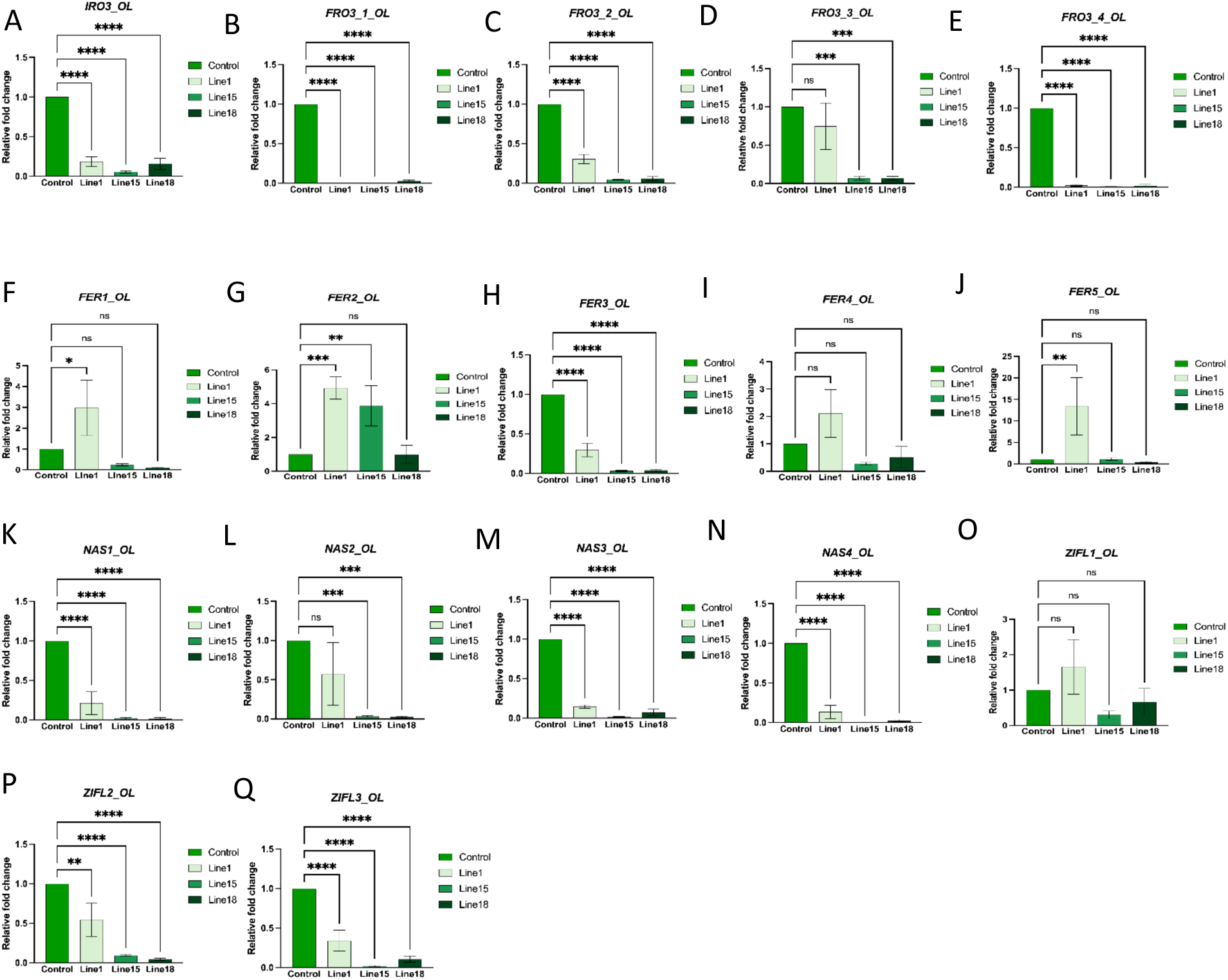
Expression of Fe homeostasis gene paralogs in old leaves of *Mairo3*-edited plants. Relative expression of (A) *MaIRO3*, (B–E) *MaFRO3_1-4*, (F–J) *MaFERRITIN_1-5*, (K–N) *MaNAS_1-4* and (O–Q) *MaZIFL_1-3* in old leaves of non-edited control and *Mairo3*-edited plants 1, 15 and 18, determined by RT-qPCR and normalized to *ACTIN*. Bars show mean ± standard deviation (SD). n = 3 technical replicates from the leaves of each gene-edited plant individual. Asterisks indicate significant differences between edited and non-edited control plants according to one-way ANOVA followed by Dunnett’s multiple comparison test (*P < 0.05, **P < 0.01, ***P < 0.001; no asterisk, not significant). Because the gene-edited plants did not produce clonal offshoots (suckers), we could not include biological replicates within each line. Instead, we analyzed three independent gene-edited plants, each representing a separate editing event. From each plant, we sampled two leaves, one old and one young, and measured each leaf sample in three technical replicates.

**Supplementary Figure S12.**
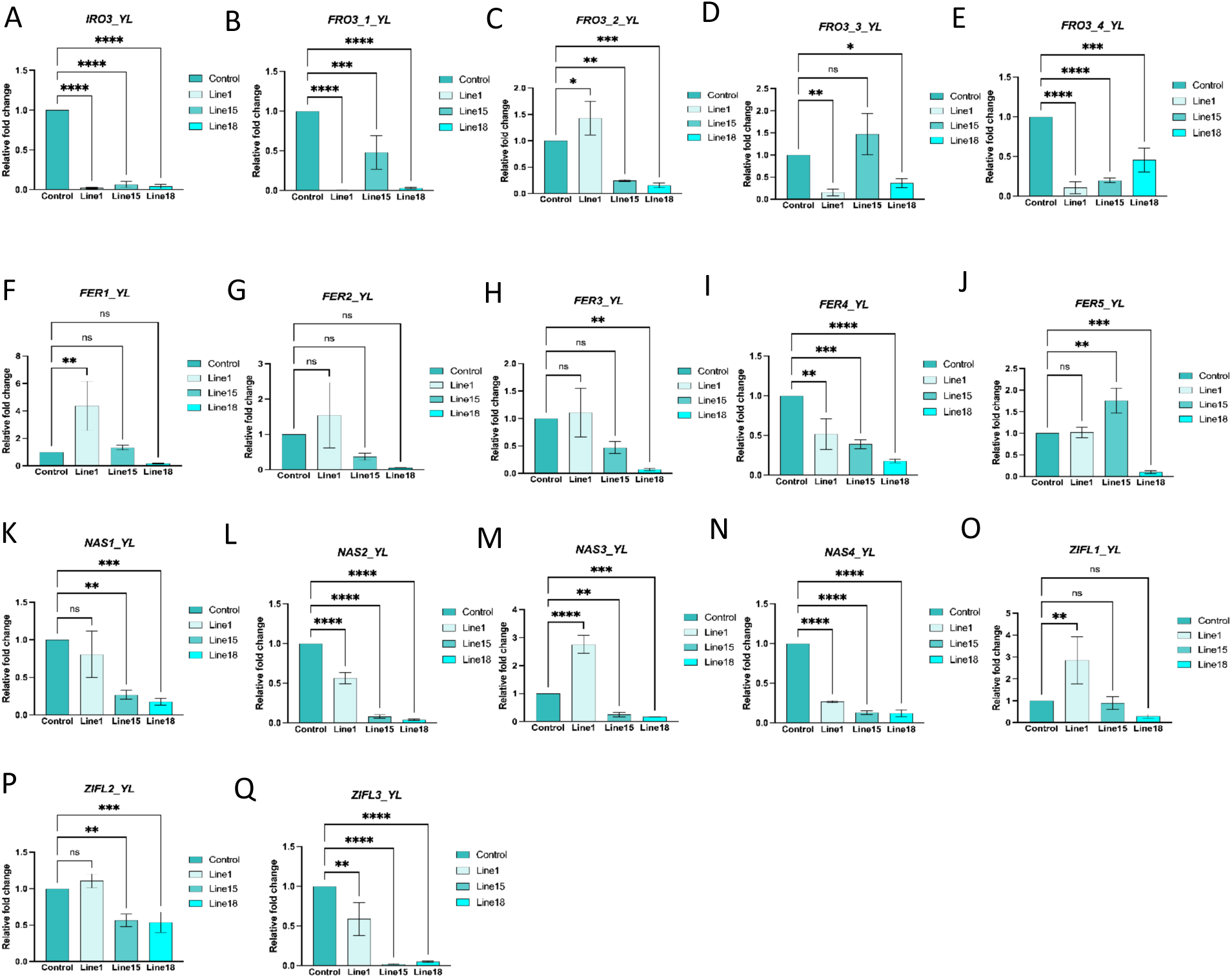
Expression of Fe homeostasis genes in young leaves of *Mairo3*-edited plants. Relative expression of (A) *MaIRO3*, (B–E) *MaFRO3_1-4*, (F–J) *MaFERRITIN_1-5*, (K–N) *MaNAS_1-4* and (O–Q) *MaZIFL_1-3* in young leaves of non-edited control and *Mairo3*-edited plants 1, 15 and 18, determined by RT-qPCR and normalized to *ACTIN*. Bars show mean ± standard deviation (SD). n = 3 technical replicates from the leaves of each gene-edited plant individual. Asterisks indicate significant differences between edited and non-edited control plants according to one-way ANOVA followed by Dunnett’s multiple comparison test (*P < 0.05, **P < 0.01, ***P < 0.001; no asterisk, not significant). Because the gene-edited plants did not produce clonal offshoots (suckers), we could not include biological replicates within each line. Instead, we analyzed three independent gene-edited plants, each representing a separate editing event. From each plant, we sampled two leaves, one old and one young, and measured each leaf sample in three technical replicates.

### Supplementary Tables

**Supplementary Table S1: Different primers used in this study**

**Supplementary Tables S2-S6 file**, containing

Supplementary Table **S2.** Differentially regulated genes in pairwise comparisons of *pye-1* and WT old and young leaves.

Supplementary Table **S3.** Upregulated genes in *pye-1* versus WT old and young leaves at 1-day Fe deficiency.

Supplementary Table **S4.** Downregulated genes in *pye-1* versus WT old and young leaves at 1-day Fe deficiency.

Supplementary Table **S5.** Upregulated genes in *pye-1* versus WT old and young leaves at 3-day Fe deficiency.

Supplementary Table **S6.** Downregulated genes in *pye-1* versus WT old and young leaves at 3-day Fe deficiency.

**Supplementary Tables S7-S8 file**, containing

Supplementary Table **S7.** Summary of Fe homeostasis related genes up-regulated in *pye-1* versus WT old and young leaves.

Supplementary Table **S8.** Detailed expression and fold change values of Fe homeostasis related genes up-regulated in *pye-1* versus WT old and young leaves.

**Supplementary Tables S9-S25 file**, containing

Supplementary Table **S9.** GO enrichment of upregulated DEGs in *pye-1* versus WT old leaves at day 1 -Fe.

Supplementary Table **S10.** GO enrichment of downregulated DEGs in *pye-1* versus WT old leaves at day 1 -Fe.

Supplementary Table **S11.** GO enrichment of upregulated DEGs in *pye-1* versus WT old leaves at day 3 -Fe.

Supplementary Table **S12.** GO enrichment of downregulated DEGs in *pye-1* versus WT old leaves at day 3 -Fe.

Supplementary Table **S13.** GO enrichment of upregulated DEGs in *pye-1* versus WT young leaves at day 1 -Fe.

Supplementary Table **S14.** GO enrichment of downregulated DEGs in *pye-1* versus WT young leaves at day 1 -Fe.

Supplementary Table **S15.** GO enrichment of upregulated DEGs in *pye-1* versus WT young leaves at day 3 -Fe.

Supplementary Table **S16.** GO enrichment of downregulated DEGs in *pye-1* versus WT young leaves at day 3 -Fe.

Supplementary Table **S17.** GO enrichment of autophagy and autophagy-related terms in *pye-1* old leaves 1-day -Fe versus +Fe.

Supplementary Table **S18.** GO enrichment of autophagy and autophagy-related terms in wild-type young leaves 1-day -Fe versus +Fe.

Supplementary Table **S19.** GO enrichment of autophagy and autophagy-related terms in *pye-1* young leaves 1-day -Fe versus +Fe.

Supplementary Table **S20.** List of senescence-related genes regulated in *pye-1* versus WT old and young leaves.

Supplementary Table **S21.** List of photosynthesis-related genes regulated in *pye-1* versus WT old and young leaves.

Supplementary Table **S22.** GO enrichment of reactive oxygen species and oxidative stress terms in old leaves of *pye-1* versus WT 1-day -Fe.

Supplementary Table **S23.** GO enrichment of reactive oxygen species and oxidative stress terms in young leaves of *pye-1* versus WT 1-day -Fe.

Supplementary Table **S24.** GO enrichment of reactive oxygen species and oxidative stress terms in old leaves of *pye-1* versus WT 3-day -Fe.

Supplementary Table **S25.** GO enrichment of reactive oxygen species and oxidative stress terms in young leaves of *pye-1* versus WT 3-day -Fe.

## Funding

This work was funded by the Deutsche Forschungsgemeinschaft (DFG, German Research Foundation) under Germany’s Excellence Strategy-EXC-2048/1-project ID 390686111, the BRIC-NABI Core grant, Department of Biotechnology, Ministry of Science and Technology (BT/PR51096/NER/95/1987/2023), and the Biotechnology Industry Research Assistance Council (BIRAC/Tech Transfer/08/ I2/QUT-BBF). The work was further funded by the Deutsche Forschungsgemeinschaft (DFG, German Research Foundation) - TRR 341/1 - 456082119. S. K. received funding from the Cluster of Excellence on Plant Sciences (CEPLAS) for a research visit to Heinrich Heine University Düsseldorf (HHU), Germany. Research in the DGM-C lab was supported by the US National Science Foundation (Award MCB-2224839), USDA NIFA (2026-67013-45818), and the MU CAFNR Joy of Discovery program. The work of Á. S. and M. G. was supported by grant K-146865 of the National Research, Development and Innovation Office, Hungary (NKFIH). The XRF imaging facility was funded by the European Structural and Investment Funds (VEKOP-2.3.3-15-2016-00008).

## Conflicts of interest

The authors declare no competing conflicts of interest.

## Data availability statement

Upon publication, relevant data will be made available in the Supplementary Material. RNA-seq data have been deposited in the NCBI Gene Expression Omnibus (GEO) under accession number GSE341XXX and will be released upon publication.

## Notes

### Competing Interest Statement

The authors have declared no competing interest.

## References

Akmakjian, G. Z., Riaz, N., & Guerinot, M. L. (2021). Photoprotection during iron deficiency is mediated by the bHLH transcription factors PYE and ILR3. Proceedings of the National Academy of Sciences, 118(40), e2024918118. 10.1073/pnas.2024918118

Avin-Wittenberg, T. (2019). Autophagy and its role in plant abiotic stress management. Plant, Cell & Environment, 42(3), 1045–1053. 10.1111/pce.13404

Awasthi, P., Khan, S., Lakhani, H., Chaturvedi, S., Shivani, Kaur N., Singh, J., Kesarwani, A. K., & Tiwari, S. (2022). Transgene-free genome editing supports the role of carotenoid cleavage dioxygenase 4 as a negative regulator of β-carotene in banana. Journal of Experimental Botany, 73(11), 3401–3416. 10.1093/jxb/erac042

Balazadeh, S., Kwasniewski, M., Caldana, C., Mehrnia, M., Zanor, M. I., Xue, G.-P., & Mueller-Roeber, B. (2011). ORS1, an H2O2-Responsive NAC Transcription Factor, Controls Senescence in Arabidopsis thaliana. Molecular Plant, 4(2), 346–360. 10.1093/mp/ssq080

Balazadeh, S., Riaño-Pachón, D. M., & Mueller-Roeber, B. (2008). Transcription factors regulating leaf senescence in Arabidopsis thaliana. Plant Biology, 10(s1), 63–75. 10.1111/j.1438-8677.2008.00088.x

Balazadeh, S., Siddiqui, H., Allu, A. D., Matallana-Ramirez, L. P., Caldana, C., Mehrnia, M., Zanor, M.-I., Köhler, B., & Mueller-Roeber, B. (2010). A gene regulatory network controlled by the NAC transcription factor ANAC092/AtNAC2/ORE1 during salt-promoted senescence. The Plant Journal, 62(2), 250–264. 10.1111/j.1365-313X.2010.04151.x

Balazadeh, S., Wu, A., & Mueller-Roeber, B. (2010). Salt-triggered expression of the ANAC092-dependent senescence regulon in Arabidopsis thaliana. Plant Signaling & Behavior, 5(6), 733–735. 10.4161/psb.5.6.11694

Balparda, M., Armas, A. M., Estavillo, G. M., Roschzttardtz, H., Pagani, M. A., & Gomez-Casati, D. F. (2020). The PAP/SAL1 retrograde signaling pathway is involved in iron homeostasis. Plant Molecular Biology, 102(3), Article 3. 10.1007/s11103-019-00950-7

Balparda, M., Armas, A. M., Gomez-Casati, D. F., & Pagani, M. A. (2021). PAP/SAL1 retrograde signaling pathway modulates iron deficiency response in alkaline soils. Plant Science, 304, 110808. 10.1016/j.plantsci.2020.110808

Bernal, M., Casero, D., Singh, V., Wilson, G. T., Grande, A., Yang, H., Dodani, S. C., Pellegrini, M., Huijser, P., Connolly, E. L., Merchant, S. S., & Krämer, U. (2012). Transcriptome Sequencing Identifies SPL7-Regulated Copper Acquisition Genes FRO4/FRO5 and the Copper Dependence of Iron Homeostasis in Arabidopsis. The Plant Cell, 24(2), 738–761. 10.1105/tpc.111.090431

Bresson, J., Bieker, S., Riester, L., Doll, J., & Zentgraf, U. (2018). A guideline for leaf senescence analyses: From quantification to physiological and molecular investigations. Journal of Experimental Botany, 69(4), 769–786. 10.1093/jxb/erx246

Briat, J.-F., Ravet, K., Arnaud, N., Duc, C., Boucherez, J., Touraine, B., Cellier, F., & Gaymard, F. (2010). New insights into ferritin synthesis and function highlight a link between iron homeostasis and oxidative stress in plants. Annals of Botany, 105(5), 811–822. 10.1093/aob/mcp128

Brumbarova, T., Le, C., & Bauer, P. (2016). Hydrogen Peroxide Measurement in Arabidopsis Root Tissue Using Amplex Red. BIO-PROTOCOL, 6(21). 10.21769/BioProtoc.1999

Cai, Y., Lei, R., Zhao, J., Ping, H., Wang, D., Li, Y., & Liang, G. (2026). CITF1 fine-tunes FIT activity to regulate Fe uptake. The Plant Cell, 38(6), koag184. 10.1093/plcell/koag184

Cai, Y., Li, Y., & Liang, G. (2021). FIT and bHLH Ib transcription factors modulate iron and copper crosstalk in Arabidopsis. Plant, Cell & Environment, 44(5), 1679–1691. 10.1111/pce.14000

Cailliatte, R., Lapeyre, B., Briat, J.-F., Mari, S., & Curie, C. (2009). The NRAMP6 metal transporter contributes to cadmium toxicity. Biochemical Journal, 422(2), 217–228. 10.1042/BJ20090655

Cao, J., Liu, H., Tan, S., & Li, Z. (2023). Transcription Factors-Regulated Leaf Senescence: Current Knowledge, Challenges and Approaches. International Journal of Molecular Sciences, 24(11), 9245. 10.3390/ijms24119245

Carey-fung, V., O’Brien, M., Beasley, J. T., & Johnson, A.A.T. (2022). A Model to incorporate the bHLH Transcription Factor OsIRO3 within the Rice Iron Homeostasis Regulatory Network. International Journal of Molecular Sciences, 23(3), 1635. 10.3390/ijms23031635

Chaudhary, R., Singh, S., Jha, A., & Tiwari, S. (2026a). Banana *WOX6* synergizes with *WUS2* to induce hormone-free regeneration via LAFL activation and metabolic reprogramming. Scientia Horticulturae, 362, 114883. 10.1016/j.scienta.2026.114883

Chaudhary, R., Singh, S., Ali, U., & Tiwari, S. (2026b). Cross-Species Reprogramming of Developmental Plasticity and Metabolic Rewiring via Banana-Derived WUS2 Developmental Regulator. Plant Biotechnology Journal 24, no. 6: 4174–4189. 10.1111/pbi.70625.

Chia, J. C., Liu, X., Dey, S., Yan, J., Niu, Y., & Vatamaniuk, O. K. (2026). CITF1 interacts with FIT and regulates copper-iron crosstalk in Arabidopsis. The Plant Cell, 38(5), koag114. 10.1093/plcell/koag114

Chia, J.-C., Woll, A. R., Smieska, L., & Vatamaniuk, O. K. (2023). Visualizing Metal Distribution in Plants Using Synchrotron X-Ray Fluorescence Microscopy Techniques. In J. Jeong (Ed.), Plant Iron Homeostasis: Methods and Protocols (pp. 177–189). Springer US. 10.1007/978-1-0716-3183-6_14

Chia, J.-C., Yan, J., Rahmati Ishka, M., Faulkner, M. M., Simons, E., Huang, R., Smieska, L., Woll, A., Tappero, R., Kiss, A., Jiao, C., Fei, Z., Kochian, L. V., Walker, E., Piñeros, M., & Vatamaniuk, O. K. (2023). Loss of OPT3 function decreases phloem copper levels and impairs crosstalk between copper and iron homeostasis and shoot-to-root signaling in Arabidopsis thaliana. The Plant Cell, 35(6), 2157–2185. 10.1093/plcell/koad053

Cooper, T., Phillips, A., Daniells, J., Stewart, Z., Matovu, M., Harding, R., Dale, J. L., & Paul, J.-Y. (2025). Towards Iron Biofortification of Banana (Musa spp.): A Comparative Study of Fruit Mineral Micronutrient Concentrations and Phylogenetic Insights Into Iron Homeostasis. Food and Energy Security, 14(3), e70104. 10.1002/fes3.70104

Das, T., Barman, T., & Prasad, A. (2025). Precision editing to improve fruit traits: CRISPR/Cas into the picture. Protoplasma, 263(3), 735–746. 10.1007/s00709-025-02144-z

Delhaize, E., Gruber, B. D., Pittman, J. K., White, R. G., Leung, H., Miao, Y., Jiang, L., Ryan, P. R., & Richardson, A. E. (2007). A role for the AtMTP11 gene of Arabidopsis in manganese transport and tolerance. The Plant Journal, 51(2), 198–210. 10.1111/j.1365-313X.2007.03138.x

Diaz-Mendoza, M., Velasco-Arroyo, B., Santamaria, M. E., González-Melendi, P., Martinez, M., & Diaz, I. (2016). Plant senescence and proteolysis: Two processes with one destiny. Genetics and Molecular Biology, 39(3), 329–338. 10.1590/1678-4685-GMB-2016-0015

Dou, T., Hu, C., Zhong, Q., Qin, F., Sheng, O., Yang, Q., Deng, G., He, W., Gao, H., Dong, T., Yi, G., & Bi, F. (2025). CRISPR/Cas9-mediated dysfunction of pectate lyase *MaPL11* enhances postharvest shelf-life in banana. Holticultural Plant Journal. 10.1016/j.hpj.2025.10.006

Durand, M., Mainson, D., Porcheron, B., Maurousset, L., Lemoine, R., & Pourtau, N. (2018). Carbon source-sink relationship in Arabidopsis thaliana: The role of sucrose transporters. Planta, 247(3), 587–611. 10.1007/s00425-017-2807-4

Eroglu, S., Meier, B., von Wirén, N., & Peiter, E. (2016). The Vacuolar Manganese Transporter MTP8 Determines Tolerance to Iron Deficiency-Induced Chlorosis in Arabidopsis. Plant Physiology, 170(2), 1030–1045. 10.1104/pp.15.01194

Escudero, V., Ferreira Sánchez, D., Abreu, I., Sopeña-Torres, S., Makarovsky-Saavedra, N., Bernal, M., Krämer, U., Grolimund, D., González-Guerrero, M., & Jordá, L. (2022). Arabidopsis thaliana Zn2+-efflux ATPases HMA2 and HMA4 are required for resistance to the necrotrophic fungus Plectosphaerella cucumerina BMM. Journal of Experimental Botany, 73(1), 339–350. 10.1093/jxb/erab400

Estavillo, G. M., Crisp, P. A., Pornsiriwong, W., Wirtz, M., Collinge, D., Carrie, C., Giraud, E., Whelan, J., David, P., Javot, H., Brearley, C., Hell, R., Marin, E., & Pogson, B. J. (2011). Evidence for a SAL1-PAP Chloroplast Retrograde Pathway That Functions in Drought and High Light Signaling in Arabidopsis. The Plant Cell, 23(11), 3992–4012. 10.1105/tpc.111.091033

FAO. (2026, January 28). Banana Market Review. Preliminary results 2025. FAO. https://www.fao.org/markets-and-trade/do-not-touch/all-widgets/banana-market-review.-preliminary-results-2025/en

Fenton, H. J. H. (1894). OXIDATION OF TARTARIC ACID IN PRESENCE OF IRON. Journal of the Chemical Society, Transactions, 65, 899-910. 10.1039/CT8946500899

Fichman, Y., Miller, G., & Mittler, R. (2019). Whole-Plant Live Imaging of Reactive Oxygen Species. Molecular Plant, 12(9), 1203–1210. 10.1016/j.molp.2019.06.003

Fukao, Y., Ferjani, A., Tomioka, R., Nagasaki, N., Kurata, R., Nishimori, Y., Fujiwara, M., & Maeshima, M. (2011). iTRAQ Analysis Reveals Mechanisms of Growth Defects Due to Excess Zinc in Arabidopsis. Plant Physiology, 155(4), 1893–1907. 10.1104/pp.110.169730

Gao, F., & Dubos, C. (2024). The arabidopsis bHLH transcription factor family. Trends in Plant Science, 29(6), 668–680. 10.1016/j.tplants.2023.11.022

Gao, F., Li, M., & Dubos, C. (2024). bHLH121 and clade IVc bHLH transcription factors synergistically function to regulate iron homeostasis in Arabidopsis thaliana. Journal of Experimental Botany, 75(10), 2933–2950. 10.1093/jxb/erae072

Gao, F., Robe, K., Bettembourg, M., Navarro, N., Rofidal, V., Santoni, V., Gaymard, F., Vignols, F., Roschzttardtz, H., Izquierdo, E., & Dubos, C. (2020). The Transcription Factor bHLH121 Interacts with bHLH105 (ILR3) and Its Closest Homologs to Regulate Iron Homeostasis in Arabidopsis. The Plant Cell, 32(2), 508–524. 10.1105/tpc.19.00541

Gjindali, A., & Johnson, G. N. (2023). Photosynthetic acclimation to changing environments. Biochemical Society Transactions, 51(2), 473–486. 10.1042/BST20211245

Gracheva, M., Homonnay, Z., Singh, A., Fodor, F., Marosi, V. B., Solti, Á., & Kovács, K. (2022). New aspects of the photodegradation of iron(III) citrate: Spectroscopic studies and plant-related factors. Photochemical & Photobiological Sciences, 21(6), Article 6. 10.1007/s43630-022-00188-1

Gracheva, M., Sági-Kazar, S., Farkas, S. Z., Cseh, B., Koszti, S., Bonanni, V., Zizic, S., Enkhbileg, E., Vogel-Sikus, K., Píeter, P., Solymosi, K., Kovacs, K., Gianoncelli, ., Solti, .Á. (2026). Ferritin-mediated transient iron sequestration facilitates chloroplast iron recycling during leaf senescence. Plant Physiology and Biochemistry, 232, 111124. 10.1016/j.plaphy.2026.111124

Hanikenne, M., Esteves, S. M., Fanara, S., & Rouached, H. (2021). Coordinated homeostasis of essential mineral nutrients: A focus on iron. Journal of Experimental Botany, 72(6), 2136–2153. 10.1093/jxb/eraa483

Hantzis, L. J., Kroh, G. E., Jahn, C. E., Cantrell, M., Peers, G., Pilon, M., & Ravet, K. (2018). A Program for Iron Economy during Deficiency Targets Specific Fe Proteins. Plant Physiology, 176(1), 596–610. 10.1104/pp.17.01497

Haydon, M. J., Kawachi, M., Wirtz, M., Hillmer, S., Diger Hell, R., & Krämer, U. (2012). Vacuolar nicotianamine has critical and distinct roles under iron deficiency and for zinc sequestration in Arabidopsis. The Plant Cell. 10.1105/tpc.111.095042

Henriques, R., Jásik, J., Klein, M., Martinoia, E., Feller, U., Schell, J., Pais, M. S., & Koncz, C. (2002). Knock-out of Arabidopsis metal transporter gene IRT1 results in iron deficiency accompanied by cell differentiation defects. Plant Molecular Biology, 50, 587–597

Himelblau, E., & Amasino, R. M. (2001). Nutrients mobilized from leaves of Arabidopsis thaliana during leaf senescence. Journal of Plant Physiology, 158(10), 1317–1323. 10.1078/0176-1617-00608

Hu, B., Jin, J., Guo, A.-Y., Zhang, H., Luo, J., & Gao, G. (2015). GSDS 2.0: An upgraded gene feature visualization server. Bioinformatics, 31(8), 1296–1297. 10.1093/bioinformatics/btu817

Huijser, P., & Schmid, M. (2011). The control of developmental phase transitions in plants. Development, 138(19), 4117–4129. 10.1242/dev.063511

ICMR. (2024). Dietary Guidelines for Indians (2024 Edition) by ICMR-NIN | Nutrition Connect. https://nutritionconnect.org/resource-center/dietary-guidelines-indians-2024-edition-icmr-nin

Jeong, J., & Guerinot, M. L. (2009). Homing in on iron homeostasis in plants. Trends in Plant Science, 14(5), 280–285

Jo, L., & Kajala, K. (2024). ggPlantmap: An open-source R package for the creation of informative and quantitative ggplot maps derived from plant images. Journal of Experimental Botany, 75(17), 5366–5376. 10.1093/jxb/erae043

Kanwar, P., Baby, D., & Bauer, P. (2021). Interconnection of iron and osmotic stress signalling in plants: Is FIT a regulatory hub to cross-connect abscisic acid responses? Plant Biology, 23(S1), 31–38. 10.1111/plb.13261

Kaur, N., Alok, A., Shivani, Kaur N., Pandey, P., Awasthi, P., & Tiwari, S. (2017). CRISPR/Cas9-mediated efficient editing in phytoene desaturase (PDS) demonstrates precise manipulation in banana cv. Rasthali genome. Functional & Integrative Genomics, 18(1), 89–99. 10.1007/s10142-017-0577-5

Kaur, N., Alok, A., Shivani, Kumar, P., Kaur, N., Awasthi, P., Chaturvedi, S., Pandey, P., Pandey, A., Pandey, A. K., & Tiwari, S. (2020). CRISPR/Cas9 directed editing of *lycopene epsilon-cyclase* modulates metabolic flux for β-carotene biosynthesis in banana fruit. Metabolic Engineering, 59, 76–86. 10.1016/j.ymben.2020.01.008

Khan, S., Ali, U., Verma, S., Kumar, V., & Tiwari, S. (2025). Mineral content variation in *Musa* genomes: Implications for banana nutritional value and fruit development. Journal of Food Composition and Analysis, 148, 108211. 10.1016/j.jfca.2025.108211

Kim, H. J., Nam, H. G., & Lim, P. O. (2016). Regulatory network of NAC transcription factors in leaf senescence. Current Opinion in Plant Biology, 33, 48–56. 10.1016/j.pbi.2016.06.002

Kim, J. H., Woo, H. R., Kim, J., Lim, P. O., Lee, I. C., Choi, S. H., Hwang, D., & Nam, H. G. (2009). Trifurcate Feed-Forward Regulation of Age-Dependent Cell Death Involving miR164 in Arabidopsis. Science, 323(5917), 1053–1057. 10.1126/science.1166386

Klatte, M., Schuler, M., Wirtz, M., Fink-Straube, C., Hell, R., & Bauer, P. (2009). The Analysis of Arabidopsis Nicotianamine Synthase Mutants Reveals Functions for Nicotianamine in Seed Iron Loading and Iron Deficiency Responses. Plant Physiology, 150(1), 257. 10.1104/PP.109.136374

Knopf, M. C., & Bauer, P. (2025). Affordable Non-Invasive Machine-Aided Phenotyping Identifies Phenotypic Variation to Soil Stress Across the Arabidopsis thaliana Life Cycle. Physiologia Plantarum, 177(4), e70427. 10.1111/ppl.70427

Kolberg, L., Raudvere, U., Kuzmin, I., Adler, P., Vilo, J., & Peterson, H. (2023). g:Profiler-Interoperable web service for functional enrichment analysis and gene identifier mapping (2023 update). Nucleic Acids Research, 51(W1), W207–W212. 10.1093/nar/gkad347

Kölling, K., Müller, A., Flütsch, P., & Zeeman, S. C. (2013). A device for single leaf labelling with CO2 isotopes to study carbon allocation and partitioning in Arabidopsis thaliana. Plant Methods, 9, 45. 10.1186/1746-4811-9-45

Kumar, G. B. S., Srinivas, L., & Ganapathi, T. R. (2010). Iron Fortification of Banana by the Expression of Soybean Ferritin. Biological Trace Element Research, 142(2), 232–241. 10.1007/s12011-010-8754-6

Kunz, H.-H., Scharnewski, M., Feussner, K., Feussner, I., Flügge, U.-I., Fulda, M., & Gierth, M. (2009). The ABC Transporter PXA1 and Peroxisomal β-Oxidation Are Vital for Metabolism in Mature Leaves of Arabidopsis during Extended Darkness. The Plant Cell, 21(9), 2733–2749. 10.1105/tpc.108.064857

Lanquar, V., Lelièvre, F., Bolte, S., Hamès, C., Alcon, C., Neumann, D., Vansuyt, G., Curie, C., Schröder, A., Krämer, U., Barbier-Brygoo, H., & Thomine, S. (2005). Mobilization of vacuolar iron by AtNRAMP3 and AtNRAMP4 is essential for seed germination on low iron. The EMBO Journal, 24(23), 4041. 10.1038/SJ.EMBOJ.7600864

Lanquar, V., Ramos, M. S., Lelièvre, F., Barbier-Brygoo, H., Krieger-Liszkay, A., Krämer, U., & Thomine, S. (2010). Export of Vacuolar Manganese by AtNRAMP3 and AtNRAMP4 Is Required for Optimal Photosynthesis and Growth under Manganese Deficiency. Plant Physiology, 152(4), 1986–1999. 10.1104/pp.109.150946

Le, C. T. T., Brumbarova, T., Ivanov, R., Stoof, C., Weber, E., Mohrbacher, J., Fink-Straube, C., & Bauer, P. (2016). ZINC FINGER OF ARABIDOPSIS THALIANA12 (ZAT12) Interacts with FER-LIKE IRON DEFICIENCY-INDUCED TRANSCRIPTION FACTOR (FIT) Linking Iron Deficiency and Oxidative Stress Responses1[OPEN]. Plant Physiology, 170(1), 540–557. 10.1104/pp.15.01589

Lekhana, M. V., Meena, R. K., Anirudh, T. V., Barman, M., Kumar, A., Reddy, M. S. S., Sharma, A. K., Bahuguna, R. N., & Singh, S. K. (2025). Effect of terminal heat stress on stay-green and senescence process could explain genetic variation in grain yield and nutritional profile in wheat (Triticum aestivum L.). Plant Growth Regulation, 105(5), 1545–1557. 10.1007/s10725-025-01345-z

Le¡ková, A., Giehl, R. F. H., Hartmann, A., Farga¡ová, A., & von Wirén, N. (2017). Heavy Metals Induce Iron Deficiency Responses at Different Hierarchic and Regulatory Levels. Plant Physiology, 174(3), 1648–1668. 10.1104/pp.16.01916

Li, C., Li, Y., Xu, P., & Liang, G. (2022). OsIRO3 negatively regulates Fe homeostasis by repressing the expression of OsIRO2. The Plant Journal, 111(4), 966–978. 10.1111/tpj.15864

Li, L., Zhu, Z., Liao, Y., Yang, C., Fan, N., Zhang, J., Yamaji, N., Dirick, L., Ma, J. F., Curie, C., & Huang, C.-F. (2022). NRAMP6 and NRAMP1 cooperatively regulate root growth and manganese translocation under manganese deficiency in Arabidopsis. The Plant Journal, 110(6), 1564–1577. 10.1111/tpj.15754

Lichtblau, D. M., Baby, D., Khan, M., Trofimov, K., Ari, Y., Schwarz, B., & Bauer, P. (2024). The small iron-deficiency-induced protein OLIVIA and its relation to the bHLH transcription factor POPEYE. 10.1371/journal.pone.0295732

Lichtblau, D. M., Schwarz, B., Baby, D., Endres, C., Sieberg, C., & Bauer, P. (2022). The Iron Deficiency-Regulated Small Protein Effector FEP3/IRON MAN1 Modulates Interaction of BRUTUS-LIKE1 With bHLH Subgroup IVc and POPEYE Transcription Factors. 10.3389/fpls.2022.930049

Lin, W., Huang, D., Shi, X., Deng, B., Ren, Y., Lin, W., & Miao, Y. (2019). H2O2 as a Feedback Signal on Dual-Located WHIRLY1 Associates with Leaf Senescence in Arabidopsis. Cells, 8(12), 1585. 10.3390/cells8121585

Lingam, S., Mohrbacher, J., Brumbarova, T., Potuschak, T., Fink-Straube, C., Blondet, E., Genschik, P., & Bauer, P. (2011). Interaction between the bHLH Transcription Factor FIT and ETHYLENE INSENSITIVE3/ETHYLENE INSENSITIVE3-LIKE1 Reveals Molecular Linkage between the Regulation of Iron Acquisition and Ethylene Signaling in Arabidopsis[C][W]. The Plant Cell, 23(5), 1815–1829. 10.1105/tpc.111.084715

Long, T. A., Tsukagoshi, H., Busch, W., Lahner, B., Salt, D. E., & Benfey, P. N. (2010). The bHLH Transcription Factor POPEYE Regulates Response to Iron Deficiency in Arabidopsis Roots. The Plant Cell, 22(7), 2219–2236. 10.1105/tpc.110.074096

Mai, H.-J. (2025). PlugNSeq: An Easy, Rapid, and Streamlined mRNA-Seq Data Analysis Pipeline Empowering Insightful Exploration with Well-Annotated Organisms, Requiring Minimal Bioinformatic Expertise V.2 https://www.protocols.io/view/plugnseq-an-easy-rapid-and-streamlined-mrna-seq-da-4r3l2qjo3l1y/v1

Mai, H.-J., Baby, D., & Bauer, P. (2023). Black sheep, dark horses, and colorful dogs: A review on the current state of the Gene Ontology with respect to iron homeostasis in Arabidopsis thaliana. Frontiers in Plant Science. 10.3389/fpls.2023.1204723

Marchler-Bauer, A., Derbyshire, M. K., Gonzales, N. R., Lu, S., Chitsaz, F., Geer, L. Y., Geer, R. C., He, J., Gwadz, M., Hurwitz, D. I., Lanczycki, C. J., Lu, F., Marchler, G. H., Song, J. S., Thanki, N., Wang, Z., Yamashita, R. A., Zhang, D., Zheng, C., & Bryant, S. H. (2015). CDD: NCBI’s conserved domain database. Nucleic Acids Research, 43(D1), D222–D226. 10.1093/nar/gku1221

Marshall, R. S., & Vierstra, R. D. (2018). Autophagy: The Master of Bulk and Selective Recycling. Annual Review of Plant Biology, 69(1), 173–208. 10.1146/annurev-arplant-042817-040606

Matallana-Ramirez, L. P., Rauf, M., Farage-Barhom, S., Dortay, H., Xue, G.-P., Dröge-Laser, W., Lers, A., Balazadeh, S., & Mueller-Roeber, B. (2013). NAC Transcription Factor ORE1 and Senescence-Induced *BIFUNCTIONAL NUCLEASE1* (*BFN1*) Constitute a Regulatory Cascade in *Arabidopsis*. Molecular Plant, 6(5), 1438–1452. 10.1093/mp/sst012

Maurer, F., Arcos, M. A. N., & Bauer, P. (2014). Responses of a Triple Mutant Defective in Three Iron Deficiency-Induced BASIC HELIX-LOOP-HELIX Genes of the Subgroup Ib(2) to Iron Deficiency and Salicylic Acid. PLOS ONE. 10.1371/journal.pone.0099234

McInturf, S. A., Khan, M. A., Gokul, A., Castro-Guerrero, N. A., Höhner, R., Li, J., Marjault, H.-B., Fichman, Y., Kunz, H.-H., Goggin, F. L., Keyster, M., Nechushtai, R., Mittler, R., & Mendoza-Cózatl, D. G. (2022). Cadmium interference with iron sensing reveals transcriptional programs sensitive and insensitive to reactive oxygen species. Journal of Experimental Botany, 73(1), 324–338. 10.1093/jxb/erab393

Mendoza-Cózatl, D. G., Xie, Q., Akmakjian, G. Z., Jobe, T. O., Patel, A., Stacey, M. G., Song, L., Demoin, D. W., Jurisson, S. S., Stacey, G., & Schroeder, J. I. (2014). OPT3 Is a Component of the Iron-Signaling Network between Leaves and Roots and Misregulation of OPT3 Leads to an Over-Accumulation of Cadmium in Seeds. Molecular Plant, 7(9), 1455. 10.1093/MP/SSU067

Morales, A., & Kaiser, E. (2020). Frontiers | Photosynthetic Acclimation to Fluctuating Irradiance in Plants. Frontiers in Plant Science, 11(268). 10.3389/fpls.2020.00268

Nam, H.-I., Shahzad, Z., Dorone, Y., Clowez, S., Zhao, K., Bouain, N., Lay-Pruitt, K. S., Cho, H., Rhee, S. Y., & Rouached, H. (2021). Interdependent iron and phosphorus availability controls photosynthesis through retrograde signaling. Nature Communications, 12(1), Article 1. 10.1038/s41467-021-27548-2

Ngigi, M., Khan, M., Remus, R., Gupta, S. K., & Bauer, P. (2025). Age-dependent differential iron deficiency responses of rosette leaves during reproductive stages in Arabidopsis thaliana. Journal of Experimental Botany, 76(16), 4598–4614. 10.1093/jxb/eraf207

Ngigi, M. N., & Bauer, P. (2023). High-Throughput Plant Gene Expression Analysis by 384-Format Reverse Transcription-Quantitative PCR for Investigating Plant Iron Homeostasis. 10.1007/978-1-0716-3183-6_1

Oliveros, J. C., Franch, M., Tabas-Madrid, D., San-León, D., Montoliu, L., Cubas, P., & Pazos, F. (2016). Breaking-Cas-Interactive design of guide RNAs for CRISPR-Cas experiments for ENSEMBL genomes. Nucleic Acids Research, 44(W1), W267–W271. 10.1093/nar/gkw407

Park, B. S., Yao, T., Seo, J. S., Wong, E. C. C., Mitsuda, N., Huang, C.-H., & Chua, N.-H. (2018). Arabidopsis NITROGEN LIMITATION ADAPTATION regulates ORE1 homeostasis during senescence induced by nitrogen deficiency. Nature Plants, 4(11), 898–903. 10.1038/s41477-018-0269-8

Park, H., Yoon, Y. S., Park, S., Jeong, U., Choi, H., Oh, H., Shamamedov, D., Li, Z., & Woo, H. R. (2026). The SVP-FRO6 Module Integrates the Control of Leaf Senescence and Flowering in Arabidopsis. Plant, Cell & Environment, n/a(n/a). 10.1111/pce.70677

Peiter, E., Montanini, B., Gobert, A., Pedas, P., Husted, S., Maathuis, F. J. M., Blaudez, D., Chalot, M., & Sanders, D. (2007). A secretory pathway-localized cation diffusion facilitator confers plant manganese tolerance. Proceedings of the National Academy of Sciences, 104(20), 8532–8537. 10.1073/pnas.0609507104

Pottier, M., Dumont, J., Masclaux-Daubresse, C., & Thomine, S. (2019). Autophagy is essential for optimal translocation of iron to seeds in Arabidopsis. Journal of Experimental Botany, 70(3), 859–869. 10.1093/jxb/ery388

Prinzenberg, A. E., Campos-Dominguez, L., Kruijer, W., Harbinson, J., & Aarts, M. G. M. (2020). Natural variation of photosynthetic efficiency in Arabidopsis thaliana accessions under low temperature conditions. Plant, Cell & Environment, 43(8), 2000–2013. 10.1111/pce.13811

Pu, M. N., & Liang, G. (2023). The transcription factor POPEYE negatively regulates the expression of bHLH Ib genes to maintain iron homeostasis. Journal of Experimental Botany, 74(8), 2754–2767. 10.1093/jxb/erad057

Qiu, K., Li, Z., Yang, Z., Chen, J., Wu, S., Zhu, X., Gao, S., Gao, J., Ren, G., Kuai, B., & Zhou, X. (2015). EIN3 and ORE1 Accelerate Degreening during Ethylene-Mediated Leaf Senescence by Directly Activating Chlorophyll Catabolic Genes in Arabidopsis. 10.1371/journal.pgen.1005399

Rankenberg, T., Geldhof, B., Veen, H. van, Holsteens, K., Poel, B. V. de, & Sasidharan, R. (2021). Age-Dependent Abiotic Stress Resilience in Plants. TRENDS in Plant Science. https://www.cell.com/trends/plant-science/abstract/S1360-1385(20)30393-9

Rankenberg, T., van Veen, H., Sedaghatmehr, M., Liao, C.-Y., Devaiah, M. B., Stouten, E. A., Balazadeh, S., & Sasidharan, R. (2024). Differential leaf flooding resilience in Arabidopsis thaliana is controlled by ethylene signaling-activated and age-dependent phosphorylation of ORESARA1. Plant Communications, 5(6), 100848. 10.1016/j.xplc.2024.100848

Rodríguez-Celma, J., Chun Pan, I., Li, W., Lan, P., Buckhout, T. J., & Schmidt, W. (2013). The transcriptional response of Arabidopsis leaves to Fe deficiency. Frontiers in Plant Science, 4(JUL), 276. 10.3389/FPLS.2013.00276/ABSTRACT

Sakuraba, Y. (2022). Molecular basis of nitrogen starvation-induced leaf senescence. Frontiers in Plant Science. 10.3389/fpls.2022.1013304

Schmidt, S. B., Eisenhut, M., & Schneider, A. (2020). Chloroplast Transition Metal Regulation for Efficient Photosynthesis. *Cell Press*, 25(8). https://www.cell.com/trends/plant-science/abstract/S1360-1385(20)30084-4

Schuler, M., Rellán-Álvarez, R., Fink-Straube, C., Abadía, J., & Bauer, P. (2012). Nicotianamine Functions in the Phloem-Based Transport of Iron to Sink Organs, in Pollen Development and Pollen Tube Growth in Arabidopsis. The Plant Cell, 24(6), 2380–2400. 10.1105/tpc.112.099077

Schwarz, B., & Bauer, P. (2020). FIT, a regulatory hub for iron deficiency and stress signaling in roots, and FIT-dependent and -independent gene signatures. Journal of Experimental Botany, 71(5), 1694–1705. 10.1093/jxb/eraa012

Sharma, N., Thakur, K., Zinta, R., Mangal, V., Dalamu, Tiwari, J. K., Sood, S., Dutt, S., Kumar, V., Singh B., & Thakur, A. K. (2025). Genome editing research initiatives and regulatory landscape of genome edited crops in India. Transgenic Research, 34(1), 13. 10.1007/s11248-025-00432-1

Shi, R., Weber, G., Köster, J., Reza-Hajirezaei, M., Zou, C., Zhang, F., & von Wirén, N. (2012). Senescence-induced iron mobilization in source leaves of barley (Hordeum vulgare) plants. New Phytologist, 195(2), 372–383. 10.1111/j.1469-8137.2012.04165.x

Singh, S., Chaudhary, R., & Tiwari, S. (2025). CRISPR/Cas9-mediated gene targeting at BBM2 locus demonstrates HDR-assisted precise knock-in in banana cv. Grand Naine. Plant Cell Reports, 44(12), 265. 10.1007/s00299-025-03654-z

Stanton, C., Rodríguez-Celma, J., Krämer, U., Sanders, D., & Balk, J. (2023). BRUTUS-LIKE (BTSL) E3 ligase-mediated fine-tuning of Fe regulation negatively affects Zn tolerance of Arabidopsis. Journal of Experimental Botany, 74(18), 5767–5782. 10.1093/jxb/erad243

Su, J., Jiao, Q., Jia, T., & Hu, X. (2023). The photosystem-II repair cycle: Updates and open questions. Planta, 259(1), 20. 10.1007/s00425-023-04295-w

Swartz, L. G., Liu, S., Dahlquist, D., Kramer, S. T., Walter, E. S., McInturf, S. A., Bucksch, A., & Mendoza-Cózatl, D. G. (2023). OPEN leaf: An open-source cloud-based phenotyping system for tracking dynamic changes at leaf-specific resolution in Arabidopsis. The Plant Journal, 116(6), 1600–1616. 10.1111/tpj.16449

Swift, J., Wu, X., Xu, J., Procko, C., Jain, T., Illouz-Eliaz, N., Nery, J. R., Chory, J., & Ecker, J. R. (2026). Stress drives plasticity in leaf ageing transcriptional dynamics in Arabidopsis thaliana. Nature Plants, 12(4), 780–790. 10.1038/s41477-026-02254-3

Sykorova, B., Kuresova, G., Daskalova, S., Trckova, M., zoyerova, K., Raimanova, I., Motyka, V., Travnfckova, A., Elliott, M.C., & Kaminek, M. (2008). Senescence-induced ectopic expression of the A. tumefaciens ipt gene in wheat delays leaf senescence, increases cytokinin content, nitrate influx, and nitrate reductase activity, but does not affect grain yield. Journal of Experimental Botany, 59(2), 377–387. 10.1093/jxb/erm319

Thomas, H. (2013). Senescence, ageing and death of the whole plant. New Phytologist, 197(3), 696–711. 10.1111/nph.12047

Tissot, N., Robe, K., Gao, F., Grant-Grant, S., Boucherez, J., Bellegarde, F., Maghiaoui, A., Marcelin, R., Izquierdo, E., Benhamed, M., Martin, A., Vignols, F., Roschzttardtz, H., Gaymard, F., Briat, J.-F., & Dubos, C. (2019). Transcriptional integration of the responses to iron availability in Arabidopsis by the bHLH factor ILR3. New Phytologist, 223(3), 1433–1446. 10.1111/nph.15753

von der Mark, C., Ivanov, R., Eutebach, M., Maurino, V. G., Bauer, P., & Brumbarova, T. (2021). Reactive oxygen species coordinate the transcriptional responses to iron availability in Arabidopsis. Journal of Experimental Botany, 72(6), 2181–2195. 10.1093/jxb/eraa522

Wairich, A., Lima-Melo, Y., Menguer, P. K., Ortolan, F., & Ricachenevsky, F. K. (2025). Iron, cold iron, is master of them all: Iron crosstalk with zinc, copper, phosphorus, and nitrogen homeostasis. Journal of Experimental Botany, 76(17), 4787–4803. 10.1093/jxb/eraf106

Wang, F., Itai, R. N., Nozoye, T., Kobayashi, T., Nishizawa, N. K., & Nakanishi, H. (2020). The bHLH protein OsIRO3 is critical for plant survival and iron (Fe) homeostasis in rice (Oryza sativa L.) under Fe-deficient conditions. Soil Science and Plant Nutrition, 66(4), 579–592. 10.1080/00380768.2020.1783966

Wang, W., Ye, J., Ma, Y., Wang, T., Shou, H., & Zheng, L. (2020). OsIRO3 Plays an Essential Role in Iron Deficiency Responses and Regulates Iron Homeostasis in Rice. Plants, 9(9), 1095. 10.3390/plants9091095

Waters, B. M., Chu, H.-H., DiDonato, R. J., Roberts, L. A., Eisley, R. B., Lahner, B., Salt, D. E., & Walker, E. L. (2006). Mutations in Arabidopsis Yellow Stripe-Like1 and Yellow Stripe-Like3 Reveal Their Roles in Metal Ion Homeostasis and Loading of Metal Ions in Seeds. Plant Physiology, 141(4), 1446–1458. 10.1104/pp.106.082586

Waters, B. M., & Grusak, M. A. (2008). Whole-plant mineral partitioning throughout the life cycle in Arabidopsis thaliana ecotypes Columbia, Landsberg erecta, Cape Verde Islands, and the mutant line ysl1ysl3. New Phytologist, 177(2), 389–405. 10.1111/j.1469-8137.2007.02288.x

WHO. (2025). Anaemia in women and children; Global Anaemia estimates. https://www.who.int/data/gho/data/themes/topics/anaemia_in_women_and_children

Winterbourn, C. C. (1995). Toxicity of iron and hydrogen peroxide: The Fenton reaction. Toxicology Letters, Proceedings of the International Congress of Toxicology - VII, 82-83, 969–974. 10.1016/0378-4274(95)03532-X

Woo, H. R., Kim, H. J., Lim, P. O., & Nam, H. G. (2019). Leaf Senescence: Systems and Dynamics Aspects. Annual Review of Plant Biology, 70, 347–376. 10.1146/annurev-arplant-050718-095859

Xie, K., & Yang, Y. (2013). RNA-Guided Genome Editing in Plants Using a CRISPR-Cas System. Molecular Plant, 6(6), 1975–1983. 10.1093/mp/sst119

Yadav, K., Patel, P., Srivastava, A. K., & Ganapathi, T. R. (2017). Overexpression of native ferritin gene MusaFer1 enhances iron content and oxidative stress tolerance in transgenic banana plants. 10.1371/journal.pone.0188933

Yang, Q., Wang, T., Cao, J., Wang, H.-L., Tan, S., Zhang, Y., Park, S., Park, H., Woo, H. R., Li, X., Xia, X., Guo, H., & Li, Z. (2023). Histone variant HTB4 delays leaf senescence by epigenetic control of Ib bHLH transcription factor-mediated iron homeostasis. New Phytologist, 240(2), 694–709. 10.1111/nph.19008

Zahra, F., Khalid, S., Aslam, M., & Sharmeen, Z. (2021). Health benefits of banana (Musa)- A review study. https://innspub.net/health-benefits-of-banana-musa-a-review-study/

Zang, Y., Yao, Y., Xu, Z., Wang, B., Mao, Y., Wang, W., Zhang, W., Zhang, H., Liu, L., Wang, Z., Liang, G., Yang, J., Zhou, Y., & Gu, J. (2022). The Relationships among “STAY-GREEN” Trait, Post-Anthesis Assimilate Remobilization, and Grain Yield in Rice (Oryza sativa L.). International Journal of Molecular Sciences, 23(22), 13668. 10.3390/ijms232213668

Zentgraf, U., Andrade-Galan, A. G., & Bieker, S. (2022). Specificity of H2O2 signaling in leaf senescence: Is the ratio of H2O2 contents in different cellular compartments sensed in Arabidopsis plants? Cellular & Molecular Biology Letters, 27(1), 4. 10.1186/s11658-021-00300-w

Zhai, Z., Gayomba, S. R., Jung, H., Vimalakumari, N. K., Piñeros, M., Craft, E., Rutzke, M. A., Danku, J., Lahner, B., Punshon, T., Guerinot, M. L., Salt, D. E., Kochian, L. V., & Vatamaniuk, O. K. (2014). OPT3 Is a Phloem-Specific Iron Transporter That Is Essential for Systemic Iron Signaling and Redistribution of Iron and Cadmium in Arabidopsis. The Plant Cell, 26(5), 2249–2264. 10.1105/tpc.114.123737

Zheng, R., Zhou, Y., Lv, D., Tong, B., & Luo, H. (2024). Genetic analysis of stay green related traits in maize with major gene plus polygenes mixed model. PLOS ONE. 10.1371/journal.pone.0303602

Zheng, Ying, Y., Wang, L., Wang, F., Whelan, J., & Shou, H. (2010). Identification of a novel iron regulated basic helix-loop-helix protein involved in Fe homeostasis in Oryza sativa. BMC Plant Biology, 10(1), 166. 10.1186/1471-2229-10-166

